# Efficient adjoint contraction of higher-order sensitivities for the Laplacian population likelihood family

**DOI:** 10.64898/2026.12.17.774778

**Authors:** H. van de Beek, M. Beldjenna, J. Almquist, M. Fidler, J.G.C. van Hasselt, P.A.J. Välitalo, L.B. Zwep

## Abstract

Nonlinear mixed-effects models are commonly fitted by the full Laplacian method, first-order conditional estimation (FOCE), or FOCE with interaction (FOCEI). Estimation requires the gradient of the objective function, and asymptotic standard errors its observed information. Sensitivity equations give both exactly, but forward sensitivities include mixed higher-order sensitivities, whose number grows rapidly with model size. We aim to (1) derive an adjoint construction that reduces the higher-order sensitivities of the exact gradient and observed information of the Laplacian population likelihood family and (2) compare the number of sensitivity equations the adjoint construction requires with the number needed for forward sensitivities. Existing methods remove the derivatives of the empirical Bayes estimates (modes) from the gradient with one adjoint linear system per subject. We show that adjoint states, with one contracted second-order state under the full Laplacian method, can replace the remaining higher-order sensitivities, because these enter only through sums over the observations with fixed weights. The equation count of the gradient grows linearly with the number of random effects, instead of quadratically or cubically, but, beyond one backward system, not with the number of parameters without a random effect. The observed information requires no second mode derivative, and its equation count grows linearly, not quadratically, with the number of these parameters. The construction, implemented in nlmixr2, gives exact gradients and standard errors with forward sensitivities of at most second order, against up to fourth order without adjoint states. With fewer equations to solve, large and complex models can be estimated more efficiently.

## Introduction

Nonlinear mixed-effects (NLME) models are the standard framework for population pharmacokinetic and pharmacodynamic analysis, in which observations are pooled across individuals through a population distribution of random effects. The likelihood of such a model integrates over these random effects, and this integral generally has no closed form. Estimation by the full Laplacian method, first-order conditional estimation (FOCE), and FOCE with interaction (FOCEI) therefore maximizes an approximation to the population likelihood [1, 2]. The optimizer requires the gradient of this approximation with respect to the parameters. For inference, confidence intervals and identifiability diagnostics rest on asymptotic standard errors. These standard errors are obtained from the observed (Fisher) information, the negative second derivative of the objective function with respect to the parameters at the optimum [3].

Sensitivity equations compute the gradient and the observed information exactly [4, 5]. With forward sensitivity equations, the empirical Bayes estimate of each individual (the mode) and the Hessian of the individual joint log-likelihood at that mode (the inner Hessian) are differentiated in every parameter direction. The order of these sensitivities is governed by the inner Hessian in the log-determinant term of the approximation. Under FOCE/FOCEI the inner Hessian is the first-order approximation built from first-order sensitivities, so the gradient requires second-order and the observed information third-order sensitivities. The full Laplacian method uses the exact inner Hessian, built from first- and second-order sensitivities, and therefore requires third-order sensitivities for the gradient and fourth-order sensitivities for the observed information [5]. Among these higher-order sensitivities are mixed sensitivities in the random effects and in the structural parameters, whose number grows rapidly with the size of the model.

Part of these sensitivity equations can be avoided with adjoint methods. One adjoint linear system per subject removes the mode derivatives from the gradient. The implicit function theorem gives the mode derivative of Laplace-approximated likelihoods [6–8], and automatic-differentiation software uses this adjoint system instead, with reverse differentiation across the parameters [9, 10]. In pharmacometrics, the full Laplacian gradient has been evaluated with this adjoint and forward-mode differentiation of the remaining partial derivatives, and reverse-mode evaluation has been proposed for larger models [11]. For FOCEI, an approximate gradient has been evaluated with a Gauss–Newton approximation to the mode derivative and without the second-order cross-derivatives of the log-determinant term [12]. In the approach of [4], the exact FOCEI gradient, with the exact mode derivative, requires the second-order forward sensitivities in the random effects and the mixed sensitivities in every structural parameter direction. For differential-equation likelihoods without random effects, the adjoint-state method gives the gradient from one adjoint solution and the Hessian from one forward sensitivity solution per parameter [13]. The adjoint-state method has also been proposed for the individual problems of mixed-effects estimation [14]. For the Laplacian family, however, the adjoint linear system removes only the mode derivatives. With forward sensitivities, the remaining partial derivatives still require the higher-order sensitivities in the random effects and the mixed prediction sensitivities in the structural parameter directions. Yet the sensitivities themselves enter the gradient only through sums over the observations with fixed weights, and adjoint states can supply those sums.

In this study we aim to (1) derive an adjoint construction that reduces the higher-order sensitivities of the exact gradient and observed information of the Laplacian population likelihood family and (2) compare the number of sensitivity equations the adjoint construction requires with the number needed for forward sensitivities.

## Theory

### Model and objective

Let subjects *i* (*i* = 1, …, *N*) be described by a structural model

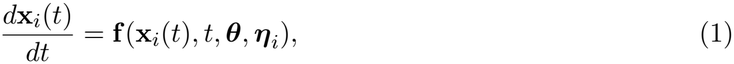

with initial state

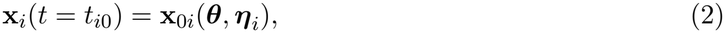

where **x**_*i*_ is the vector of state variables for the i-th individual, ***θ*** is a vector encompassing fixed effect parameters, residual-error parameters and covariances of random effect parameters (with covariance matrix **Ω**), and ***η***_*i*_ ~ *N* (0, **Ω**) is the vector of random effects for the i-th individual. For *j* (*j* = 1, …, *n*_*i*_), **y**_*ij*_ describes the j-th observation for the i-th individual and follows the observation model

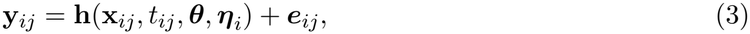

where ***e***_*ij*_ ~ *N* (0, **R**_*ij*_(**x**_*ij*_, *t*_*ij*_, ***θ, η***_*i*_)) is residual unexplained variability, and **h**(**x**_*ij*_, *t*_*ij*_, ***θ, η***_*i*_) = *E*(**y**_*ij*_|***η***_*i*_) = **ŷ**_*ij*_ is the individual prediction.

Given experimental observations **d**_*ij*_ (realization from **y**_*ij*_) and ***ϵ***_*ij*_ = **d**_*ij*_ *−* **ŷ**_*ij*_ the associated residuals, the population likelihood can be expressed as

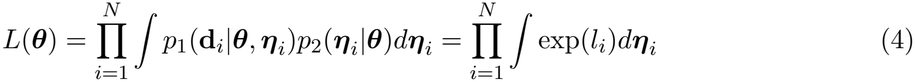

where *l*_*i*_ is the individual joint log-likelihood of the data encompassing both the data term and the random effect term

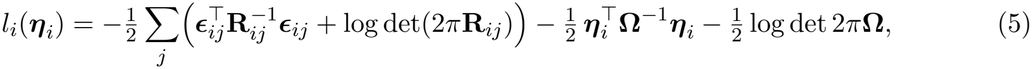

The population likelihood (Eq. 4) does not in general have an exact closed form solution, but it can be approached by approximating *l*_*i*_ with a second order Taylor expansion with respect to ***η***_*i*_ around the empirical Bayes estimate 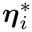 that maximizes 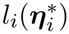. This is the Laplacian approximation.

With 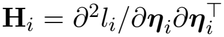 the exact inner Hessian, the objective function is the Laplacian approximation

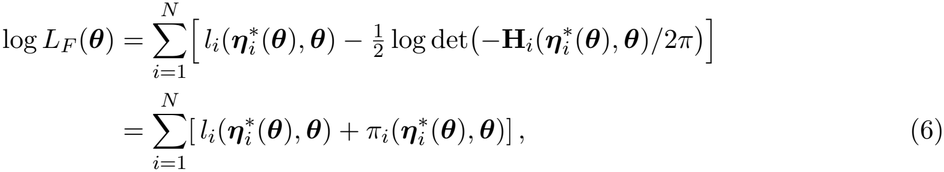

with for each subject the data term 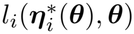 and the penalty 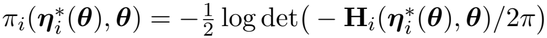. Asymptotic standard errors follow from the observed information *−d*^2^ log *L*_*F*_ */d****θ*** *d****θ***^*⊺*^ at the optimum, with 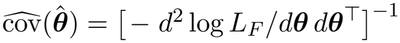 (optionally the sandwich form with the cross-product matrix).

Throughout we assume that **f**, **x**_0*i*_, **h, R**_*ij*_ and **Ω**, as well as the jump maps and times of doses and other events, are four times continuously differentiable in (**x**_*i*_, ***θ, η***_*i*_). Around an event whose time depends on the parameters, **f** is also four times continuously differentiable in time. We further assume that **R**_*ij*_ ≻0 and **Ω** ≻0, and that for each ***θ*** the inner problem has a unique strict local maximizer 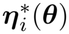at which the exact inner Hessian **H**_*i*_ is nonsingular on a neighbourhood.

The implicit function theorem then makes 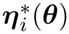a *C*^2^ map, and the smoothness of the forward sensitivity solutions allows us to interchange element-wise partial derivatives in the ***θ***-derivations below.

The gradient of this Laplacian objective is

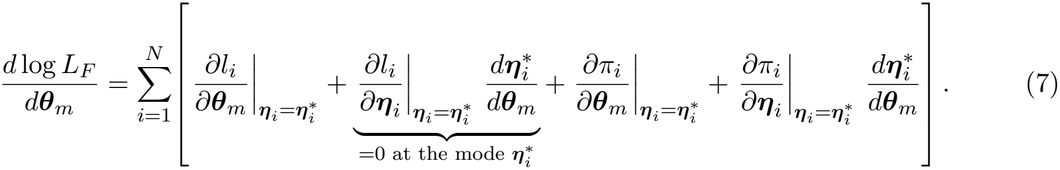

Differentiating the optimality condition 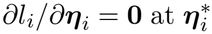with respect to ***θ*** gives the mode derivative,

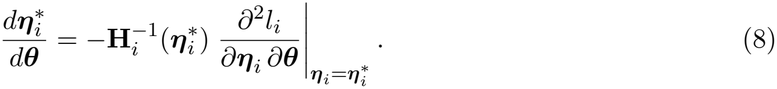

FOCE and FOCEI are based on this Laplacian approximation, where the inner Hessian in the penalty is further simplified by approximating various terms by their expected values over the data, conditional on ***η***_*i*_ [2, 7],

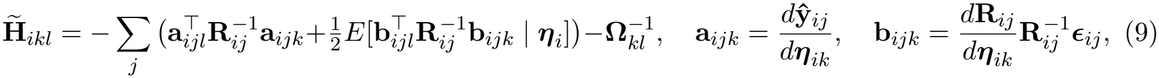

where the interaction term in ***b***_*ijk*_ is dropped under FOCE with a residual covariance independent of 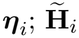 is negative definite.^1^

For FOCE/FOCEI, 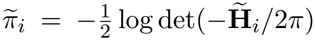replaces *π*_*i*_ in Eqs. (6), (7) and everything that follows.

In Eq. (7), ***η***_*i*_ is fixed in the ***θ***_*m*_ partials and ***θ*** in the ***η***_*i*_ partials. Formed forward [4, 5], the last two terms require the mixed and higher-order sensitivities counted below.

### Adjoint of the mode

The mode derivative enters Eq. (7) only through its product with the row vector *∂π*_*i*_*/∂****η***_*i*_. Since Eq. (8) gives it as 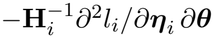 and **H**_*i*_ is symmetric, the product is 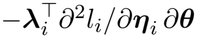with the adjoint vector (the mode adjoint)

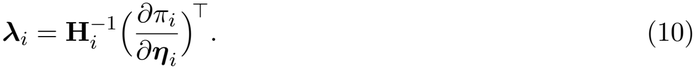

Under FOCE/FOCEI, the exact inner Hessian is retained in the adjoint vector, as in the mode derivative (Eq. 8), whereas *π*_*i*_ and its derivatives are replaced with their FOCE/FOCEI counterpart using 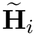. With the Lagrangian of the mode condition, called the augmented subject contribution in [11],

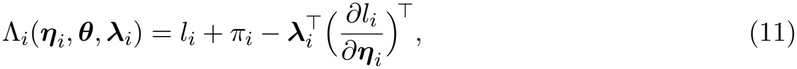

the partial derivative of Λ_*i*_ at fixed ***η***_*i*_ and adjoint vector, evaluated at the mode, gives the gradient [9–11],

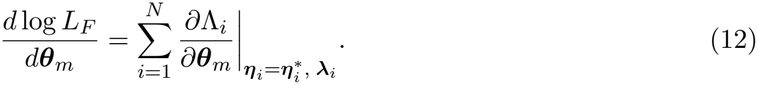

Solving one linear system with **H**_*i*_ per subject covers the whole gradient, instead of one per parameter, and no mode derivative is formed (Fig. 1). This is the adjoint method for implicitly defined quantities, here the mode defined by the inner optimality condition [15, Sect. 15.1]. At a mode computed to finite tolerance, the same formula holds with ***λ***_*i*_ including the data-term gradient, up to a first-order error in the penalty term (Appendix 2).

**Fig. 1.**
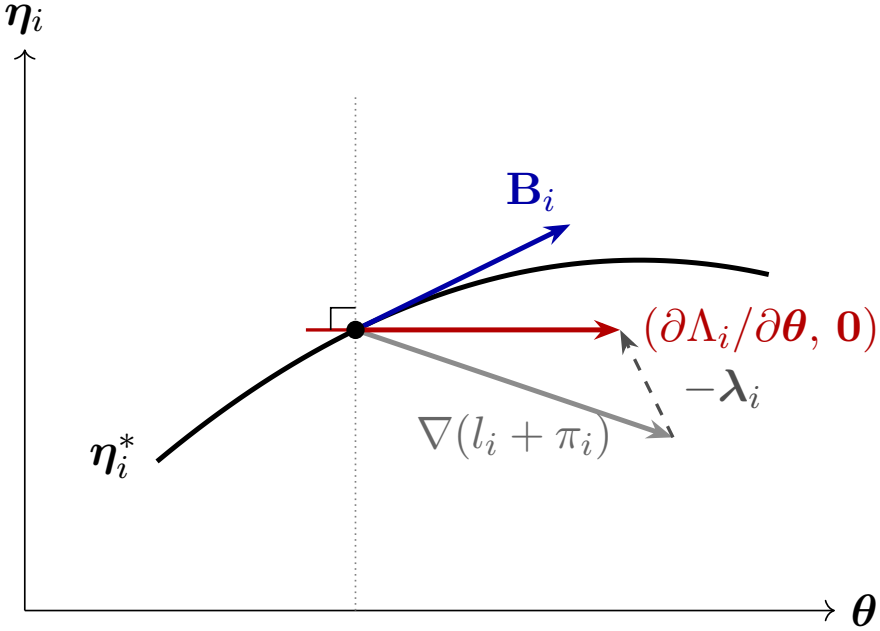
The mode 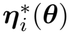 as a curve in the plane of ***θ*** and ***η***_*i*_, defined by *∂l*_*i*_*/∂****η***_*i*_ = **0**. At the mode, the dashed arrow subtracts from the gradient of *l*_*i*_ + *π*_*i*_ the vector ***λ***_*i*_ (Eq. 10) times the gradient of *∂l*_*i*_*/∂****η***_*i*_, which is normal to the curve. The result is the gradient of Λ_*i*_, with no ***η***_*i*_ component. Along the tangent **B**_*i*_ of the curve (Eq. 22) only *∂*Λ_*i*_*/∂****θ*** therefore remains, and the first mode derivative drops out of the gradient (Eq. 12). Drawn for scalar ***θ*** and ***η***_*i*_. The right angle marks that the gradient of Λ_*i*_ is orthogonal to the ***η***_*i*_ direction (dotted).

### Structural parameter directions

The gradient requires *∂*Λ_*i*_*/∂****θ***_*m*_ at the mode (Eq. 12). We take the residual covariance to depend on the state variables and the random effects only through the prediction, **R**_*ij*_(**ŷ**_*ij*_, ***θ***), as for additive, proportional and combined residual models. At fixed ***η***_*i*_ and ***λ***_*i*_, evaluated at 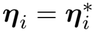, Λ_*i*_ depends on the structural parameters only through the prediction and its random-effect sensitivities,

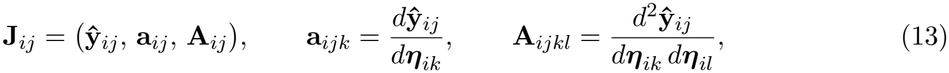

up to order *r* = 2, and explicitly through **R**_*ij*_ and **Ω**; under FOCE/FOCEI only (**ŷ**_*ij*_, **a**_*ij*_) enter, and *r* = 1. A derivative *d* of a state variable or prediction is taken through the solution of Eqs. (1)–(2), with ***η***_*i*_ held fixed in a ***θ***-derivative and ***θ*** in an ***η***_*i*_-derivative, whereas 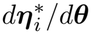 follows the mode. Writing Λ_*i*_ as a function of **J**_*i*_ = (**J**_*ij*_)_*j*_ gives

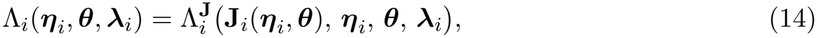

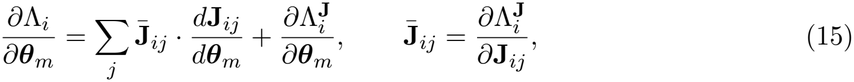

with 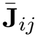 the fixed weights of the observations, called seeds in reverse-mode differentiation, and where the dot denotes the sum of element-wise products over the components of **J**_*ij*_, any further index being kept. The seeds are given in Appendix 3 for a scalar observation. Here, 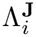 is taken such that every parameter enters the predictions only through **J**_*ij*_. The last term then collects only the explicit dependence through **R**_*ij*_ and **Ω**, and requires no sensitivity equations.

For the differential equation (Eqs. 1–2) with *n*_*x*_ state variables and *q* random effects, the order-*r* system **z**_*i*_, with *d***z**_*i*_*/dt* = **F**(**z**_*i*_, *t*, ***θ, η***_*i*_), gives **J**_*ij*_: for 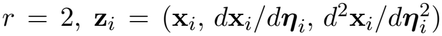. We write 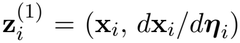 for the first-order system, so 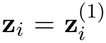 under FOCE/FOCEI. A closed-form solution obtains these sensitivities by the chain rule through its explicit expressions [5]. With forward propagation, Eq. (15) would require the random-effect sensitivities up to order *r* in every structural direction, one set per parameter. The backward sweep described below avoids these sensitivities, and we show in the next section that only 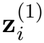, with one contracted state under the full Laplacian method, must be integrated forward.

The adjoint vector ***λ***_*i*_ (Eq. 10) combines the exact inner Hessian, which requires the random-effect sensitivities of order two, with *∂π*_*i*_*/∂****η***_*i*_. Since the prior contributes the constant *−***Ω**^*−*1^ to the inner Hessian and **R**_*ij*_ depends on ***η***_*i*_ only through the prediction, *π*_*i*_ depends on ***η***_*i*_ only through **J**_*ij*_,

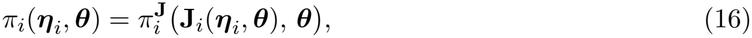

and its random-effect derivative is

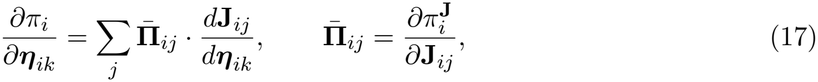

which requires the random-effect sensitivities of order *r* + 1.

#### Mu-referenced parameters

Under mu-referencing, a structural parameter ***θ***_*k*_ and its random effect ***η***_*ik*_ enter the prediction only through the sum ***θ***_*k*_ +***η***_*ik*_, so each ***θ***_*k*_-derivative of the prediction equals its ***η***_*ik*_-counterpart [5]. Stationarity of Λ_*i*_ in ***η***_*i*_ at the mode, ensured by the choice of adjoint vector ***λ***_*i*_ in Eq. (10), then gives (derivation in Appendix 4)

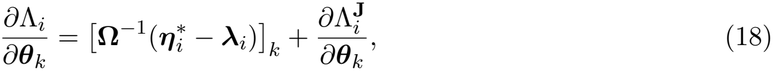

where the last term vanishes unless ***θ***_*k*_ also enters the residual model or **Ω**. The mu-referenced components require no sensitivity work beyond the adjoint vector, and a time-constant covariate coefficient follows from the same identity, with the covariate value as a factor. Only the remaining *p* structural parameters, typically those without a random effect (referred to below as the parameters without a random effect), require their own sensitivity direction.

#### Backward sweep

For the remaining *p* parameters, forward sensitivities would require one system of mixed sensitivities per parameter. A backward sweep avoids these systems. It evaluates a weighted sum of derivatives by propagating the weights from the outputs back to the inputs, as in reverse-mode differentiation [15, Ch. 3, 16], and all backward systems below follow from one general principle (Appendix 1, Eqs. A1 and A2). One backward sweep then gives the first term of Eq. (15) in all *p* directions at once: the ***θ***_*m*_-derivative of 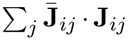 at fixed seeds, without forming the mixed sensitivities *d***a**_*ij*_*/d****θ***_*m*_ and *d***A**_*ij*_*/d****θ***_*m*_ [15, Sects. 3.2 and 5.3]. The *p* forward sensitivity systems are linear with the same state Jacobian and are needed only through this one seeded sum, so a single transposed system, seeded at the observations, replaces them. Each parameter then requires only a quadrature. Write **J**_*ij*_ = **G** (**z**_*i*_(*t*_*ij*_), *t*_*ij*_, ***θ, η***_*i*_). The adjoint state ***ν***_*i*_(*t*) of the seeded sum solves, backward in time from ***ν***_*i*_ = 0 after the last observation,

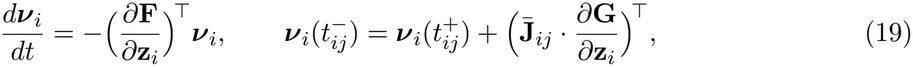

where 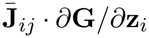 denotes the row vector of the dot products of 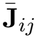 with the columns of *∂***G***/∂***z**_*i*_. For any parameter direction *a* (adapted from [16]),

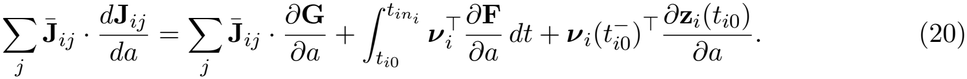

Each parameter adds one quadrature to the sweep. A dose adds to the sweep the transpose of the jump of the forward sensitivities [17] and a term to Eq. (20) (Appendix 7).

### Random-effect sensitivities beyond the first order

So far, Eqs. (18) and (20) both rest on the adjoint vector ***λ***_*i*_, whose exact inner Hessian and right-hand side (Eq. 17) require random-effect sensitivities of order two and *r* + 1, and the sweep (Eq. 19) runs over the order-*r* system **z**_*i*_. We now show that those higher-order sensitivities need not be integrated. All random-effect sensitivities beyond the first order, namely **A**_*ij*_ in the exact inner Hessian and in **J**_*ij*_, and those of order *r* + 1 in Eq. (17), enter only contracted, with observation-level seeds or, for *κ*_*ij*_ below, with one weight matrix common to all observations. The contracted sensitivities can therefore be obtained without integrating the associated higher-order systems, from adjoint states and, under the full Laplacian method, one contracted state.

For seeds *s*_*ij*_ on a scalar observation, let ***µ***_*i*_[*s*] be the adjoint state of **x**_*i*_, solved backward in time from zero after the last observation with the jump *s*_*ij*_ (*∂***h***/∂***x**_*ij*_)^*⊺*^ at each observation [13, 18] (Appendix 5). The second-order sensitivity *d*^2^**x**_*i*_*/da db* solves a linear equation with the same state Jacobian for every pair (*a, b*), and its forcing requires only the first-order sensitivities *d***x**_*i*_*/da* and *d***x**_*i*_*/db*. A weighted sum of the second-order sensitivities of the predictions, with the seeds as weights, therefore follows from the adjoint-weighted integral of this forcing, with an output term and an initial term. Given two directions *a* and *b* among the random effects and the structural parameters, with first-order sensitivities *d***x**_*i*_*/da* and *d***x**_*i*_*/db* available,

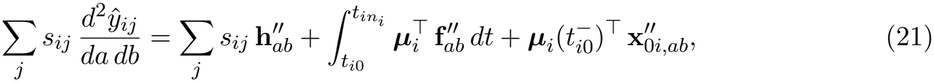

where 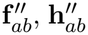 and 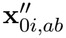 are the second derivatives of **f**, **h** and **x**_0*i*_ along (*d***x**_*i*_*/da, a*) and (*d***x**_*i*_*/db, b*). Equation (21) is the sensitivity-adjoint Hessian of differential-equation likelihoods [13, Lemma 2, Eq. 20], extended to a nonlinear observation function, in random-effect and structural directions. Each set of seeds costs one adjoint of **x**_*i*_ plus one quadrature per pair of directions.

#### Exact inner Hessian

For a scalar observation, let *l*_*ij*_ be the contribution of observation *j* to Eq. (5) and *c*_*ij*_ = *∂l*_*ij*_*/∂*ŷ_*ij*_. The part **C**_*ikl*_ = ∑_*j*_ *c*_*ij*_ **A**_*ijkl*_ of **H**_*i*_ that contains second-order sensitivities (Appendix 3) follows from Eq. (21) with *s* = *c*, using 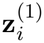, the adjoint ***µ***_*i*_ [*c*] and *q*(*q* + 1)*/*2 quadratures, without second-order sensitivity equations. Fig. 2 illustrates the adjoint construction.

**Fig. 2.**
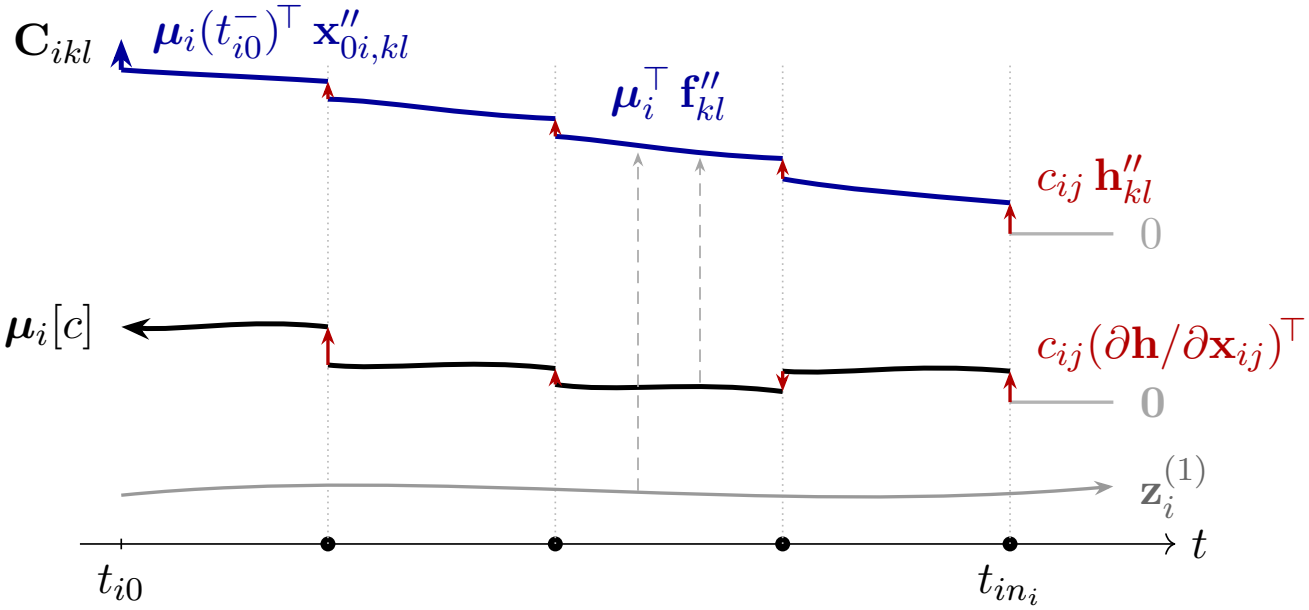
Adjoint construction of one entry **C**_*ikl*_ = ∑_*j*_ *c*_*ij*_**A**_*ijkl*_ of the exact inner Hessian (Eq. 21). The first-order system 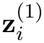 is integrated forward and stored (bottom). The adjoint ***µ***_*i*_ [*c*] is integrated backward from zero, jumping at each observation (middle). During the same backward sweep, a quadrature accumulates **C**_*ikl*_ from 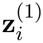 and ***µ***_*i*_ [*c*] (top), so no second-order sensitivities are integrated. Dose events, which add jumps (Appendix 7), are not drawn. Under the full Laplacian method, the adjoints ***ρ***_*il*_ supply the log-determinant derivative in the same way (not drawn).

#### Log-determinant derivative

The full Laplacian method makes *π*_*i*_ depend on **A**_*ij*_ through **C**_*i*_, with differential *dπ*_*i*_ = tr(**W**_*i*_ *d***H**_*i*_) and 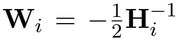 [9, 10]. The differential is linear in *d***A**_*ij*_ with the same weight **W**_*i*_ for every observation: the seeds of *π*_*i*_ on **A**_*ij*_ are *c*_*ij*_**W**_*i*_, and since Λ_*i*_ depends on **A**_*ij*_ only through *π*_*i*_, so are those of Λ_*i*_. The seeds therefore involve **A**_*ij*_, and act on its derivatives, only through *κ*_*ij*_ = tr(**W**_*i*_**A**_*ij*_) at fixed **W**_*i*_. One contracted second-order state ***σ***_*i*_ =∑_*kl*_ **W**_*ikl*_ *d*^2^**x**_*i*_ */d****η***_*ik*_ *d****η***_*il*_ of *n*_*x*_ equations supplies *κ*_*ij*_, with multiplier ***µ***_*i*_ [*c*]. The third-order part of Eq. (17) is then ∑_*j*_ *c*_*ij*_ *∂κ*_*ij*_*/∂****η***_*ik*_, a first derivative of *κ*_*ij*_ at fixed **W**_*i*_, and Eq. (17) follows from *q* adjoints ***ρ***_*il*_ driven by ***µ***_*i*_[*c*] and *q* quadratures (derivation in Appendix 6), without the full second-order system or third-order sensitivities. Since **W**_*i*_ is constant in time, the adjoints ***ρ***_*il*_ are linear combinations of the derivatives of ***µ***_*i*_[*c*] along the random effects, which can be integrated in the same backward sweep as ***µ***_*i*_[*c*].

For FOCE/FOCEI, 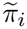 depends only on (**ŷ**_*ij*_, **a**_*ij*_), so no ***σ***_*i*_ is needed: Eq. (21) evaluates the second-order part 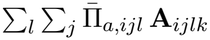of Eq. (17), with the seeds 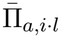 on the columns **a**_*ijl*_, from *q* adjoints 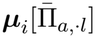 and *q* quadratures.

With these contractions, the backward sweep runs over the first-order system 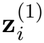 under FOCE/FOCEI and, instead of the second-order system **z**_*i*_, over 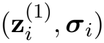 at fixed **W**_*i*_ under the full Laplacian method. The adjoint of this system is block triangular and linear in the seeds. The column components are the stored adjoints of *∂π*_*i*_*/∂****η***_*i*_ minus *λ*_*il*_ ***µ***_*i*_[*c*], the component for ***σ***_*i*_ is ***µ***_*i*_[*c*], and only the component for **x**_*i*_, of *n*_*x*_ equations, is integrated anew. Under FOCE/FOCEI, this component can also be integrated in the same sweep as the other adjoints, because ***λ***_*i*_ enters its seeds linearly. The cost is *q* further adjoints of **x**_*i*_, which the mode derivative in Algorithm 1 also requires.

### The observed information

The mode adjoint also simplifies the observed information. Because 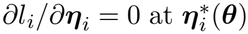 for every ***θ***, the last term of Eq. (11) vanishes along the mode for any fixed ***λ***_*i*_ [11]. With ***λ***_*i*_ fixed at its value at the point of evaluation, 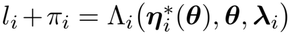 along the mode near that point. Differentiating this identity twice, the term in the second mode derivative carries 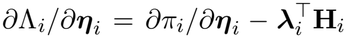, which vanishes by Eq. (10). The second total derivative of the log likelihood with respect to the parameters, through the mode as well as explicitly, gives the population Hessian, whose negative is the observed information:

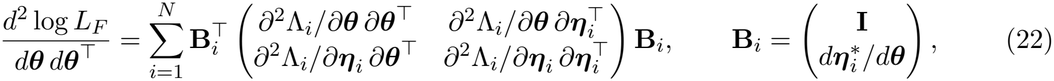

the reduced Hessian of the Lagrangian Λ_*i*_ with respect to the basis **B**_*i*_ [19, Sect. 18.3, 20, Ch. 14], where **B**_*i*_ contains the first mode derivative (Eq. 8). Neither the second mode derivative nor the derivative of ***λ***_*i*_ is required, but the first mode derivatives in **B**_*i*_ still are. Because **W**_*i*_ is the derivative of *π*_*i*_ with respect to **H**_*i*_, whereas ***λ***_*i*_ multiplies *∂l*_*i*_*/∂****η***_*i*_, which vanishes along the mode, **W**_*i*_ is not held fixed in the second derivative. At a regular interior optimum with positive-definite observed information, its inverse is the usual estimate of the asymptotic covariance of the estimates, and the standard errors are the square roots of the diagonal of this inverse.

Under FOCE/FOCEI, one backward sweep over the first-order system 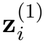, with the tangents of 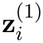, its forward sensitivities along the *q* + *p* directions, gives the 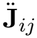 term of the second derivatives of Λ_*i*_ as pair quadratures, and the output-Hessian and explicit terms complete them (derivation in Appendix 8). Along ***η***_*ik*_ the tangent is a slice of the second-order random-effect system, **z**_*i*_ for *r* = 2, which by mu-referencing also serves the mu-referenced directions.

The full Laplacian method computes **C**_*i*_ from the adjoint ***µ***_*i*_[*c*], so the construction applies to the extended system 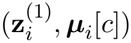 in place of 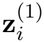 (derivation in Appendix 9). The tangents of ***µ***_*i*_ [*c*] contained in this system are directional second-order adjoints [21]. Integrating the tangents of ***σ***_*i*_ forward instead would require contracted third-order sensitivities.

### Numbers of sensitivity equations

To compare the constructions, we count the equations of the dense forward and backward systems for the *n*_*x*_ state variables, including the model equations and excluding quadratures, for FOCE/FOCEI and the full Laplacian method. With ^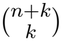^ distinct derivatives up to order *k* in *n* directions, forward sensitivities with mu-referencing involve at most one parameter direction and require

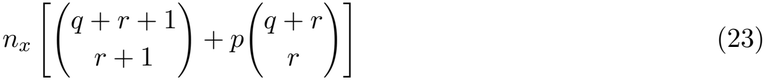

forward equations, with *q* random effects, each paired with one mu-referenced structural parameter, and *p* structural parameters without a random effect. Without mu-referencing, with one structural parameter per random effect, *q* + *p* replaces *p*. With *r* = 1 the count without mu-referencing is that of the forward system of [4]. The backward sweep replaces the *p* blocks of mixed sensitivities by one backward system, and the contractions shrink the forward system to 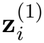, with ***σ***_*i*_ under the full Laplacian method. Backward, the gradient integrates ***µ***_*i*_[*c*], the *q* adjoints for *∂π*_*i*_*/∂****η***_*i*_ and, when *p >* 0, the sweep component for **x**_*i*_, in total

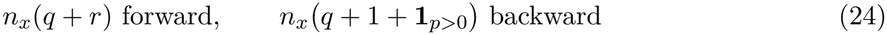

equations, 2*q* + 1 + *r* + **1**_*p>*0_ per state variable, linear in *q*.

For the observed information, the forward construction [5] requires the second mode derivative and forward sensitivities of order *r* + 2 with at most two parameter directions,

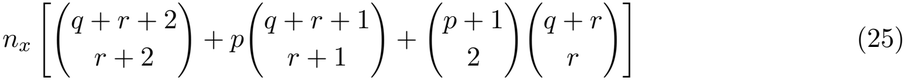

equations with mu-referencing, and *q* + *p* in place of *p* without mu-referencing. Under FOCE/FOCEI, the observed information (Eq. 22) requires the second-order random-effect system with *p* tangents of 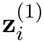 and one backward sweep over 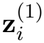,

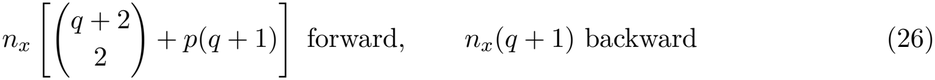

equations. The full Laplacian method extends this system to 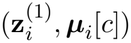. Backward, the method integrates ***µ***_*i*_[*c*] and the *q*+1 blocks of the adjoint of 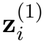, plus one tangent of ***µ***_*i*_ [*c*] per random effect, per parameter without a random effect and per additional residual-only direction that changes the seeds *c*_*ij*_ other than by a common factor (*n*_*σ*_ of them, *n*_*σ*_ = 0 for a single additive variance). Forward, the method adds the multiplier ***σ***_*i*_ of the ***µ***_*i*_[*c*] equation. In total,

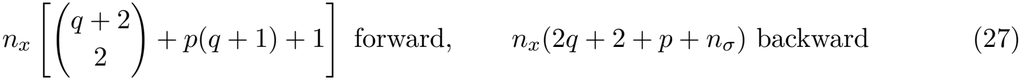

equations. Without mu-referencing, *q* + *p* replaces *p* in Eqs.~(26) and (27). The observed-information count grows with *p*^2^ for forward sensitivities and with *p* for the adjoint route. With *q*, this count grows quadratically for the adjoint route, instead of cubically under FOCE/FOCEI and with the fourth power under the full Laplacian method.

Equations (23)–(27) are upper bounds [15, Ch. 7]. The sensitivities of a state variable in a direction vanish identically when no path through the state Jacobian’s structurally nonzero entries leads to that state variable from the state variables whose right-hand side, initial value or dose depends on that direction. With dosing jumps, the reachability criterion also includes paths through the Jacobians of the jump maps. Adjoints vanish identically for state variables from which no observed state variable can be reached.

## Methods

To quantify the reduction, we compared three routes by their numbers of sensitivity equations. Forward sensitivities were counted without mu-referencing (F_0_), in the random effects and every structural parameter, and with mu-referencing (F_*µ*_), Eqs. (23) and (25). The third route was the adjoint route (Adj), Eqs. (24), (26) and (27), with its forward and backward equations added and *n*_*σ*_ = 1, as for a proportional residual model. Per state variable the counts depend only on *q, p, r* and *n*_*σ*_. We evaluated them for *q* = 3 random effects at *p* = 2 and at *p* = 12, and for *q* = 1, …, 12 at *p* = 2. The counts of the FOCE/FOCEI and full Laplacian gradients were also evaluated for the benchmark models of [4], against forward sensitivities without mu-referencing (Table 1). The identities were verified numerically (Appendix 10).

**Table 1.**
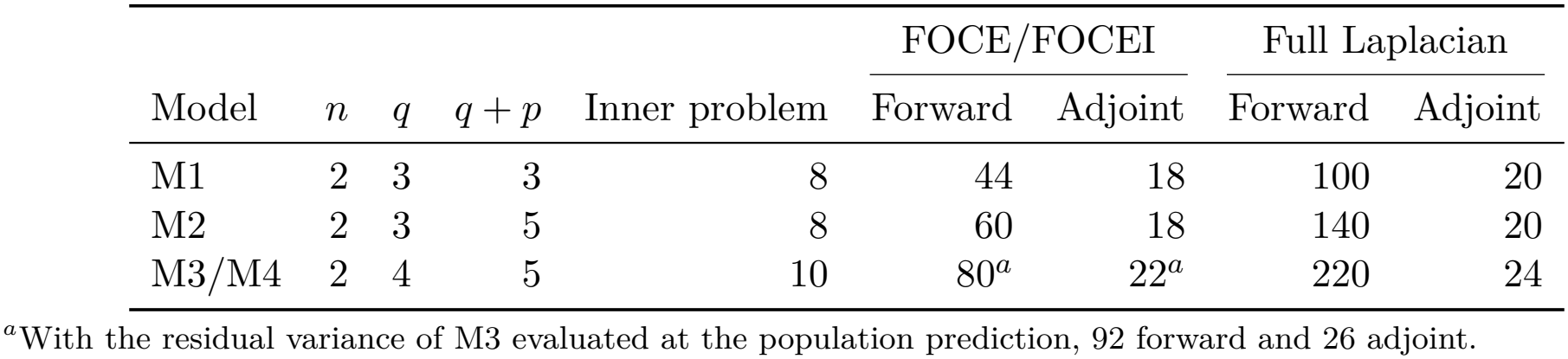
Numbers of differential equations per individual for the gradient in the benchmark models of Almquist et al. (M1 to M3 fitted by FOCE, M4 by FOCEI on the model of M3), with *n* state variables, *q* random effects and *q* + *p* structural parameters in the differential equations, without mu-referencing. Inner problem: *n*(1 + *q*); forward: Eq. (23) with *q* + *p* in place of *p*, which is *n*(1 + *q*)(1 + *p* + 3*q/*2) for FOCE/FOCEI and is extrapolated here to *r* = 2 for the full Laplacian method; adjoint: forward plus backward equations (Eq. 24), with the backward sweep, since no parameter is mu-referenced. The starting values from the mode derivative add *nq* backward equations under FOCE/FOCEI and none under the full Laplacian method.

## Results

Algorithm 1 outlines estimation with the adjoint construction of the Theory, following the structure of [4]. Each outer iteration loops over individuals, solves the inner problem and integrates the backward systems of the gradient, whose sums give the population gradient. As in [4], the mode derivative (Eq. 8) gives the starting values of the next inner problem. The columns of the mode derivative for the mu-referenced parameters follow from **H**_*i*_ and **Ω**^*−*1^, with an explicit term when the parameter also enters the residual model or **Ω**. The columns for the *p* parameters without a random effect require one adjoint of **x**_*i*_ per random effect. Under the full Laplacian method these adjoints are −∑_*l*_**H**_*ikl*_***ρ***_*il*_, which are already integrated, and under FOCE/FOCEI the adjoints add *n*_*x*_*q* backward equations to Eq. (24). After convergence, one further loop over individuals gives the observed information from the fitted modes, without reoptimization.

### Algorithm 1

Estimation with exact gradients and observed information

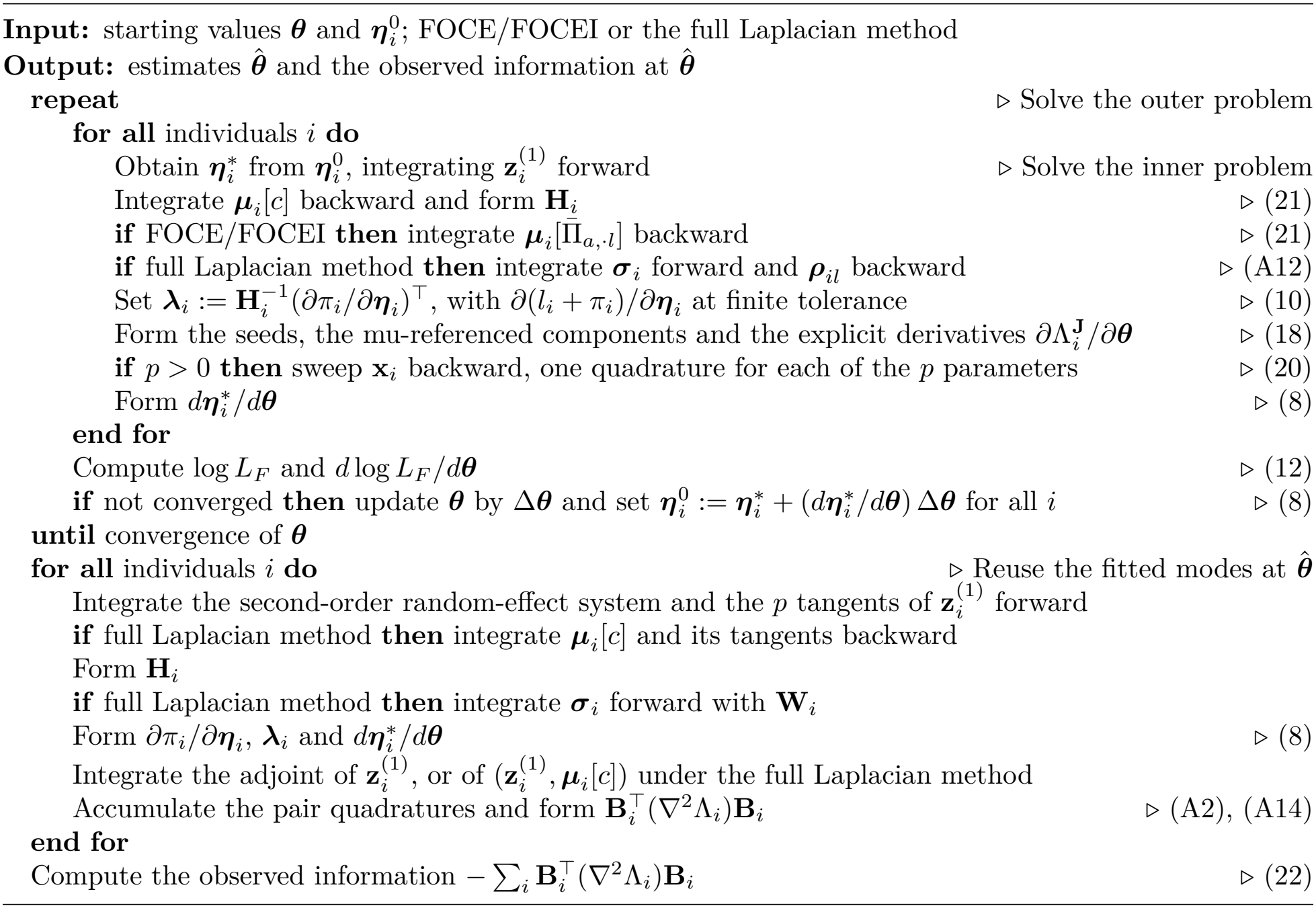

Fig. 3 compares the numbers of sensitivity equations of the three routes. At *q* = 12 and *p* = 2, the adjoint route required 27 equations per state variable for the FOCE/FOCEI gradient against 117 for forward sensitivities with mu-referencing, and 147 against 3003 for the full Laplacian observed information. For *q* = 3 random effects, raising *p* from 2 to 12 lowered the ratio of these two counts from 50% to 16% for the FOCE/FOCEI gradient and from 29% to 8% for the full Laplacian observed information. With every structural parameter mu-referenced (*p* = 0), the adjoint route required fewer equations for the gradient than forward sensitivities from *q* = 3 random effects under FOCE/FOCEI and from *q* = 2 under the full Laplacian method.

**Fig. 3.**
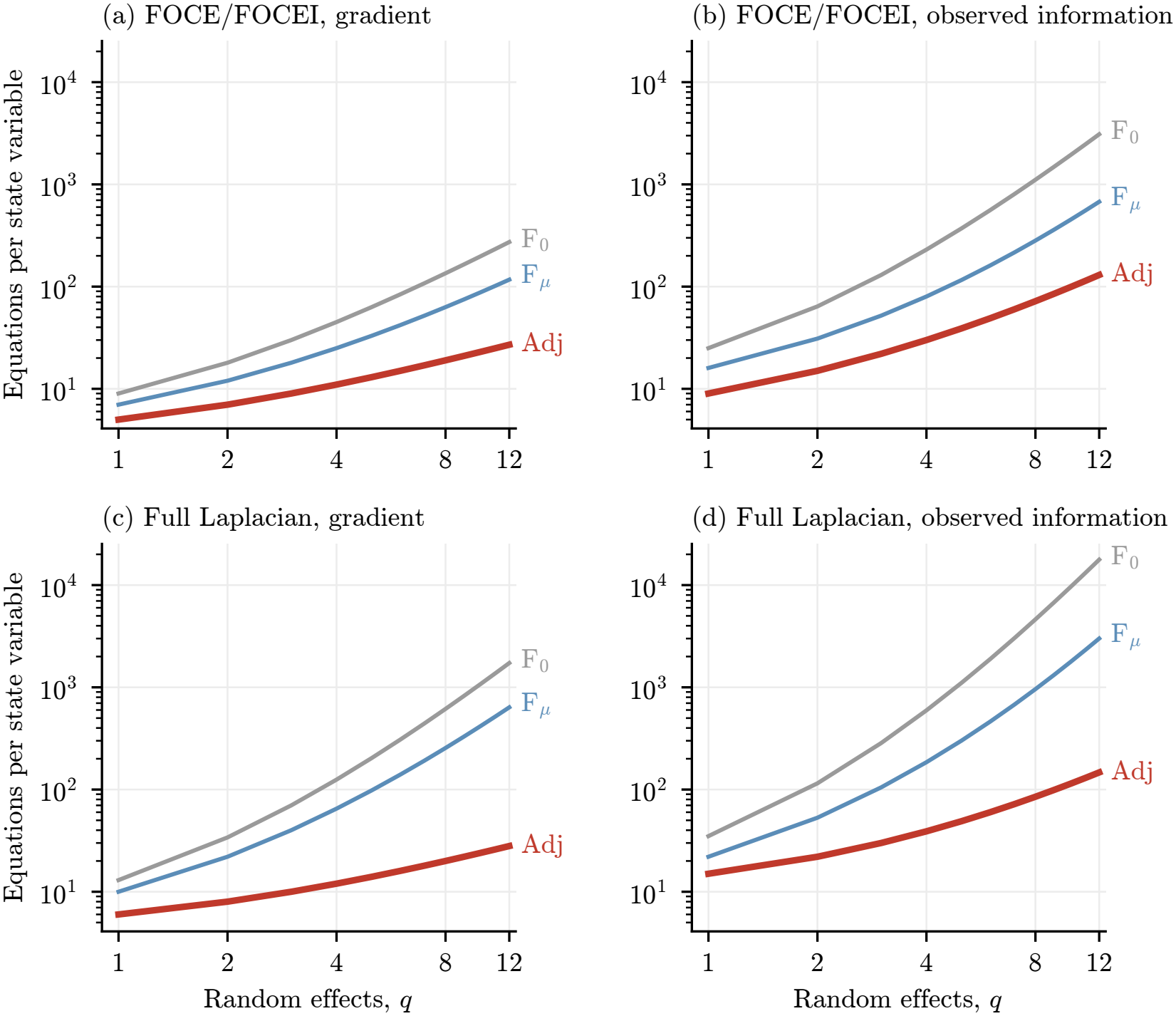
Numbers of sensitivity equations per state variable against the number of random effects *q*, with *p* = 2 structural parameters without a random effect, under FOCE/FOCEI (a, b) and the full Laplacian method with *n*_*σ*_ = 1 (c, d), for the gradient (a, c) and the observed information (b, d). F_0_: forward sensitivities without mu-referencing; F_*µ*_: forward sensitivities with mu-referencing; Adj: adjoint route with mu-referencing, forward and backward equations added. Quadratures and the equations for the starting values of the mode derivative are not counted. Both axes are logarithmic.

For the benchmark models of [4], the adjoint construction required 18 to 22 equations per individual for the FOCE/FOCEI gradient (24 to 30 with the starting values of the mode derivative) and 20 to 24 for the full Laplacian gradient, against 44 to 80 and 100 to 220 with forward sensitivities. Its forward part is the inner-problem system, with ***σ***_*i*_ under the full Laplacian method (Table 1).

## Discussion

In this study, we derived an adjoint construction that reduces the number of sensitivity equations required for the exact gradient and observed information of the Laplacian population likelihood family, compared with forward sensitivities. We showed that, beyond the mode adjoint, the remaining higher-order sensitivities enter the gradient only through fixed-weight sums over the observations, supplied by adjoint states and, under the full Laplacian method, one contracted state. For the observed information, holding the mode adjoint fixed removes the second mode derivative (Eq. 22). Together, these results reduce the gradient and the observed information of this family to forward sensitivities of at most second order.

The advantage of the adjoint construction over forward sensitivities grows with the size of the model. With more random effects, the equation count of the gradient grows linearly, instead of quadratically under FOCE/FOCEI and cubically under the full Laplacian method. The construction requires fewer sensitivity equations, unless the model has very few random effects and few other structural parameters. Fewer equations reduce the work of the differential-equation solver, but do not translate directly into a shorter run time, which also depends on the solver, on storing the forward solution for the backward sweeps [13, 21] and on evaluating the quadratures [21].

For differential-equation models, the construction extends previous work by applying adjoint methods not only to the mode, but also to the higher-order sensitivities. The mode adjoint was already used for exact gradients of Laplace-approximated likelihoods [9–11]. We carry the same reverse differentiation into the random-effect sensitivity equations, by applying the sensitivity-adjoint Hessian of differential-equation likelihoods [13]. This step provides the higher-order adjoint methods that Margossian expected to be needed [10]. Almquist et al. [4] obtained the FOCE/FOCEI gradient by integrating second-order sensitivity equations forward, and anticipated third-order equations for the full Laplacian method. Here, backward sweeps replace these second- and third-order equations, with one contracted state under the full Laplacian method. An alternative to the construction is reverse-mode differentiation of the complete estimation procedure, which can involve reversing both the iterations of the inner optimizer and the steps of the time integrator [15, Chs. 12 and 15]. In our construction, the mode adjoint avoids differentiation through the inner iterations, and the adjoint equations can be integrated backward in time or replaced by the discrete adjoint of the forward solver. For closed-form solutions, the backward sweep and the contractions reduce to reverse-mode derivatives of the explicit expressions, as in automatic-differentiation software for Laplace approximations [9].

The limitations of the construction concern the required derivatives and the assumptions about the model. First, the partial derivatives of the model functions themselves remain, up to third order for the gradient and fourth order for the observed information, but can be supplied by automatic or symbolic differentiation [4, 15]. Second, the derivation assumes sufficiently smooth model functions, a nonsingular inner Hessian at the mode and a residual covariance that depends on the state variables and random effects only through the prediction. The derivation also assumes that the order of events, such as doses, and observations does not change locally, although the times of the events may depend on the parameters and random effects, as with a lag time or the duration of an infusion.

The construction offers opportunities for larger models and for wider applications. The reduction in the number of gradient equations may be particularly useful with many random effects, as in models with inter-occasion variability, where each occasion can introduce new random effects. The same holds with many structural parameters without a random effect, as in large pharmacodynamic, physiologically based pharmacokinetic and quantitative systems pharmacology models [22, 23], for which the reduction may make mixed-effects estimation more practical, provided that the data identify their parameters. The contractions extend beyond these models, because they depend neither on the distribution of the observations nor on the Laplacian form of the objective. For count or censored observations, only the seeds change under the full Laplacian method, and the adjoint equations remain the same. The contractions could be applied to other objectives as well, such as adaptive Gauss–Hermite quadrature [24]. Finally, the exact population Hessian can drive a Newton-type outer optimizer [19, Ch. 3] in addition to providing standard errors.

## Conclusions

This study provides a mathematical framework for exact gradients and standard errors in nonlinear mixed-effects models that requires fewer sensitivity equations than forward sensitivities. The higher-order sensitivities of the exact gradient of the Laplacian population likelihood family enter only through fixed-weight sums over the observations, which adjoint states supply, with one contracted second-order state under the full Laplacian method. The equation count of the gradient grows linearly with the number of random effects but, beyond one backward system, not with the number of parameters without a random effect. The exact observed information requires no second mode derivative, and its equation count grows linearly with the number of parameters without a random effect. Exact gradients and standard errors of this family thereby require forward sensitivities of at most second order, against up to fourth order without adjoint states. With fewer equations to solve, large and complex nonlinear mixed-effects models can be estimated more efficiently.

## Supporting information

Online Resource 1

## Declarations

### Code availability

The adjoint construction of the gradient and observed information described here for FOCE, FOCEI and the full Laplacian method is implemented in the open-source R package nlmixr2 [25], available at https://github.com/nlmixr2/nlmixr2est.

The numerical verification (Appendix 10) uses the custom Python scripts in analysis/ (Online Resource 1), with JAX [26], NumPy and SciPy, independently of nlmixr2, on the simulated dataset <monospace>analysis/twocmt_oral.csv</monospace>, and on a simulated example with moving event times. Fig. 3 is drawn from the count formulas by <monospace>analysis/figure_scaling.py</monospace>.

## Appendices

## Appendix 1: General principle

Let **u**_*i*_(**p**) solve **E**(**u**_*i*_, **p**) = 0, where **E** collects the differential equations of **u**_*i*_ and their initial, terminal and event conditions and *∂***E***/∂***u**_*i*_ is invertible, with **E** and Ψ twice continuously differentiable. A function Ψ(**u**_*i*_(**p**), **p**) equals 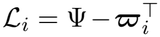**E** for any fixed ***ϖ***_*i*_. With ***ϖ***_*i*_ chosen such that *∂L*_*i*_*/∂***u**_*i*_ = 0,

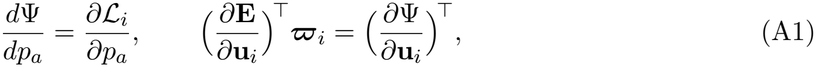

and differentiating Ψ = *L*_*i*_ twice at fixed ***ϖ***_*i*_ gives

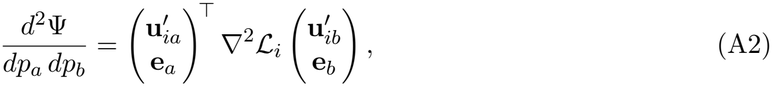

with 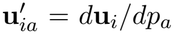and **e**_*a*_ the *a*-th coordinate vector [20, Ch. 14]. The second derivative therefore requires the first-order sensitivities of **u**_*i*_ only. The backward systems of this paper are the multipliers ***ϖ***_*i*_ for different choices of **u**_*i*_ and Ψ. Other conditions on the state variables, such as a steady state or a delayed state, enter through **E** in the same way if **u**_*i*_ remains sufficiently smooth in **p**, and can add equations to the counts given here.

## Appendix 2: Finite tolerance

Let the computed mode be 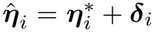. Expanding the data term and its gradient in ***η***_*i*_ around 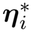,

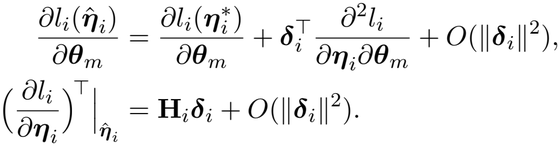

The part 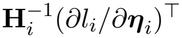of the adjoint vector contributes 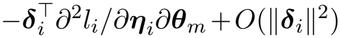 to Eq. (12), cancelling the first-order error of the data term. With this adjoint vector, 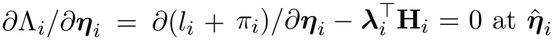, which gives Eq. (18) at the computed mode. The penalty term keeps a first-order error in ***δ***_*i*_, and Eq. (22) uses the exact mode. The objective (Eq. 6) also keeps a first-order error: its data term is stationary at 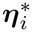 and changes only at second order in ***δ***_*i*_, whereas its penalty term changes by (*∂π*_*i*_*/∂****η***_*i*_) ***δ***_*i*_ to first order. A mode that attains the maximum of *l*_*i*_ to within *ε* therefore leaves an error of order 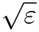 in the objective. The term 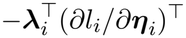of Eq. (11) equals −(*∂π*_*i*_*/∂****η***_*i*_) ***δ***_*i*_ to first order. Since *∂*Λ_*i*_*/∂****η***_*i*_ = **0** at 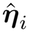, and Λ_*i*_ equals the objective at 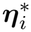 for any ***λ***_*i*_, Taylor’s theorem with integral remainder gives, at fixed ***λ***_*i*_,

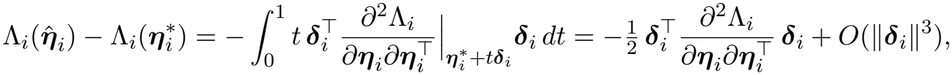

so Λ_*i*_ at the computed mode differs from the objective at the exact mode only at second order in ***δ***_*i*_.

## Appendix 3: Seeds

For a scalar observation with residual variance *R*_*ij*_(ŷ_*ij*_, ***θ***), let *l*_*ij*_ be its contribution to Eq. (5), *c*_*ij*_ *= ∂l*_*ij*_*/∂*ŷ_*ij*_, and 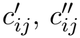 its derivatives in **ŷ**_*ij*_. Differentiating once and twice in the random effects gives

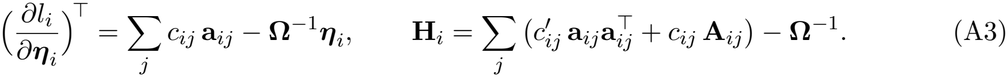

At fixed explicit parameters, 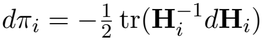 gives

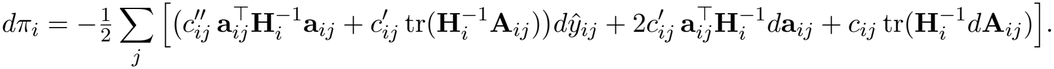

Adding the derivatives of 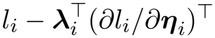 gives, for the full Laplacian method,

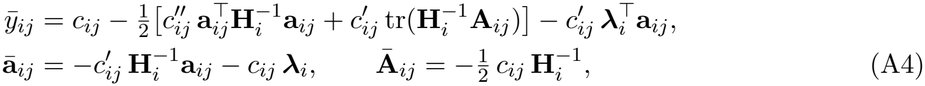

The off-diagonal entries of **Ā**_*ij*_ are doubled for symmetric storage, and 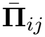 collects the terms from *dπ*_*i*_. For FOCE/FOCEI, 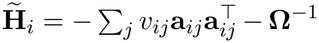 with 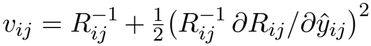 (FOCEI) or 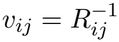 (FOCE, with *R*_*ij*_ independent of ***η***_*i*_), and the same steps give

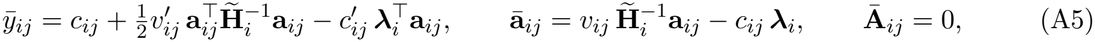

with 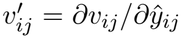 (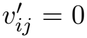 under FOCE). Simultaneous observations with independent residual errors enter as separate scalar observations. With correlated residual errors, the seeds follow in the same way from matrix derivatives, and the adjoint equations do not change.

## Appendix 4: Mu score

Under mu-referencing, the contraction (Eq. 15) in ***θ***_*k*_ equals that in ***η***_*ik*_,

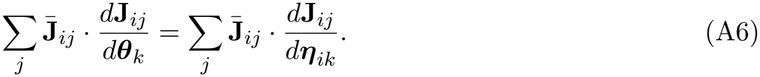

Stationarity of Λ_*i*_ in ***η***_*i*_ (by the optimality condition and Eq. (10)) makes the prediction-dependent part of its ***η***_*i*_-derivative cancel the explicit part 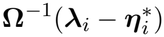, and Eq. (A6) gives Eq. (18).

## Appendix 5: State adjoint

For seeds *s*_*ij*_, the adjoint state ***µ***_*i*_[*s*] of **x**_*i*_ solves, backward in time from ***µ***_*i*_ = 0 after the last observation,

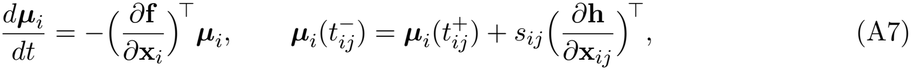

the multiplier of Eq. (1) for **u**_*i*_ = **x**_*i*_ and Ψ the seeded sum of the predictions. Equation (A2) is then Eq. (21).

## Appendix 6: Log-determinant derivative under the full Laplacian method

With 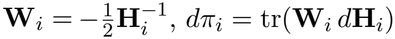 and Eq. (A3) give

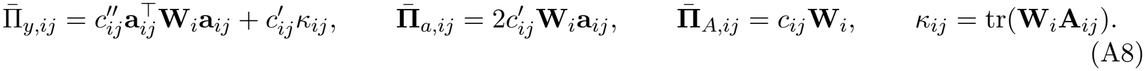

The second-order sensitivities **X**_*ikl*_ = *d*^2^**x**_*i*_*/d****η***_*ik*_ *d****η***_*il*_ are linear in their forcing 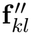, so at fixed **W**_*i*_ the contraction ***σ***_*i*_ = ∑_*kl*_ **W**_*ikl*_**X**_*ikl*_ solves

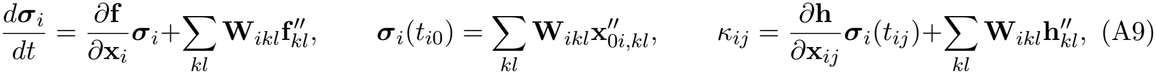

with multiplier ***µ***_*i*_[*c*] for the seeds *c*_*ij*_ on *κ*_*ij*_. Along ***η***_*ik*_,

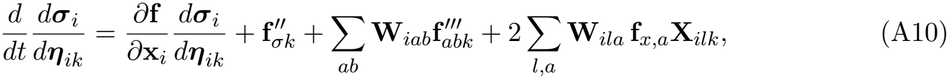

with 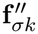 along (***σ***_*i*_, 0), third derivatives along the first-order tangents, **f**_*x,a*_ and **h**_*x,a*_ the derivatives of *∂***f** */∂***x**_*i*_ and *∂***h***/∂***x**_*ij*_ along the tangent of ***η***_*ia*_, and the factor 2 from the symmetry of **W**_*i*_. One adjoint per column *l*, zero after the last observation, contracts the **X**_*ilk*_ here and in 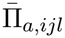,

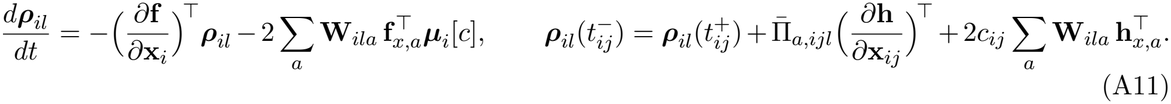

and Eq. (21) with ***ρ***_*il*_ and ***µ***_*i*_[*c*] gives

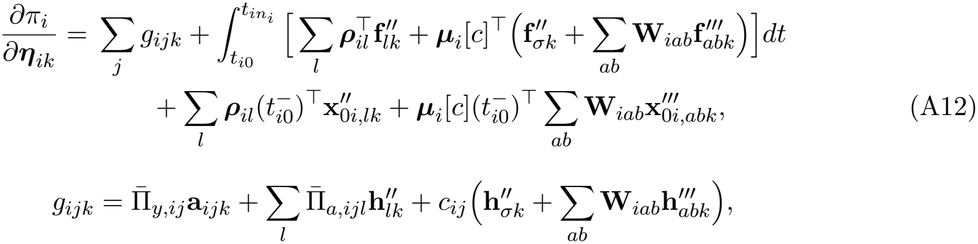

that is, Eq. (17) from *q* adjoints and *q* quadratures.

## Appendix 7: Events

An event at a fixed time *τ*, such as a dose, adds the condition **x**_*i*_(*τ* ^+^) = **K**(**x**_*i*_(*τ* ^*−*^), *τ*, ***θ, η***_*i*_) to **E**, with jump map **K**. The adjoint then jumps by the transpose, ***µ***_*i*_(*τ* ^*−*^) = (*∂***K***/∂***x**_*i*_)^*⊺*^***µ***_*i*_(*τ* ^+^), and the first and second derivatives of **K**, contracted with the adjoint after the event, add to the corresponding quadratures, with the corresponding point terms in Eq. (A12). An observation at an event time uses a prescribed pre- or post-event state, and coinciding backward jumps are applied in reverse order. The jump maps of the sensitivity systems are the total derivatives of this condition along the random effects, and that of ***σ***_*i*_ is its second derivative weighted by **W**_*i*_. The jump of 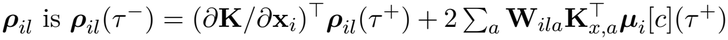, with **K**_*x,a*_ defined as **f**_*x,a*_.

Let the time *τ* depend on ***θ*** or ***η***_*i*_, as with a lag time or the duration of an infusion, and let *τ*_0_ be its value at the point of evaluation, held fixed under differentiation. With **f** ^*−*^ and **f** ^+^ the right-hand sides of Eq. (1) before and after the event, and 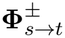 their solution maps from time *s* to time *t*, the event is equivalent to one at the fixed time *τ*_0_ with the jump map

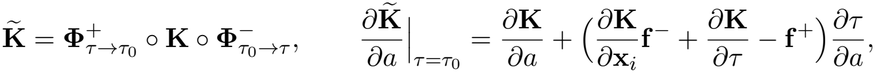

a zero-time discontinuity mapping [27], whose first derivative gives the known jump of the forward sensitivities [17]. 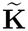 replaces **K** throughout. At *τ*_0_ the two maps and all their derivatives in **x**_*i*_ agree. Derivatives that involve *a* can differ and follow by differentiating the composition before setting *τ* = *τ*_0_. These derivatives are evaluated only at the event and add no differential equations. No observation or other event may coincide with an event whose time depends on the parameters.

## Appendix 8: Second derivatives of the Lagrangian

For directions *a* and *b* among the *q* + *p*, with 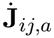 the derivative of **J**_*ij*_ along *a*,

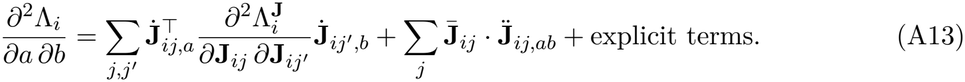

Cross terms between observations run through the inner Hessian in the penalty. The explicit terms are the derivatives at fixed **J**_*ij*_ and their mixed terms with 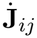, through which residual-error and covariance parameters enter without a state tangent. For FOCE/FOCEI, 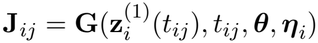 and 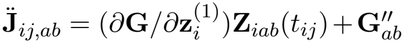 with 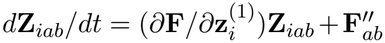 and 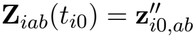 so Eq. (21) with the sweep adjoint ***ν***_*i*_ gives

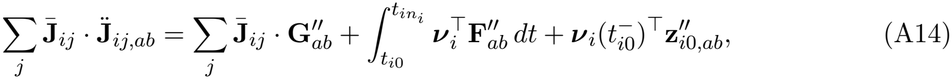

with second derivatives along the tangents of 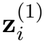 and *a, b* [13, Lemma 2, see also 18]. Inserted into Eq. (22), they give the population Hessian.

## Appendix 9: Observed information over an extended system

For 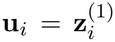 and Ψ = Λ_*i*_, Eq. (A2) is Eqs. (A13) and (A14). For the full Laplacian method, 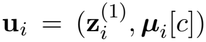 and 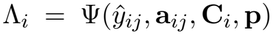 depends on ***µ***_*i*_[*c*] only through **C**_*i*_, with weight **W**_*i*_. The multiplier of *−d****µ***_*i*_*/dt* − (*∂***f** */∂***x**_*i*_)^*⊺*^***µ***_*i*_ = 0 is then ***σ***_*i*_ of Eq. (A9), with its initial condition from the 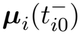term of Eq. (21). This gives Eq. (27).

## Appendix 10: Numerical verification

We verified the identities numerically for the full Laplacian method and FOCEI on the two-compartment oral model of [5], with three mu-referenced random effects and *p* = 2. The largest scaled differences were 1.4 *×* 10^*−*14^ between the adjoint gradient of Algorithm 1 and the gradient from forward random-effect sensitivities, 2.0 *×*10^*−*12^ between a sweep-based gradient and central differences of the objective, and 7.3 *×* 10^*−*16^ between the population Hessian and that of the forward construction of [5]. For parameter-dependent event times, in a one-compartment model with a lag time and an estimated infusion duration, both gradients and the FOCEI observed information agreed to 9.8 *×* 10^*−*10^ with derivatives of a solution with moving event times (Online Resource 1).

## Footnotes

1 A prediction-dependent residual covariance evaluated at the population prediction **ŷ**_*ij*_ (***θ*, 0**) under FOCE adds one solution and one adjoint at ***η***_*i*_ = **0** to the gradient and their forward sensitivities to the observed information. The constructions, counts and Algorithm 1 below exclude this variant.

