## Supplementary material for "Efficient adjoint contraction of higher-order sensitivities for the Laplacian population likelihood family": Online Resource 1: check_sensitivity_adjoint.py

```
"""Checks of Algorithm 1 as stated in the manuscript (run after shortcuts_twocmt.py).

1. Mu score (Eq. 18): for every subject, away from the estimates, the
   mu-referenced gradient components from the backward sweep equal
   [Omega^-1 (eta* - lambda)]_k.
2. Sensitivity-adjoint contraction (Eq. A14): for every subject at the
   estimates, sum_j Jbar_j . Jddot_ab from the gradient's single backward sweep with
   pair quadratures, with random-effect tangents taken as slices of the forward
   order-(r+1) system and one forward tangent per parameter without a random effect,
   against the Hessian of sum_j Jbar_j . J_j(phi) by automatic differentiation.
3. Observed information end to end by the information loop of Algorithm 1 (Eqs. A13,
   A14 and 22, with the full double sum over observations in the first term),
   summed over subjects, against the forward construction of the companion paper on the observed information (reference 5 of the manuscript).

All derivatives are those of the fixed-step RK4 discretisation and its discrete
adjoint, as in shortcuts_twocmt.py.

Run from the folder that contains analysis/:
    uv run --no-project --with jax --with scipy python analysis/check_sensitivity_adjoint.py
"""
import json
from pathlib import Path
import sys

import numpy as np
import jax
import jax.numpy as jnp

sys.path.insert(0, str(Path(__file__).resolve().parent))
import shortcuts_twocmt as m  # noqa: E402

tmap = jax.tree_util.tree_map
Q = m.Q


def tree_dot(a, b):
    return sum(jnp.sum(x * y) for x, y in zip(jax.tree_util.tree_leaves(a), jax.tree_util.tree_leaves(b)))


def d2(fun, Z, p, ta, ea, tb, eb):
    inner = lambda Z, p: jax.jvp(fun, (Z, p), (ta, ea))[1]
    return jax.jvp(inner, (Z, p), (tb, eb))[1]


# ---------------------------------------------------------------- 1. mu score

def mu_score_check(ctx, fam, b, eta, d):
    """Sweep components of the mu-referenced parameters and Eq. 18."""
    _, lsig, lom = m.unpack(b)
    phi = m.phi_of(b, eta)
    base = ctx.E[2]
    Zpre, Zobs = base.forward_store(phi, ctx.obs_idx)
    Y = base.outputs(Zobs, phi)
    J = m.dense(base, Y, 2)
    H = m.H_exact(J[0], J[1], J[2], d, lsig, lom)
    if fam == "laplace":
        s = jax.grad(lambda Jr: m.pi_of(fam, Jr, d, lsig, lom))(J[:3])
        gpi = base.reverse(Zpre, Zobs, m.block_seeds(base, Y, 2, s), phi, ctx.obs_idx)[:Q]
    else:
        gpi = m.grad_pi_shift(fam, J, d, lsig, lom)
    lam = jnp.linalg.solve(H, gpi)
    sweep = m.subject_grad_lean(ctx, fam, b, eta, d)[1][:Q]
    return sweep, m.omega_inv(lom) @ (eta - lam)


# ---------------------------------------------------------------- 2./3. Algorithm 1

def algorithm1(ctx, fam, b, eta, d):
    """Information loop of Algorithm 1 for one subject. Returns (contraction by the sweep, its AD
    reference, population-Hessian contribution 9x9)."""
    _, lsig, lom = m.unpack(b)
    phi = m.phi_of(b, eta)
    r = m.R_ORDER[fam]
    hi, eng = ctx.E[r + 1], ctx.E[r]
    obs = ctx.obs_idx
    # forward random-effect system of order r+1; exact H; adjoint vector
    Zpre_h, Zobs_h = hi.forward_store(phi, obs)
    Jh = m.dense(hi, hi.outputs(Zobs_h, phi), r + 1)
    H = m.H_exact(Jh[0], Jh[1], Jh[2], d, lsig, lom)
    lam = jnp.linalg.solve(H, m.grad_pi_shift(fam, Jh, d, lsig, lom))
    Zpre, Zobs = Zpre_h[:r + 1], Zobs_h[:r + 1]
    Y = eng.outputs(Zobs, phi)
    Jr = m.dense(eng, Y, r)
    xv0 = jnp.concatenate([eta, lsig[None], lom])            # explicit arguments of Lambda

    def Lam(Jr, xv):
        return m.Lambda(fam, Jr, xv[:Q], d, xv[Q], xv[Q + 1:], lam)

    seed = jax.grad(Lam)(Jr, xv0)                             # seeds Jbar
    blk = m.block_seeds(eng, Y, r, seed)

    # tangents of z, slices along the random effects, forward along the rest
    dirs = jnp.eye(5)[np.array(m.ETA + ctx.nonmu)]
    t_nm = jax.vmap(lambda e: jax.jvp(lambda ph: eng.forward_store(ph, obs), (phi,), (e,))[1])(dirs[Q:])
    sl = [(m.eta_tangent(Zpre_h, ctx.ups[(r, k)]), m.eta_tangent(Zobs_h, ctx.ups[(r, k)]))
          for k in range(Q)]
    Tpre = tmap(lambda *x: jnp.concatenate([jnp.stack(x[:Q]), x[Q]]), *[s[0] for s in sl], t_nm[0])
    Tobs = tmap(lambda *x: jnp.concatenate([jnp.stack(x[:Q]), x[Q]]), *[s[1] for s in sl], t_nm[1])
    n_phi = 5
    pairs = [(a, c) for a in range(n_phi) for c in range(a, n_phi)]
    ia = jnp.array([p[0] for p in pairs]); ib = jnp.array([p[1] for p in pairs])
    pick = lambda T, a: tmap(lambda t: t[a], T)

    # output terms and the single backward sweep with pair quadratures
    out = lambda Z, p: eng.lift(m.output, Z, p)

    def out_pair(k):
        a, c = ia[k], ib[k]
        per_obs = jax.vmap(lambda Zo, s, ta, tb: tree_dot(s, d2(out, Zo, phi, ta, dirs[a], tb, dirs[c])))
        return jnp.sum(per_obs(Zobs, blk, pick(Tobs, a), pick(Tobs, c)))
    q_out = jax.vmap(out_pair)(jnp.arange(len(pairs)))
    jumps_obs = jax.vmap(lambda Zo, s: jax.vjp(lambda Z: out(Z, phi), Zo)[1](s)[0])(Zobs, blk)
    jumps = tmap(lambda zb: jnp.zeros((m.N_STEPS,) + zb.shape[1:]).at[obs].set(zb), jumps_obs)
    Tpre_t = tmap(lambda t: jnp.moveaxis(t, 0, 1), Tpre)

    def body(carry, xs):
        nu, acc = carry
        Zp, jmp, Tp, t = xs
        nu = tmap(jnp.add, nu, jmp)
        step = lambda Z, p: eng.rk4(Z, t, p)
        quad = lambda k: tree_dot(nu, d2(step, Zp, phi, pick(Tp, ia[k]), dirs[ia[k]],
                                         pick(Tp, ib[k]), dirs[ib[k]]))
        acc = acc + jax.vmap(quad)(jnp.arange(len(pairs)))
        nu = jax.vjp(lambda Z: step(Z, phi), Zp)[1](nu)[0]
        return (nu, acc), None
    (_, q_sweep), _ = jax.lax.scan(body, (eng.zeros(), jnp.zeros(len(pairs))),
                                   (Zpre, jumps, Tpre_t, m.STEP * jnp.arange(m.N_STEPS)), reverse=True)
    vals = q_out + q_sweep          # initial state does not depend on phi here
    Bterm = jnp.zeros((n_phi, n_phi)).at[ia, ib].set(vals).at[ib, ia].set(vals)
    ref = jax.hessian(lambda p: tree_dot(blk, eng.outputs(eng.forward_store(p, obs)[1], p)))(phi)

    # Eq. A13, full double sum over observations in the first term
    Jdot = jax.vmap(lambda to, e: jax.jvp(lambda Zo, ph: m.dense(eng, eng.outputs(Zo, ph), r),
                                          (Zobs, phi), (to, e))[1])(Tobs, dirs)
    gJ = lambda Jr: jax.grad(Lam)(Jr, xv0)
    hvp = jax.vmap(lambda Jd: jax.jvp(gJ, (Jr,), (Jd,))[1])(Jdot)
    Aterm = jnp.array([[tree_dot(pick(Jdot, a), pick(hvp, c)) for c in range(n_phi)]
                       for a in range(n_phi)])
    gx = lambda Jr: jax.grad(Lam, argnums=1)(Jr, xv0)
    W_px = jax.vmap(lambda Jd: jax.jvp(gx, (Jr,), (Jd,))[1])(Jdot)      # (5, 7)
    W_xx = jax.hessian(Lam, argnums=1)(Jr, xv0)
    W = jnp.block([[Aterm + Bterm, W_px], [W_px.T, W_xx]])            # u = (phi, eta, lsig, lom)

    # map (b, eta) -> u, mode response and reduced Hessian (Eq. 22)
    L = np.zeros((12, 12))
    L[:5, :5] = np.eye(5); L[:Q, 9:] = np.eye(Q)                       # phi = s + (eta, 0, 0)
    L[5:5 + Q, 9:] = np.eye(Q); L[5 + Q, 5] = 1.0; L[6 + Q:, 6:9] = np.eye(Q)
    L = jnp.asarray(L)
    gl = lambda Jr, xv: m.grad_eta_l(Jr[0], Jr[1], xv[:Q], d, xv[Q], xv[Q + 1:])
    M_p = jax.vmap(lambda Jd: jax.jvp(lambda J_: gl(J_, xv0), (Jr,), (Jd,))[1])(Jdot).T
    M_x = jax.jacfwd(lambda xv: gl(Jr, xv))(xv0)
    M = jnp.concatenate([M_p, M_x], axis=1) @ L                        # d(dl/deta)/d(b, eta)
    D = -jnp.linalg.solve(H, M[:, :9])
    B = jnp.concatenate([jnp.eye(9), D])
    Hb = B.T @ (L.T @ W @ L) @ B
    return Bterm, ref, 0.5 * (Hb + Hb.T)


def main():
    root = Path(__file__).resolve().parent
    case = m.Case()
    ctx = case.ctx
    fit = np.load(root / "shortcuts-results" / "fit.npz")
    res = {}
    for fam in m.R_ORDER:
        b_est = jnp.asarray(fit[f"{fam}_b"])
        # 1. mu score away from the estimates (the point of the gradient checks)
        b_off = b_est + 0.1
        modes_off = case.modes(b_off, fit[f"{fam}_modes"], tol=1e-12)
        mu = jax.jit(lambda e, d: mu_score_check(ctx, fam, b_off, e, d))
        mu_diff = 0.0
        for i in range(len(case.y)):
            sw, ms = mu(jnp.asarray(modes_off[i]), case.y[i])
            mu_diff = max(mu_diff, float(jnp.max(jnp.abs(sw - ms)) / jnp.max(jnp.abs(sw))))
        # 2./3. Algorithm 1 at the estimates, all subjects
        modes = case.modes(b_est, fit[f"{fam}_modes"], tol=1e-12)
        alg = jax.jit(lambda e, d: algorithm1(ctx, fam, b_est, e, d))
        con, tot = 0.0, jnp.zeros((9, 9))
        for i in range(len(case.y)):
            Bt, ref, Hb = alg(jnp.asarray(modes[i]), case.y[i])
            con = max(con, float(jnp.max(jnp.abs(Bt - ref)) / jnp.max(jnp.abs(ref))))
            tot = tot + Hb
        direct = m.batch(lambda c, bb, e, d: m.subject_info_direct(c, fam, bb, e, d), ctx)(
            b_est, jnp.asarray(modes), case.y)
        info = float(jnp.max(jnp.abs(tot - direct)) / jnp.max(jnp.abs(direct)))
        res[fam] = {"muscore_vs_sweep_max_scaled": mu_diff,
                    "max_scaled_difference": con,
                    "algorithm1_information_vs_direct_max_scaled": info,
                    "subjects": len(case.y)}
        print(fam, res[fam], flush=True)
    (root / "shortcuts-results" / "sensitivity_adjoint_check.json").write_text(json.dumps(res, indent=2))


if __name__ == "__main__":
    main()
```
