## Supplementary material for "Efficient adjoint contraction of higher-order sensitivities for the Laplacian population likelihood family": Online Resource 1: figure_scaling.py

```
"""Fig. 3: numbers of sensitivity equations per state variable against q (p = 2, n_sigma = 1).
Minimal style: left/bottom axes, light reference grid, muted colours, direct labels at the line ends.
Counts are the formulas (23)-(27) of the manuscript.

Run: uv run --no-project --with matplotlib python analysis/figure_scaling.py figures
"""
import sys
from math import comb
from pathlib import Path

import matplotlib.pyplot as plt
plt.rcParams["pdf.fonttype"] = 42  # TrueType fonts in the PDF, not Type 3
import numpy as np
from matplotlib.ticker import FixedLocator, NullFormatter

OUT = Path(sys.argv[1] if len(sys.argv) > 1 else ".")
OUT.mkdir(parents=True, exist_ok=True)
QS = np.arange(1, 13)
P = 2


def cnt(kind, r, q):
    if kind == "grad":
        return dict(D=comb(q + r + 1, r + 1) + (q + P) * comb(q + r, r),
                    F=comb(q + r + 1, r + 1) + P * comb(q + r, r),
                    A=(q + r) + (q + 1) + (P > 0))
    A = comb(q + 2, 2) + (P + 1) * (q + 1) if r == 1 else comb(q + 2, 2) + P * (q + 2) + 2 * q + 3 + 1
    return dict(D=comb(q + r + 2, r + 2) + (q + P) * comb(q + r + 1, r + 1) + comb(q + P + 1, 2) * comb(q + r, r),
                F=comb(q + r + 2, r + 2) + P * comb(q + r + 1, r + 1) + comb(P + 1, 2) * comb(q + r, r),
                A=A)


LABEL = {"D": r"$\mathrm{F}_0$", "F": r"$\mathrm{F}_\mu$", "A": "Adj"}


def panel(ax, kind, r, title, style):
    Y = {k: np.array([cnt(kind, r, int(q))[k] for q in QS], float) for k in "DFA"}
    if style == "A":
        spec = {"D": dict(color="k", ls="--", lw=1.0), "F": dict(color="k", ls=":", lw=1.2),
                "A": dict(color="k", ls="-", lw=1.6)}
    else:
        spec = {"D": dict(color="#9a9a9a", ls="-", lw=1.4), "F": dict(color="#5b8db8", ls="-", lw=1.4),
                "A": dict(color="#c0392b", ls="-", lw=2.2)}
    for k in "DFA":
        ax.plot(QS, Y[k], **spec[k])
        ax.annotate(LABEL[k], (QS[-1], Y[k][-1]), xytext=(4, 0), textcoords="offset points",
                    va="center", ha="left", color=spec[k]["color"])
    ax.set_xscale("log", base=2); ax.set_yscale("log")
    ax.xaxis.set_major_locator(FixedLocator([1, 2, 4, 8, 12]))
    ax.set_xticklabels(["1", "2", "4", "8", "12"])
    ax.xaxis.set_minor_formatter(NullFormatter())
    ax.set_xlim(0.9, 12.5)
    ax.set_xlabel(r"Random effects, $q$")
    ax.set_title(title, loc="left")
    if style == "B":
        ax.spines[["top", "right"]].set_visible(False)
        ax.grid(True, which="major", color="#ececec", lw=0.6)
        ax.set_axisbelow(True)


def figure(name, style="B", sharey=False):
    """One 2 x 2 figure: rows FOCE/FOCEI (r = 1) and full Laplacian (r = 2); columns gradient, information."""
    # Computer Modern at 9 pt, the font of the manuscript text; the figure is included unscaled.
    plt.rcParams.update({"font.family": "serif", "font.serif": ["cmr10"], "mathtext.fontset": "cm",
                         "axes.formatter.use_mathtext": True, "axes.unicode_minus": False, "font.size": 9, "axes.titlesize": 9})
    fig, axes = plt.subplots(2, 2, figsize=(5.65, 5.0))
    panel(axes[0, 0], "grad", 1, "(a) FOCE/FOCEI, gradient", style)
    panel(axes[0, 1], "info", 1, "(b) FOCE/FOCEI, observed information", style)
    panel(axes[1, 0], "grad", 2, "(c) Full Laplacian, gradient", style)
    panel(axes[1, 1], "info", 2, "(d) Full Laplacian, observed information", style)
    if sharey:  # one y range for all four panels
        lo = min(a.get_ylim()[0] for a in axes.flat); hi = max(a.get_ylim()[1] for a in axes.flat)
        for a in axes.flat:
            a.set_ylim(lo, hi)
    for ax in axes[:, 0]:
        ax.set_ylabel("Equations per state variable")
    for ax in axes[0, :]:
        ax.set_xlabel("")
    fig.tight_layout(w_pad=2.5, h_pad=1.2)
    for ext in ("pdf", "png"):
        fig.savefig(OUT / f"{name}.{ext}", dpi=300, bbox_inches="tight")
    plt.close(fig)


figure("fig_scaling", sharey="--sharey" in sys.argv)
print("written to", OUT.resolve())
```
