## Supplementary material for "Efficient adjoint contraction of higher-order sensitivities for the Laplacian population likelihood family": Online Resource 1: counts.md

| case | quantity | forward F_mu | previous adjoint (second-order route) | published (first-order) | published, adjoint trajectories not stored |
|---|---|---|---|---|---|
| q=3,P=2 | FOCEI grad | 18 | 14 | 9 | 13 |
| q=3,P=2 | FOCEI info | 52 | 22 | 22 | 22 |
| q=3,P=2 | Laplace grad | 40 | 30 | 10 | 15 |
| q=3,P=2 | Laplace info | 105 | 50 | 30 | 30 |
| q=3,P=12 | FOCEI grad | 58 | 14 | 9 | 13 |
| q=3,P=12 | FOCEI info | 452 | 62 | 62 | 62 |
| q=3,P=12 | Laplace grad | 140 | 30 | 10 | 15 |
| q=3,P=12 | Laplace info | 1055 | 150 | 80 | 80 |
| q=4,P=11 (n_x=5: x5) | FOCEI grad | 350 | 100 | 55 | 80 |
| q=4,P=11 (n_x=5: x5) | FOCEI info | 2650 | 375 | 375 | 375 |
| q=4,P=11 (n_x=5: x5) | Laplace grad | 1000 | 250 | 60 | 90 |
| q=4,P=11 (n_x=5: x5) | Laplace info | 7225 | 1075 | 465 | 465 |
| q=6,P=5 | FOCEI grad | 63 | 35 | 15 | 22 |
| q=6,P=5 | FOCEI info | 329 | 70 | 70 | 70 |
| q=6,P=5 | Laplace grad | 224 | 112 | 16 | 24 |
| q=6,P=5 | Laplace info | 1050 | 252 | 84 | 84 |
