## Supplementary material for "Efficient adjoint contraction of higher-order sensitivities for the Laplacian population likelihood family": Online Resource 1: counts.py

```
"""Counts of sensitivity state blocks. `previous` counts, for comparison, an adjoint
route that integrates the full order-r random-effect system forward; `lean` enumerates the
construction of the manuscript, and `published` is the formula printed in the manuscript
(Eqs. 24, 26 and 27, checked equal to `lean`).

Counts of sensitivity state blocks (per state variable unless stated), formulas
against brute-force enumeration, crossovers, and structural-sparsity counts.

Pure Python:  python analysis/first_order/counts.py   (writes counts.json and counts.md)
"""
import itertools
import json
from math import comb
from pathlib import Path

HERE = Path(__file__).resolve().parent


# ------------------------------------------------------------------ formulas
def previous(kind, r, q, P):
    """Earlier counts: F0 ('D'), F_mu ('F') and, as 'A', the construction stopped after the sweep (costsweep)."""
    c = comb
    if kind == "grad":
        return {"D": c(q + r + 1, r + 1) + (q + P) * c(q + r, r),
                "F": c(q + r + 1, r + 1) + P * c(q + r, r),
                "A": c(q + r + 1, r + 1) + (P > 0) * c(q + r, r)}
    return {"D": c(q + r + 2, r + 2) + (q + P) * c(q + r + 1, r + 1) + c(q + P + 1, 2) * c(q + r, r),
            "F": c(q + r + 2, r + 2) + P * c(q + r + 1, r + 1) + c(P + 1, 2) * c(q + r, r),
            "A": c(q + r + 1, r + 1) + P * c(q + r, r) + c(q + r, r)}


def lean(kind, r, q, P, n_sig=0, store_adjoints=True):
    """Constructions of the memo (first-order random-effect sensitivities only for the
    gradient; reduced program (x, S, nu_c) for the Laplacian information)."""
    p1 = int(P > 0)
    if kind == "grad" and r == 1:            # x,S | nu_c, nu_1..q | nu_x
        if store_adjoints or not p1:
            return 2 * q + 2 + p1
        return 3 * q + 4                     # pass 2 re-integrates nu_c, nu_1..q next to nu_x
    if kind == "grad" and r == 2:            # x,S | nu_c | sigma | nu_S,1..q | nu_x
        if store_adjoints:
            return 2 * q + 3 + p1
        return 3 * q + 6 if p1 else 2 * q + 4   # nu_c (and nu_S) re-integrated in later passes
    if kind == "info" and r == 1:            # unchanged
        return comb(q + 2, 2) + (P + 1) * (q + 1)
    return comb(q + 2, 2) + P * (q + 2) + 2 * q + 3 + n_sig


# ------------------------------------------------------------------ brute force

def published(kind, r, q, P, n_sig=1):
    """Adjoint-route counts as printed in the manuscript (Eqs. 24, 26 and 27)
    and in its setup chunk cnt(); n_sig enters the full Laplacian information only."""
    if kind == "grad":
        return (q + r) + (q + 1) + (P > 0)
    if r == 1:
        return comb(q + 2, 2) + (P + 1) * (q + 1)
    return comb(q + 2, 2) + P * (q + 2) + 2 * q + 3 + n_sig

def enum_forward(q, P, order, max_free):
    """Distinct multi-indices of order <= `order` over q eta- and P theta-directions with
    at most `max_free` theta positions (including the empty index: the state itself)."""
    n = 0
    for k in range(order + 1):
        for a in itertools.combinations_with_replacement(range(q + P), k):
            if sum(i >= q for i in a) <= max_free:
                n += 1
    return n


def blocks_lean(kind, r, q, P, n_sig=0):
    eta, th = range(q), range(P)
    if kind == "grad" and r == 1:
        B = ["x"] + [f"S{k}" for k in eta] + ["nu_c"] + [f"nu{l}" for l in eta]
        return B + (["nu_x"] if P else [])
    if kind == "grad" and r == 2:
        B = ["x"] + [f"S{k}" for k in eta] + ["nu_c", "sigma"] + [f"nuS{l}" for l in eta]
        return B + (["nu_x"] if P else [])
    if kind == "info" and r == 1:
        B = ["x"] + [f"S{k}" for k in eta] + [f"S{k}{l}" for k in eta for l in eta if k <= l]
        B += [f"x_t{m}" for m in th] + [f"S{k}_t{m}" for m in th for k in eta]
        return B + ["nu_x"] + [f"nuS{k}" for k in eta]
    B = ["x"] + [f"S{k}" for k in eta] + ["nu_c"]
    B += [f"S{k}{l}" for k in eta for l in eta if k <= l] + [f"dnu_c/eta{k}" for k in eta]
    B += [f"x_t{m}" for m in th] + [f"S{k}_t{m}" for m in th for k in eta] + [f"dnu_c/t{m}" for m in th]
    B += [f"dnu_c/sig{s}" for s in range(n_sig)]
    return B + ["mu_x", "sigma"] + [f"muS{k}" for k in eta]


def check_formulas():
    n = 0
    for q in range(1, 7):
        for P in range(0, 9):
            for r in (1, 2):
                ms = previous("grad", r, q, P)

                # the published formulas equal the enumerated first-order construction
                for ns in (0, 1, 2):
                    assert lean("grad", r, q, P) == published("grad", r, q, P), (r, q, P)
                    assert lean("info", r, q, P, ns) == published("info", r, q, P, ns if r == 2 else 0), (r, q, P, ns)
                assert ms["F"] == enum_forward(q, P, r + 1, 1)
                # F_mu gradient: eta-only up to r+1, plus one theta with <= r eta
                assert enum_forward(q, P, r + 1, 1) == comb(q + r + 1, r + 1) + P * comb(q + r, r)
                # direct information: at most two theta positions, order <= r+2
                assert enum_forward(q, P, r + 2, 2) == previous("info", r, q, P)["F"]
                # F0 (no mu-referencing): q + P structural directions next to q eta-directions
                assert previous("grad", r, q, P)["D"] == comb(q + r + 1, r + 1) + (q + P) * comb(q + r, r)
                for kind in ("grad", "info"):
                    for ns in (0, 1, 2):
                        assert len(blocks_lean(kind, r, q, P, ns)) == lean(kind, r, q, P, ns if (
                            kind == "info" and r == 2) else 0), (kind, r, q, P)
                        assert len(set(blocks_lean(kind, r, q, P, ns))) == len(blocks_lean(kind, r, q, P, ns))
                n += 1
    return n


# ------------------------------------------------------------------ sparsity
def analyse(model):
    S = model["states"]; n = len(S)
    idx = {s: i for i, s in enumerate(S)}
    reach = [[i == j for j in range(n)] for i in range(n)]            # reach[i][j]: i ~> j
    for a, b in model["edges"]:
        reach[idx[a]][idx[b]] = True
    for k in range(n):
        for i in range(n):
            for j in range(n):
                reach[i][j] = reach[i][j] or (reach[i][k] and reach[k][j])
    outs = [idx[s] for s in model["outputs"]]
    live = [any(reach[i][o] for o in outs) for i in range(n)]
    R = [{p for p, st in model["direct"].items() if any(reach[idx[s]][i] for s in st)} for i in range(n)]
    # parameters on which the adjoint of state i depends: everything reaching a live descendant
    D = [set().union(*[R[k] for k in range(n) if reach[i][k] and live[k]]) if live[i] else set()
         for i in range(n)]
    eta, th = set(model["eta"]), set(model["theta"])
    qi = [len(R[i] & eta) for i in range(n)]
    Pi = [len(R[i] & th) for i in range(n)]
    q, P = len(eta), len(th)
    L = [i for i in range(n) if live[i]]
    c = comb
    res = {"q_i": dict(zip(S, qi)), "P_i": dict(zip(S, Pi)), "live": dict(zip(S, live)), "n_x": n, "q": q, "P": P}
    dense, sparse = {}, {}
    for fam, r in (("focei", 1), ("laplace", 2)):
        dense[f"{fam}_grad_previous"] = n * previous("grad", r, q, P)["A"]
        sparse[f"{fam}_grad_previous"] = sum(c(qi[i] + r + 1, r + 1) for i in L) + (P > 0) * sum(
            c(qi[i] + r, r) for i in L)
        dense[f"{fam}_info_previous"] = n * previous("info", r, q, P)["A"]
        sparse[f"{fam}_info_previous"] = sum(c(qi[i] + r + 1, r + 1) + (Pi[i] + 1) * c(qi[i] + r, r) for i in L)
        dense[f"{fam}_info_forward_Fmu"] = n * previous("info", r, q, P)["F"]
        sparse[f"{fam}_info_forward_Fmu"] = sum(
            c(qi[i] + r + 2, r + 2) + Pi[i] * c(qi[i] + r + 1, r + 1) + c(Pi[i] + 1, 2) * c(qi[i] + r, r) for i in L)
    nsig_states = sum(1 for i in L if qi[i] >= 1)
    dense["focei_grad_lean"] = n * lean("grad", 1, q, P)
    sparse["focei_grad_lean"] = sum(1 + qi[i] for i in L) + len(L) + sum(qi[i] for i in L) + (P > 0) * len(L)
    dense["laplace_grad_lean"] = n * lean("grad", 2, q, P)
    sparse["laplace_grad_lean"] = (sum(1 + qi[i] for i in L) + len(L) + nsig_states
                                   + sum(qi[i] for i in L) + (P > 0) * len(L))
    ns = model.get("n_sig", 1)
    dense["laplace_info_lean"] = n * lean("info", 2, q, P, ns)
    sparse["laplace_info_lean"] = (
        sum(1 + qi[i] for i in L) + len(L)
        + sum(qi[i] * (qi[i] + 1) // 2 for i in L) + sum(len(D[i] & eta) for i in L)
        + sum((1 + qi[i]) * Pi[i] for i in L) + sum(len(D[i] & th) for i in L)
        + ns * len(L) + nsig_states + sum(qi[i] for i in L) + len(L))
    res["dense"], res["sparse"] = dense, sparse
    res["ratio"] = {k: round(sparse[k] / dense[k], 3) for k in dense}
    return res


TWOCMT = dict(
    states=["depot", "central", "periph"],
    edges=[("depot", "central"), ("central", "periph"), ("periph", "central")],
    direct={"KA": ["depot", "central"], "CL": ["central"], "VC": ["central", "periph"],
            "Q": ["central", "periph"], "VP": ["central", "periph"]},
    eta=["CL", "VC", "KA"], theta=["Q", "VP"], outputs=["central"])

# two-compartment oral PK -> effect compartment -> indirect response (inhibition of kin)
PKPD = dict(
    states=["depot", "central", "periph", "effect", "response"],
    edges=[("depot", "central"), ("central", "periph"), ("periph", "central"),
           ("central", "effect"), ("effect", "response")],
    direct={"KA": ["depot", "central"], "CL": ["central"], "VC": ["central", "periph", "effect"],
            "Q": ["central", "periph"], "VP": ["central", "periph"], "KE0": ["effect"],
            "R0": ["response"], "KOUT": ["response"], "IC50": ["response"], "IMAX": ["response"]},
    eta=["CL", "VC", "KA", "R0", "IC50"], theta=["Q", "VP", "KE0", "KOUT", "IMAX"],
    outputs=["central", "response"], n_sig=2)

# three transit compartments -> depot -> two-compartment PK, parent -> metabolite (observed)
TRANSIT = dict(
    states=["tr1", "tr2", "tr3", "depot", "central", "periph", "metab"],
    edges=[("tr1", "tr2"), ("tr2", "tr3"), ("tr3", "depot"), ("depot", "central"),
           ("central", "periph"), ("periph", "central"), ("central", "metab")],
    direct={"KTR": ["tr1", "tr2", "tr3", "depot"], "KA": ["depot", "central"], "CL": ["central"],
            "VC": ["central", "periph", "metab"], "Q": ["central", "periph"], "VP": ["central", "periph"],
            "FM": ["metab"], "CLM": ["metab"], "VM": ["metab"]},
    eta=["CL", "VC", "KA", "KTR", "CLM"], theta=["Q", "VP", "FM", "VM"],
    outputs=["central", "metab"], n_sig=2)


def main():
    n_checked = check_formulas()
    cases = [("q=3,P=2", 3, 2, 1), ("q=3,P=12", 3, 12, 1), ("q=4,P=11 (n_x=5: x5)", 4, 11, 5), ("q=6,P=5", 6, 5, 1)]
    out = {"formula_enumeration_cases_checked": n_checked, "cases": {}}
    lines = ["| case | quantity | forward F_mu | previous adjoint (second-order route) | published (first-order) | published, adjoint trajectories not stored |",
             "|---|---|---|---|---|---|"]
    for name, q, P, nx in cases:
        row = {}
        for fam, r in (("FOCEI", 1), ("Laplace", 2)):
            for kind in ("grad", "info"):
                ms = previous(kind, r, q, P)
                new = lean(kind, r, q, P, 1 if (kind == "info" and r == 2) else 0)
                ns = lean(kind, r, q, P, store_adjoints=False) if kind == "grad" else new
                row[f"{fam}_{kind}"] = {"F_mu": nx * ms["F"], "previous": nx * ms["A"], "memo": nx * new,
                                        "memo_no_adjoint_storage": nx * ns}
                lines.append(f"| {name} | {fam} {kind} | {nx * ms['F']} | {nx * ms['A']} | {nx * new} | {nx * ns} |")
        out["cases"][name] = row
    # crossovers: smallest q from which the lean gradient needs fewer blocks than the previous second-order construction
    cross = {}
    for fam, r in (("focei", 1), ("laplace", 2)):
        for P in (0, 1):
            tab = [(q, lean("grad", r, q, P), previous("grad", r, q, P)["A"]) for q in range(1, 11)]
            cross[f"{fam}_P{'>0' if P else '=0'}"] = {
                "table_q_lean_previous": tab, "first_q_strictly_fewer": next(q for q, a, b in tab if a < b)}
    out["crossover_gradient"] = cross
    out["laplace_info_table_q_P"] = {f"q={q},P={P}": [lean("info", 2, q, P, 1), previous("info", 2, q, P)["A"]]
                                     for q in (1, 2, 3, 4, 6, 8) for P in (0, 2, 5, 12)}
    out["sparsity"] = {"twocmt_oral": analyse(TWOCMT), "pk_effect_indirect_response": analyse(PKPD),
                       "transit_parent_metabolite": analyse(TRANSIT)}
    (HERE / "counts.json").write_text(json.dumps(out, indent=2))
    (HERE / "counts.md").write_text("\n".join(lines) + "\n")
    print("\n".join(lines))
    print(json.dumps(out["crossover_gradient"], indent=None))
    print(json.dumps(out["laplace_info_table_q_P"]))
    for k, v in out["sparsity"].items():
        print(k, json.dumps({kk: v[kk] for kk in ("q_i", "P_i")}))
        for kk in v["dense"]:
            print(f"   {kk:28s} dense {v['dense'][kk]:5d}  sparse {v['sparse'][kk]:5d}  ratio {v['ratio'][kk]}")


if __name__ == "__main__":
    main()
```
