## Supplementary material for "Efficient adjoint contraction of higher-order sensitivities for the Laplacian population likelihood family": Online Resource 1: event_times.py

```
"""Parameter-dependent event times (Appendix 7), on a one-compartment model with first-order absorption, nonlinear
elimination, a lag time and an estimated infusion duration. Residual variance depends on the prediction.

Adjoint route: the equations of the manuscript on a fixed time grid, with the jump map
    K~ = flow_{f+}(tau -> tau0) o K o flow_{f-}(tau0 -> tau),   tau0 = tau at the point of evaluation, held fixed.
Reference: derivatives of a separate solution whose segment ends move with the parameters (automatic differentiation,
and for the observed information central differences of its FOCEI gradient with the mode computed again).
The differences are the discretization error: they fall by a factor of about 16 when the step is halved.

Run from the folder that contains analysis/:
    uv run --no-project --with jax python analysis/first_order/event_times.py 50 analysis/shortcuts-results/event_times.json
"""
import sys, json, time
import jax, jax.numpy as jnp, numpy as np
from jax import lax
jax.config.update("jax_enable_x64", True)
NS = int(sys.argv[1]) if len(sys.argv) > 1 else 50
OUT = sys.argv[2] if len(sys.argv) > 2 else None
q, p, nd, n = 3, 3, 6, 2           # a = (eta_Vm, eta_ka, eta_lag, log Km, log D, log tlag)
OM = jnp.array([0.2, 0.3, 0.15]); SIG = 0.15
OBS = jnp.array([0.4, 1.5, 3.0, 5.0, 6.5, 9.0, 12.0]); T2 = 5.5; AMT, AMT2 = 4.0, 3.0
TH0 = jnp.log(jnp.array([1.4, 1.8, 0.8]))
I = jnp.eye(nd)

def par(a): return dict(Vm=1.1*jnp.exp(a[0]), ka=0.9*jnp.exp(a[1]), tl=jnp.exp(a[5]+a[2]), Km=jnp.exp(a[3]), D=jnp.exp(a[4]))
def f(x, a, on):
    P = par(a)
    return jnp.array([-P['ka']*x[0], P['ka']*x[0] - P['Vm']*x[1]/(P['Km']+x[1]) + on*AMT2/P['D']])
def rk4(x, a, on, h):
    k1 = f(x, a, on); k2 = f(x+h/2*k1, a, on); k3 = f(x+h/2*k2, a, on); k4 = f(x+h*k3, a, on)
    return x + h/6*(k1+2*k2+2*k3+k4)
def x0(a): return jnp.array([0.0, 1.0*jnp.exp(0.3*a[0])])
def Rv(y): return SIG**2*(1.0 + 0.4*y)**2                  # residual variance depends on the prediction
def ell(y, d): return -0.5*(d-y)**2/Rv(y) - 0.5*jnp.log(Rv(y))
def vfo(y): return 1/Rv(y) + 0.5*(jax.grad(Rv)(y)/Rv(y))**2   # expected curvature (FOCEI)
def K1(x, a): return x + jnp.array([AMT*jnp.exp(0.2*a[1]), 0.0])      # bolus, size depends on a
def Kid(x, a): return x
def h_(x, a): return jnp.log(0.5 + x[1]*jnp.exp(0.1*a[0]))

# knots in order: obs .4 | lag ~.8 | 1.5 3 5 | start 5.5 | 6.5 | end 5.5+D ~7.3 | 9 12
KN = [('o', 0), ('e', 'lag'), ('o', 1), ('o', 2), ('o', 3), ('e', 'on'), ('o', 4), ('e', 'off'), ('o', 5), ('o', 6)]
def tknot(k, a):
    if k[0] == 'o': return OBS[k[1]]
    return {'lag': par(a)['tl'], 'on': jnp.array(T2), 'off': T2 + par(a)['D']}[k[1]]

def solve_ref(a):
    """segment ends move with a"""
    x, t, on, ys = x0(a), 0.0, 0.0, []
    for k in KN:
        t1 = tknot(k, a); h = (t1-t)/NS
        x = lax.scan(lambda x, _: (rk4(x, a, on, h), None), x, None, length=NS)[0]
        if k[0] == 'o': ys.append(h_(x, a))
        elif k[1] == 'lag': x = K1(x, a)
        elif k[1] == 'on': on = 1.0
        else: on = 0.0
        t = t1
    return jnp.stack(ys)

def build(a0):
    """fixed grid at a0: ('flow', F) applied NS times, ('map', K~), ('obs', j)"""
    S, t, on = [], 0.0, 0.0
    for k in KN:
        t1 = float(tknot(k, a0)); h = (t1-t)/NS
        S.append(('flow', lambda x, a, on=on, h=h: rk4(x, a, on, h)))
        if k[0] == 'o': S.append(('obs', k[1]))
        else:
            b, af, K = {'lag': (0., 0., K1), 'on': (0., 1., Kid), 'off': (1., 0., Kid)}[k[1]]
            def Kt(x, a, k=k, t1=t1, b=b, af=af, K=K):
                d = tknot(k, a) - t1                       # zero at a0, derivatives of tau
                return rk4(K(rk4(x, a, b, d), a), a, af, -d)
            S.append(('map', Kt)); on = af
            if k[1] == 'lag':
                KtLag = (Kt, b, af, K, k)
        t = t1
    return S, KtLag

def D1(F, x, a, u): return jax.jvp(F, (x, a), u)[1]
def D2(F, x, a, u, v): return jax.jvp(lambda X, A: D1(F, X, A, u), (x, a), v)[1]
def D3(F, x, a, u, v, w): return jax.jvp(lambda X, A: D2(F, X, A, u, v), (x, a), w)[1]

# ---------------- generic passes over the sequence of maps
def forward(S, F_of, z0):
    z, tape, obs = z0, [], []
    for kind, F in S:
        if kind == 'obs': obs.append(z); tape.append(None); continue
        G = F_of(F)
        if kind == 'flow': z, zs = lax.scan(lambda z, _: (G(z), z), z, None, length=NS)
        else: zs, z = jax.tree_util.tree_map(lambda v: v[None], z), G(z)
        tape.append(zs)
    return tape, obs
def backward(S, tape, step_of, mu, acc, jump, extra=None):
    """step(mu, acc, z, ex) -> (mu-, acc)   ; jump(j) added at observations"""
    out = [None]*len(S)
    for i in reversed(range(len(S))):
        kind, F = S[i]
        if kind == 'obs': mu = jax.tree_util.tree_map(jnp.add, mu, jump(F)); continue
        st = step_of(F)
        def body(c, s):
            m, ac = st(c[0], c[1], s[0], s[1]); return (m, ac), c[0]
        ex = extra[i] if extra is not None else jnp.zeros(tape[i][0].shape[0] if isinstance(tape[i], tuple) else tape[i].shape[0])
        (mu, acc), out[i] = lax.scan(body, (mu, acc), (tape[i], ex), reverse=True)
    return mu, acc, out

def adjoint_all(th, eta, d):
    a0 = jnp.concatenate([eta, th]); S, kl = build(np.asarray(a0)); a = a0
    e = I
    # x and tangents in all directions
    def Fz(F): return lambda z: (F(z[0], a), jax.vmap(lambda s, u: D1(F, z[0], a, (s, u)))(z[1], e))
    X0 = x0(a); T0 = jax.jacfwd(x0)(a).T
    tape, obs = forward(S, Fz, (X0, T0))
    xo = jnp.stack([o[0] for o in obs]); To = jnp.stack([o[1] for o in obs])
    y = jax.vmap(lambda x: h_(x, a))(xo)
    yd = jax.vmap(lambda x, T: jax.vmap(lambda s, u: D1(h_, x, a, (s, u)))(T, e))(xo, To)      # (m, nd)
    hx = jax.vmap(lambda x: jax.grad(h_)(x, a))(xo)
    c, c1, c2 = (jax.vmap(g_)(y, d) for g_ in (jax.grad(ell), jax.grad(jax.grad(ell)), jax.grad(jax.grad(jax.grad(ell)))))
    # mu[c] and C over all pairs (A12 with K~)
    def st_mu(F):
        def st(mu, ac, z, _):
            x, T = z
            C = jax.vmap(lambda s, u: jax.vmap(lambda s2, u2: mu @ D2(F, x, a, (s, u), (s2, u2)))(T, e))(T, e)
            g = jax.vjp(lambda X, A: F(X, A), x, a)[1](mu)
            return g[0], (ac[0]+C, ac[1]+g[1])
        return st
    mu0, (C, gq), MU = backward(S, tape, st_mu, jnp.zeros(n), (jnp.zeros((nd, nd)), jnp.zeros(nd)), lambda j: c[j]*hx[j])
    hh = jax.vmap(lambda x, T: jax.vmap(lambda s, u: jax.vmap(lambda s2, u2: D2(h_, x, a, (s, u), (s2, u2)))(T, e))(T, e))(xo, To)
    X0aa = jax.jacfwd(jax.jacfwd(x0))(a)
    C = C + jnp.einsum('j,jkl->kl', c, hh) + jnp.einsum('i,ikl->kl', mu0, X0aa)
    L2 = C + jnp.einsum('j,jk,jl->kl', c1, yd, yd)                                   # d2 l / da db
    Omi = jnp.diag(1/OM)
    l1 = yd.T @ c - jnp.concatenate([eta/OM, jnp.zeros(p)])
    # gradient by the sweep (20)-type: initial value + quadrature with nu' dK/da
    l1_sweep = gq + jax.vjp(x0, a)[1](mu0)[0] + jnp.einsum('j,jk->k', c, jax.vmap(lambda x: jax.grad(h_, 1)(x, a))(xo)) - jnp.concatenate([eta/OM, jnp.zeros(p)])
    H = L2[:q, :q] - Omi; W = -0.5*jnp.linalg.inv(H)
    # ---- full Laplacian: sigma forward, rho backward
    eq = e[:q]
    def sumW(F, x, Tq): return jnp.einsum('kl,kli->i', W, jax.vmap(lambda s, u: jax.vmap(lambda s2, u2: jnp.atleast_1d(D2(F, x, a, (s, u), (s2, u2))))(Tq, eq))(Tq, eq))
    za = jnp.zeros(nd)
    def Fs(F): return lambda z: (F(z[0], a), jax.vmap(lambda s, u: D1(F, z[0], a, (s, u)))(z[1], e), D1(F, z[0], a, (z[2], za)) + sumW(F, z[0], z[1][:q]))
    tape3, obs3 = forward(S, Fs, (X0, T0, jnp.einsum('kl,ikl->i', W, X0aa[:, :q, :q])))
    so = jnp.stack([o[2] for o in obs3])
    kap = jax.vmap(lambda x, s, T: D1(h_, x, a, (s, za)) + sumW(h_, x, T[:q])[0])(xo, so, To)
    PA = 2*c1[:, None]*(yd[:, :q] @ W)                                               # seeds on a_l
    def Kx_mu(F, x, T, mu):                                                           # sum_a W_la K_{x,a}' mu
        g = jax.vmap(lambda s, u: jax.jvp(lambda X, A: jax.vjp(lambda Z: F(Z, A), X)[1](mu)[0], (x, a), (s, u))[1])(T[:q], eq)
        return W @ g
    def st_rho(F):
        def st(rho, ac, z, mu):
            x, T, s = z
            quad = jax.vmap(lambda Tk, ek: jnp.sum(jax.vmap(lambda r_, sl, ul: r_ @ D2(F, x, a, (sl, ul), (Tk, ek)))(rho, T[:q], eq))
                + mu @ (D2(F, x, a, (s, za), (Tk, ek)) + jnp.einsum('kl,kli->i', W, jax.vmap(lambda s1, u1: jax.vmap(lambda s2, u2: D3(F, x, a, (s1, u1), (s2, u2), (Tk, ek)))(T[:q], eq))(T[:q], eq))))(T, e)
            rn = jax.vmap(lambda r_: jax.vjp(lambda Z: F(Z, a), x)[1](r_)[0])(rho) + 2*Kx_mu(F, x, T, mu)
            return rn, ac + quad
        return st
    def jr(j):
        return PA[j][:, None]*hx[j][None] + 2*Kx_mu(lambda X, A: jnp.atleast_1d(h_(X, A)), xo[j], To[j], jnp.array([c[j]]))
    rho0, Q, _ = backward(S, tape3, st_rho, jnp.zeros((q, n)), jnp.zeros(nd), jr, MU)
    Pyb = c1*kap + c2*jnp.einsum('jk,kl,jl->j', yd[:, :q], W, yd[:, :q])
    def g(j):
        x, T = xo[j], To[j]
        return Pyb[j]*yd[j] + PA[j] @ hh[j][:q] + c[j]*jax.vmap(lambda Tk, ek: D2(h_, x, a, (so[j], za), (Tk, ek)) + jnp.einsum('kl,kl->', W, jax.vmap(lambda s1, u1: jax.vmap(lambda s2, u2: D3(h_, x, a, (s1, u1), (s2, u2), (Tk, ek)))(T[:q], eq))(T[:q], eq)))(T, e)
    X0aaa = jax.jacfwd(jax.jacfwd(jax.jacfwd(x0)))(a)
    dpi = Q + sum(g(j) for j in range(len(OBS))) + jnp.einsum('li,ilk->k', rho0, X0aa[:, :q, :]) + jnp.einsum('i,kl,iklm->m', mu0, W, X0aaa[:, :q, :q, :])
    lam = jnp.linalg.solve(-H, dpi[:q])
    grad = l1[q:] + dpi[q:] + L2[q:, :q] @ lam
    # ---- first-derivative formula of K~ for the lag
    Kt, b, af, K, k = kl
    xk = jnp.array([0.7, 1.2]); tau_a = jax.grad(lambda A: tknot(k, A))(a)
    form = jax.jacfwd(K, 1)(xk, a) + jnp.outer(jax.jacfwd(K, 0)(xk, a) @ f(xk, a, b) - f(K(xk, a), a, af), tau_a)
    ek = float(jnp.max(jnp.abs(jax.jacfwd(Kt, 1)(xk, a) - form)))
    # ---- pair contraction over z1 = (x, S) as in the observed information (A12 on z1)
    def Z(F):
        def G(z, A): return jnp.concatenate([F(z[:n], A), jax.vmap(lambda s, u: D1(F, z[:n], A, (s, u)))(z[n:].reshape(q, n), eq).ravel()])
        return G
    def hz(z, A, j, sy, sa): return sy[j]*h_(z[:n], A) + sa[j] @ jax.vmap(lambda s, u: D1(h_, z[:n], A, (s, u)))(z[n:].reshape(q, n), eq)
    z0f = lambda A: jnp.concatenate([x0(A), jax.jacfwd(x0)(A)[:, :q].T.ravel()])
    def Fzz(F): return lambda z: (Z(F)(z[0], a), jax.vmap(lambda s, u: D1(Z(F), z[0], a, (s, u)))(z[1], e))
    tz, oz = forward(S, Fzz, (z0f(a), jax.jacfwd(z0f)(a).T))
    def st_z(F):
        G = Z(F)
        def st(m, ac, z, _):
            x, T = z
            return jax.vjp(lambda X: G(X, a), x)[1](m)[0], ac + jax.vmap(lambda s, u: jax.vmap(lambda s2, u2: m @ D2(G, x, a, (s, u), (s2, u2)))(T, e))(T, e)
        return st
    Jy = jnp.stack([jax.vmap(lambda t, u: D1(lambda X, A: h_(X[:n], A), zj, a, (t, u)))(Tj, e) for zj, Tj in oz])          # (m, nd)
    ha = lambda X, A: jax.vmap(lambda s, u: D1(h_, X[:n], A, (s, u)))(X[n:].reshape(q, n), eq)
    Ja = jnp.stack([jax.vmap(lambda t, u: D1(ha, zj, a, (t, u)))(Tj, e).T for zj, Tj in oz])                                # (m, q, nd)
    def sweep(sy, sa):
        """seeded sweep over z1 = (x, S): first derivatives in all directions, and the pair contraction (A-second order)"""
        def st_z(F):
            G = Z(F)
            def st(m, ac, z, _):
                x, T = z; g = jax.vjp(G, x, a)[1](m)
                return g[0], (ac[0] + g[1], ac[1] + jax.vmap(lambda s, u: jax.vmap(lambda s2, u2: m @ D2(G, x, a, (s, u), (s2, u2)))(T, e))(T, e))
            return st
        m0, (g1, C2), _ = backward(S, tz, st_z, jnp.zeros(n*(1+q)), (jnp.zeros(nd), jnp.zeros((nd, nd))), lambda j: jax.grad(hz)(oz[j][0], a, j, sy, sa))
        g1 = g1 + m0 @ jax.jacfwd(z0f)(a); C2 = C2 + jnp.einsum('i,ikl->kl', m0, jax.jacfwd(jax.jacfwd(z0f))(a))
        for j, (zj, Tj) in enumerate(oz):
            g1 = g1 + jax.grad(hz, 1)(zj, a, j, sy, sa)
            C2 = C2 + jax.vmap(lambda s, u: jax.vmap(lambda s2, u2: D2(lambda X, A: hz(X, A, j, sy, sa), zj, a, (s, u), (s2, u2)))(Tj, e))(Tj, e)
        return g1, C2
    # ---- FOCEI: gradient by one sweep and observed information by Eq. (22)
    aa = yd[:, :q]
    def pit(Y, A): return -0.5*jnp.linalg.slogdet(jnp.einsum('j,jk,jl->kl', jax.vmap(vfo)(Y), A, A) + Omi)[1]
    def lJ(Y, et): return jnp.sum(jax.vmap(ell)(Y, d)) - 0.5*jnp.sum(et**2/OM)
    def gJ(Y, A, et): return A.T @ jax.vmap(jax.grad(ell))(Y, d) - et/OM                # dl/deta as a function of (y, a)
    def Lam(Y, A, et, lm): return lJ(Y, et) + pit(Y, A) - lm @ gJ(Y, A, et)
    py, pa = jax.grad(pit, (0, 1))(y, aa)
    lamF = jnp.linalg.solve(H, sweep(py, pa)[0][:q])
    by, ba, be = jax.grad(Lam, (0, 1, 2))(y, aa, eta, lamF)
    g1, C2 = sweep(by, ba)
    gF = g1 + jnp.concatenate([be, jnp.zeros(p)])                                       # vanishes along eta at the mode
    vec = lambda t: Lam(y + Jy @ t, aa + jnp.einsum('jlk,k->jl', Ja, t), eta + t[:q], lamF)
    N2 = jax.hessian(vec)(jnp.zeros(nd)) + C2
    dEta = -jnp.linalg.solve(H, L2[:q, q:]); B = jnp.concatenate([dEta, jnp.eye(p)])
    L2p = L2 - jnp.diag(jnp.concatenate([1/OM, jnp.zeros(p)]))
    # the fixed-time program itself, for the observed information of the full Laplacian method (fourth derivatives)
    def fixed(A):
        z, ys = x0(A), []
        for kind, F in S:
            if kind == 'obs': ys.append(h_(z, A))
            elif kind == 'flow': z = lax.scan(lambda z, _: (F(z, A), None), z, None, length=NS)[0]
            else: z = F(z, A)
        return jnp.stack(ys)
    return dict(l1_sweep=l1_sweep, L2=L2p, dpi=dpi, grad=grad, gF=gF, score=gF[:q], HF=B.T @ N2 @ B), ek, fixed

# ---------------- reference
def lref(a, d):
    return jnp.sum(jax.vmap(ell)(solve_ref(a), d)) - 0.5*jnp.sum(a[:q]**2/OM)
def piref(a, d):
    return -0.5*jnp.linalg.slogdet(-jax.hessian(lref)(a, d)[:q, :q])[1]
lg, lh = jax.jit(jax.grad(lref)), jax.jit(jax.hessian(lref))
def rel(u, v): return float(jnp.max(jnp.abs(u-v))/jnp.max(jnp.abs(v)))
a_true = jnp.concatenate([jnp.array([0.2, -0.3, 0.15]), TH0+0.05])
d = solve_ref(a_true) + SIG*jnp.array(np.random.default_rng(3).standard_normal(len(OBS)))
eta = jnp.zeros(q)
for _ in range(60):
    a = jnp.concatenate([eta, TH0]); g, H = lg(a, d)[:q], lh(a, d)[:q, :q]
    s = jnp.linalg.solve(H, g); s = s*jnp.minimum(1., 0.3/jnp.max(jnp.abs(s))); eta = eta - s
    if jnp.max(jnp.abs(s)) < 1e-13: break
a = jnp.concatenate([eta, TH0]); print('mode', np.asarray(eta), '|score|', float(jnp.max(jnp.abs(lg(a, d)[:q]))), 'eig H', np.linalg.eigvalsh(np.asarray(lh(a, d)[:q, :q])))
A, ek, fixed = adjoint_all(TH0, eta, d)
Rl1, RL2, Rpi = lg(a, d), lh(a, d), jax.grad(piref)(a, d)
Rgrad = Rl1[q:] + Rpi[q:] + RL2[q:, :q] @ jnp.linalg.solve(-RL2[:q, :q], Rpi[:q])
def piF(a, d):
    """FOCEI penalty of the solution with moving event times"""
    Y = solve_ref(a); J_ = jax.jacfwd(solve_ref)(a)[:, :q]
    return -0.5*jnp.linalg.slogdet(jnp.einsum('j,jk,jl->kl', jax.vmap(vfo)(Y), J_, J_) + jnp.diag(1/OM))[1]
gpF = jax.jit(jax.grad(piF))
def gradF(th):
    """reference FOCEI gradient at th, with the mode computed again"""
    et = eta
    for _ in range(12):
        A_ = jnp.concatenate([et, th]); st = jnp.linalg.solve(lh(A_, d)[:q, :q], lg(A_, d)[:q]); et = et - st
        if jnp.max(jnp.abs(st)) < 1e-14: break
    A_ = jnp.concatenate([et, th]); g1, H2, gp = lg(A_, d), lh(A_, d), gpF(A_, d)
    return g1[q:] + gp[q:] + H2[q:, :q] @ jnp.linalg.solve(-H2[:q, :q], gp[:q])
RgF = gradF(TH0)
cd = lambda h: jnp.stack([(gradF(TH0+h*jnp.eye(p)[k]) - gradF(TH0-h*jnp.eye(p)[k]))/(2*h) for k in range(p)])
RHF = (4*cd(1e-3) - cd(2e-3))/3
names = dict(jump_map_first_derivative_abs=ek, data_gradient_by_sweep=rel(A['l1_sweep'][q:], Rl1[q:]),
    inner_second_derivatives=rel(A['L2'], RL2), dpi=rel(A['dpi'], Rpi), laplace_gradient=rel(A['grad'], Rgrad),
    focei_gradient=rel(A['gF'][q:], RgF), focei_information=rel(A['HF'], RHF))
print('steps per segment', NS, flush=True)
for k_, v_ in names.items(): print('  %-40s %.2e' % (k_, v_))
if OUT:
    json.dump(dict(steps_per_segment=NS, max_scaled=names), open(OUT, 'w'), indent=1)
```
