## Supplementary material for "Efficient adjoint contraction of higher-order sensitivities for the Laplacian population likelihood family": Online Resource 1: foce_population_prediction.py

```
"""FOCE (no interaction) with the residual variance at the POPULATION prediction:
gradient and observed information by the manuscript's construction, checked against JAX
AD of the same RK4 discretisation (analysis/shortcuts_twocmt.py, two-compartment oral,
h = 0.025 h, 30 subjects) and against central differences of the reconverged objective.

Objective (per subject; R_j = sigma^2 yhat0_j^2, yhat0_j = yhat_j(theta, eta = 0)):
  l_i(eta)  = sum_j -1/2 [ (d_j - y_j)^2 / R_j + log 2 pi R_j ] - 1/2 eta' Omega^-1 eta
              - 1/2 log det 2 pi Omega,
  H~_i      = - sum_j a_j a_j' / R_j - Omega^-1,          pi~_i = -1/2 log det(-H~_i / 2 pi),
  log L_F   = sum_i l_i(eta_i*) + pi~_i(eta_i*),          eta_i* the mode of l_i.
The exact inner Hessian H_i = sum_j c'_j a_j a_j' + C_i - Omega^-1 (c_j = (d_j - y_j)/R_j,
c'_j = -1/R_j, C_i = sum_j c_j A_j) defines the mode derivative and the adjoint vector.

Gradient (Algorithm 1, gradient loop), every piece explicit, discrete form of the RK4 map Phi:
  1. forward (x, S_eta) at phi = theta + eta; outputs y_j, a_j;  forward x at phi0 = theta.
  2-3. x-adjoints mu[c], mu[Pa_.l] (Pa = d pi~/d a), one backward pass with 1+q seed sets;
       pair quadratures sum_n mu_{n+1}' D2 Phi_n [T_k, T_l] (discrete Lemma A):
       C = Q[c] + sum_j c_j D2 g_j,   d pi~/d eta_k = sum_l Q[Pa_.l]_lk + sum_j Pa_jl D2 g_j[T_l, T_k].
       lambda = H^-1 (d pi~/d eta + d l/d eta).
  4. seeds ybar, abar = dLambda/d(y, a);  r_j = dLambda/d yhat0_j (the explicit
       population-prediction term of Eq. 15).
  5. mu-referenced components: [Omega^-1 (eta - lambda)]_k + (yhat0 term)_k   (Eq. 18 + explicit).
  6. non-mu-referenced structural components: reverse sweep of sum_j ybar_j y_j + abar_j . a_j
       over z = (x, S) (discrete adjoint by reverse-mode AD of the z-recursion) + (yhat0 term).
  7. yhat0 term for ALL structural directions: ONE x-adjoint nu0 at eta = 0 with seeds r_j,
       sum_j r_j d yhat0_j / d theta = sum_n nu0_{n+1}' dPhi_n/dphi + sum_j r_j dg/dphi
       (discrete Eq. 20).  sigma, Omega: explicit partials of Lambda.
Observed information (Eq. 22, lambda fixed): Hessian of Lambda(y, a, yhat0, eta, sigma, Omega)
  in u = (phi, phi0, eta, log sigma, log omega2) = T' (Hess Psi) T + seed terms, with
  T the first-order tangents (of z along phi; of yhat0 along phi0 = first-order tangents at
  eta = 0 in the q + P structural directions) and the seed terms
     sum_j (ybar, abar)_j . d2 (y, a)_j / dphi dphi   (AD through the z recursion),
     sum_j r_j d2 yhat0_j / dphi0 dphi0               (discrete Lemma A at eta = 0: one
                                                       x-adjoint nu0, pair quadratures),
  then B' (L' Hess L) B with B = [I; d eta*/d theta].
References: total derivative by the implicit function theorem with AD (round-off), central
differences of the reconverged objective (Richardson), and for the information the
second-order IFT with third derivatives of l by AD (round-off).

Run from the folder that contains analysis/:
    uv run --no-project --with jax --with scipy python analysis/first_order/foce_population_prediction.py
Writes analysis/shortcuts-results/foce_population_prediction.json.
"""
import json
import sys
import time
from pathlib import Path

HERE = Path(__file__).resolve().parent
sys.path.insert(0, str(HERE))
import reduced_common as rc  # noqa: E402  (sets XLA flags, x64)
from reduced_common import NX, N, jax, jnp, np, m  # noqa: E402

Q = m.Q
DE = jnp.arange(Q)
ALL = jnp.arange(5)
NONE = jnp.arange(0)


def unpack(b):
    return b[:5], b[5], b[6:6 + Q]


def lobs(d, y, y0, ls):
    R = jnp.exp(2 * ls) * y0 ** 2
    return -0.5 * ((d - y) ** 2 / R + jnp.log(2 * jnp.pi * R))


def l_i(y, y0, eta, d, ls, lo):
    return (jnp.sum(lobs(d, y, y0, ls)) - 0.5 * eta @ m.omega_inv(lo) @ eta
            - 0.5 * jnp.sum(lo) - 0.5 * Q * jnp.log(2 * jnp.pi))


c_fn = jax.vmap(jax.grad(lobs, 1), in_axes=(0, 0, 0, None))


def grad_eta_l(y, a, y0, eta, d, ls, lo):
    return a.T @ c_fn(d, y, y0, ls) - m.omega_inv(lo) @ eta


def Htil(a, y0, ls, lo):
    R = jnp.exp(2 * ls) * y0 ** 2
    return -jnp.einsum("j,jk,jl->kl", 1 / R, a, a) - m.omega_inv(lo)


def pit(a, y0, ls, lo):
    return m.penalty(Htil(a, y0, ls, lo))


def Lam(y, a, y0, eta, ls, lo, lam, d):
    return l_i(y, y0, eta, d, ls, lo) + pit(a, y0, ls, lo) - lam @ grad_eta_l(y, a, y0, eta, d, ls, lo)


class Foce:
    def __init__(self):
        case, fit = rc.load_case()
        self.case, self.fit = case, fit
        self.obs_idx = case.ctx.obs_idx
        self.y = case.y

    # ---------------------------------------------------------- AD building blocks
    def y_of(self, phi):
        _, _, xpost, _ = rc.forward(phi, NONE)
        return jax.vmap(lambda x: rc.gout(jnp.concatenate([x, phi])))(xpost[self.obs_idx])

    def J_of(self, phi):
        _, _, xpost, Xpost = rc.forward(phi, DE)
        y, a, _, _ = rc.outputs(xpost[self.obs_idx], Xpost[self.obs_idx], phi, DE)
        return y, a

    def F_sub(self, b, eta, d):
        s, ls, lo = unpack(b)
        phi = s.at[:Q].add(eta)
        y, a = self.J_of(phi)
        y0 = self.y_of(s)
        return l_i(y, y0, eta, d, ls, lo) + pit(a, y0, ls, lo)

    def l_sub(self, b, eta, d):
        s, ls, lo = unpack(b)
        return l_i(self.y_of(s.at[:Q].add(eta)), self.y_of(s), eta, d, ls, lo)

    # ---------------------------------------------------------- modes
    def modes(self, b, start, tol=1e-12):
        if not hasattr(self, "_newton"):
            def nt(b, e, d):
                g = jax.grad(self.l_sub, 1)(b, e, d)
                H = jax.hessian(self.l_sub, 1)(b, e, d)
                return g, H
            self._newton = jax.jit(jax.vmap(nt, in_axes=(None, 0, 0)))
        eta = jnp.asarray(start)
        for _ in range(60):
            g, H = self._newton(b, eta, self.y)
            if float(jnp.max(jnp.abs(g))) < tol:
                return eta
            eta = eta - jnp.linalg.solve(H, g[..., None])[..., 0]
        raise RuntimeError("Newton did not converge")

    # ---------------------------------------------------------- manuscript gradient
    def grad_manuscript(self, b, eta, d):
        s, ls, lo = unpack(b)
        Oi = m.omega_inv(lo)
        phi = s.at[:Q].add(eta)
        oi = self.obs_idx
        xpre, Xpre, xpost, Xpost = rc.forward(phi, DE)                       # NX (1+q)
        y, a, gw, Hg = rc.outputs(xpost[oi], Xpost[oi], phi, DE)
        To = jax.vmap(lambda X: rc.tmat(X, DE))(Xpost[oi])
        Gg = jnp.einsum("jak,jab,jbl->jkl", To, Hg, To)
        x0pre, _, x0post, _ = rc.forward(s, NONE)                            # NX at eta = 0
        y0, _, gw0, _ = rc.outputs(x0post[oi], jnp.zeros((len(oi), NX, 0)), s, NONE)
        R = jnp.exp(2 * ls) * y0 ** 2
        c, c1 = c_fn(d, y, y0, ls), -1.0 / R
        Pa = jax.grad(pit)(a, y0, ls, lo)
        seeds = jnp.concatenate([c[:, None], Pa], axis=1)
        nu = rc.xadjoint(xpre, phi, rc.scatter(seeds[:, :, None] * gw[:, None, :NX], oi))   # NX (1+q)
        PQ = rc.pair_quadratures(xpre, Xpre, phi, nu, DE)
        C = PQ[0] + jnp.einsum("j,jkl->kl", c, Gg)
        H = jnp.einsum("j,jk,jl->kl", c1, a, a) + C - Oi
        gpi = jnp.einsum("llk->k", PQ[1:]) + jnp.einsum("jl,jlk->k", Pa, Gg)
        gl = grad_eta_l(y, a, y0, eta, d, ls, lo)
        lam = jnp.linalg.solve(H, gpi + gl)
        ybar, abar, r0, g_ls, g_lo = jax.grad(Lam, argnums=(0, 1, 2, 4, 5))(y, a, y0, eta, ls, lo, lam, d)
        muref = Oi @ (eta - lam)                                             # Eq. 18, J part
        # reverse sweep over z for ALL phi (only phi_3, phi_4 are needed; 0..2 checks muscore)
        sweep = jax.grad(lambda ph: jnp.sum(ybar * self.J_of(ph)[0]) + jnp.sum(abar * self.J_of(ph)[1]))(phi)
        # population-prediction term: one x-adjoint at eta = 0, quadratures in all directions
        nu0 = rc.xadjoint(x0pre, s, rc.scatter((r0[:, None] * gw0[:, :NX])[:, None, :], oi))[:, 0]
        quad0 = jax.vmap(lambda x, v: jax.vjp(rc.step, jnp.concatenate([x, s]))[1](v)[0][NX:])(x0pre, nu0).sum(0)
        pop = quad0 + jnp.einsum("j,ji->i", r0, gw0[:, NX:])
        pop_ad = jax.grad(lambda ph: r0 @ self.y_of(ph))(s)
        g_s = jnp.concatenate([muref, sweep[Q:]]) + pop
        grad = jnp.concatenate([g_s, g_ls[None], g_lo])
        value = l_i(y, y0, eta, d, ls, lo) + pit(a, y0, ls, lo)
        return dict(value=value, grad=grad, H=H, lam=lam, muref=muref, sweep=sweep, pop=pop, pop_ad=pop_ad,
                    r0=r0, ybar=ybar, abar=abar, gpi=gpi)

    # ---------------------------------------------------------- AD reference gradient (IFT)
    def grad_ift(self, b, eta, d):
        gb, ge = jax.grad(self.F_sub, argnums=(0, 1))(b, eta, d)
        Hll = jax.hessian(self.l_sub, 1)(b, eta, d)
        Mlb = jax.jacfwd(jax.grad(self.l_sub, 1), 0)(b, eta, d)
        return gb - ge @ jnp.linalg.solve(Hll, Mlb), Hll

    # ---------------------------------------------------------- observed information
    def info_manuscript(self, b, eta, d):
        g = self.grad_manuscript(b, eta, d)
        s, ls, lo = unpack(b)
        phi = s.at[:Q].add(eta)
        oi = self.obs_idx
        lam, ybar, abar, r0, H = g["lam"], g["ybar"], g["abar"], g["r0"], g["H"]
        y, a = self.J_of(phi)
        n = y.shape[0]
        # tangents of (y, a) along phi (5 directions) and of yhat0 along phi0 (5 directions)
        Ty, Ta = jax.vmap(lambda e: jax.jvp(self.J_of, (phi,), (e,))[1])(jnp.eye(5))     # (5,n), (5,n,q)
        x0pre, X0pre, x0post, X0post = rc.forward(s, ALL)                                 # tangents at eta=0
        y0, T0, gw0, Hg0 = rc.outputs(x0post[oi], X0post[oi], s, ALL)                     # T0 (n,5)
        # seed second-order terms
        Jsec = jax.hessian(lambda ph: jnp.sum(ybar * self.J_of(ph)[0]) + jnp.sum(abar * self.J_of(ph)[1]))(phi)
        nu0 = rc.xadjoint(x0pre, s, rc.scatter((r0[:, None] * gw0[:, :NX])[:, None, :], oi))
        To0 = jax.vmap(lambda X: rc.tmat(X, ALL))(X0post[oi])
        Y0sec = (rc.pair_quadratures(x0pre, X0pre, s, nu0, ALL)[0]
                 + jnp.einsum("j,jak,jab,jbl->kl", r0, To0, Hg0, To0))                   # discrete Lemma A
        Y0sec_ad = jax.hessian(lambda ph: r0 @ self.y_of(ph))(s)
        # Hessian of Psi in v = (y, a, y0, eta, ls, lo)
        nv = n + n * Q + n + Q + 1 + Q
        sl = np.cumsum([0, n, n * Q, n, Q, 1, Q])

        def Psi(v):
            return Lam(v[sl[0]:sl[1]], v[sl[1]:sl[2]].reshape(n, Q), v[sl[2]:sl[3]], v[sl[3]:sl[4]],
                       v[sl[4]], v[sl[5]:sl[6]], lam, d)
        v0 = jnp.concatenate([y, a.reshape(-1), y0, eta, ls[None], lo])
        HPsi = jax.hessian(Psi)(v0)
        # tangent matrix T (nv x 17), u = (phi 5, phi0 5, eta 3, ls 1, lo 3)
        T = jnp.zeros((nv, 17))
        T = T.at[sl[0]:sl[1], 0:5].set(Ty.T).at[sl[1]:sl[2], 0:5].set(Ta.reshape(5, -1).T)
        T = T.at[sl[2]:sl[3], 5:10].set(T0).at[sl[3]:sl[4], 10:13].set(jnp.eye(Q))
        T = T.at[sl[4], 13].set(1.0).at[sl[5]:sl[6], 14:17].set(jnp.eye(Q))
        G = T.T @ HPsi @ T
        G = G.at[0:5, 0:5].add(Jsec).at[5:10, 5:10].add(Y0sec)
        # (b 9, eta 3) -> u
        L = np.zeros((17, 12))
        L[0:5, 0:5] = np.eye(5); L[0:Q, 9:12] = np.eye(Q); L[5:10, 0:5] = np.eye(5)
        L[10:13, 9:12] = np.eye(Q); L[13, 5] = 1.0; L[14:17, 6:9] = np.eye(Q)
        L = jnp.asarray(L)
        W12 = L.T @ G @ L
        # mode derivative from the first derivatives of grad_eta l (exact H)
        glv = jax.jacfwd(lambda v: grad_eta_l(v[sl[0]:sl[1]], v[sl[1]:sl[2]].reshape(n, Q), v[sl[2]:sl[3]],
                                              v[sl[3]:sl[4]], d, v[sl[4]], v[sl[5]:sl[6]]))(v0)
        M = glv @ T @ L                                        # (q, 12); M[:, 9:] = H (check)
        D = -jnp.linalg.solve(H, M[:, :9])
        B = jnp.concatenate([jnp.eye(9), D])
        Hb = B.T @ W12 @ B
        return dict(Hb=0.5 * (Hb + Hb.T), Y0sec=Y0sec, Y0sec_ad=Y0sec_ad, M_eta_vs_H=M[:, 9:] - H)

    def info_reference(self, b, eta, d):
        """Second-order implicit-function theorem, all derivatives by AD of the RK4 map."""
        z = jnp.concatenate([eta, b])
        lz = lambda z: self.l_sub(z[Q:], z[:Q], d)
        pz = lambda z: self.F_sub(z[Q:], z[:Q], d) - lz(z)
        hl = jax.hessian(lz)(z)
        third = jax.jacfwd(jax.jacfwd(lambda zz: jax.grad(lz)(zz)[:Q]))(z)
        pg, ph = jax.grad(pz)(z), jax.hessian(pz)(z)
        mode1 = -jnp.linalg.solve(hl[:Q, :Q], hl[:Q, Q:])
        A = jnp.concatenate([mode1, jnp.eye(9)])
        mode2 = -jnp.linalg.solve(hl[:Q, :Q], jnp.einsum("iab,am,bn->imn", third, A, A).reshape(Q, -1)).reshape(Q, 9, 9)
        return hl[Q:, Q:] + hl[Q:, :Q] @ mode1 + A.T @ ph @ A + jnp.einsum("i,imn->mn", pg[:Q], mode2)


def scaled(x, r):
    return float(jnp.max(jnp.abs(x - r)) / jnp.max(jnp.abs(r)))


def run(out, n_info=None):
    fo = Foce()
    out_f = {}
    gm = jax.jit(fo.grad_manuscript)
    gi = jax.jit(fo.grad_ift)
    pop_obj = jax.jit(lambda b, e: jax.vmap(lambda e1, d1: fo.F_sub(b, e1, d1))(e, fo.y).sum())
    for label, shift in (("off_optimum_focei_plus_0.1", 0.1), ("at_focei_estimates", 0.0)):
        b = jnp.asarray(fo.fit["focei_b"]) + shift
        t0 = time.perf_counter()
        modes = fo.modes(b, jnp.asarray(fo.fit["focei_modes"]))
        worst = dict(grad_vs_IFT_AD=0.0, H_vs_AD=0.0, muref_vs_sweep=0.0, pop_term_quadrature_vs_AD=0.0)
        gsum, gref, gabs = jnp.zeros(9), jnp.zeros(9), jnp.zeros(9)
        pop_share = 0.0
        for i in range(len(fo.y)):
            r = gm(b, modes[i], fo.y[i])
            g_ref, Hll = gi(b, modes[i], fo.y[i])
            worst["grad_vs_IFT_AD"] = max(worst["grad_vs_IFT_AD"], scaled(r["grad"], g_ref))
            worst["H_vs_AD"] = max(worst["H_vs_AD"], scaled(r["H"], Hll))
            worst["muref_vs_sweep"] = max(worst["muref_vs_sweep"], scaled(r["muref"], r["sweep"][:Q]))
            worst["pop_term_quadrature_vs_AD"] = max(worst["pop_term_quadrature_vs_AD"], scaled(r["pop"], r["pop_ad"]))
            pop_share = max(pop_share, float(jnp.max(jnp.abs(r["pop"][:5])) / jnp.max(jnp.abs(r["grad"][:5]))))
            gsum, gref, gabs = gsum + r["grad"], gref + g_ref, gabs + jnp.abs(g_ref)
        worst["population_gradient_vs_IFT_AD"] = float(jnp.max(jnp.abs(gsum - gref)) / jnp.max(gabs))
        worst["max_share_of_population_prediction_term_in_structural_gradient"] = pop_share
        # without the population-prediction term (what one gets if R is treated as constant)
        worst["population_gradient"] = np.asarray(gsum).tolist()
        # central differences of the reconverged objective (Richardson), population
        if shift != 0.0:
            def Fpop(x):
                e = fo.modes(jnp.asarray(x), modes)
                return float(pop_obj(jnp.asarray(x), e))
            fd = np.empty(9)
            for k in range(9):
                def dd(h):
                    e = np.zeros(9); e[k] = h
                    return (Fpop(np.asarray(b) + e) - Fpop(np.asarray(b) - e)) / (2 * h)
                fd[k] = (4 * dd(5e-4) - dd(1e-3)) / 3
            worst["population_gradient_vs_central_differences_rel"] = np.abs(
                (np.asarray(gsum) - fd) / fd).tolist()
            worst["central_differences"] = fd.tolist()
        worst["seconds"] = time.perf_counter() - t0
        out_f[label] = worst
        print(label, {k: v for k, v in worst.items() if not isinstance(v, list)}, flush=True)
    # observed information at the FOCEI estimates (FOCE information is evaluated at the same
    # parameter vector; it need not be an FOCE optimum for the identity to hold)
    b = jnp.asarray(fo.fit["focei_b"])
    modes = fo.modes(b, jnp.asarray(fo.fit["focei_modes"]))
    im = jax.jit(fo.info_manuscript)
    ir = jax.jit(fo.info_reference)
    worst = dict(info_vs_second_order_IFT_AD=0.0, pop_second_order_lemmaA_vs_AD=0.0, mode_derivative_M_eta_minus_H=0.0)
    tot_m, tot_r = jnp.zeros((9, 9)), jnp.zeros((9, 9))
    subj = range(len(fo.y)) if n_info is None else range(n_info)
    t0 = time.perf_counter()
    for i in subj:
        r = im(b, modes[i], fo.y[i])
        ref = ir(b, modes[i], fo.y[i])
        worst["info_vs_second_order_IFT_AD"] = max(worst["info_vs_second_order_IFT_AD"], scaled(r["Hb"], ref))
        worst["pop_second_order_lemmaA_vs_AD"] = max(worst["pop_second_order_lemmaA_vs_AD"],
                                                     scaled(r["Y0sec"], r["Y0sec_ad"]))
        worst["mode_derivative_M_eta_minus_H"] = max(worst["mode_derivative_M_eta_minus_H"],
                                                     float(jnp.max(jnp.abs(r["M_eta_vs_H"]))))
        tot_m, tot_r = tot_m + r["Hb"], tot_r + ref
        if i == 0:
            print("info subject 0", worst, time.perf_counter() - t0, flush=True)
    worst["subjects"] = len(list(subj))
    worst["population_info_vs_reference"] = scaled(tot_m, tot_r)
    try:
        worst["se_manuscript"] = np.sqrt(np.diag(np.linalg.inv(-np.asarray(tot_m)))).tolist()
        worst["se_reference"] = np.sqrt(np.diag(np.linalg.inv(-np.asarray(tot_r)))).tolist()
    except np.linalg.LinAlgError:
        pass
    worst["seconds"] = time.perf_counter() - t0
    out_f["information_at_focei_estimates"] = worst
    print(json.dumps(worst, indent=1), flush=True)
    out["foce_population_prediction_variance"] = out_f
    return out


if __name__ == "__main__":
    import argparse
    ap = argparse.ArgumentParser()
    ap.add_argument("--n-info", type=int, default=None, help="subjects in the information check (default all)")
    res = run({}, n_info=ap.parse_args().n_info)
    (HERE.parent / "shortcuts-results" / "foce_population_prediction.json").write_text(json.dumps(res, indent=2))
```
