## Supplementary material for "Efficient adjoint contraction of higher-order sensitivities for the Laplacian population likelihood family": Online Resource 1: laplace_info_reduced.py

```
"""Observed information of the full Laplacian method WITHOUT the forward
second-order eta-system as the swept state.

Reduced program (per subject):  forward x, S_eta (first order); backward nu_c
(x-adjoint with seeds c_j);  C = sum_j c_j A_j by pair quadratures;  the Lagrangian
Lambda = l + pi(H) - lambda^T grad_eta l reads (y, a, C) only.

Information, lambda fixed (reduced Hessian, Eq. 22 of the manuscript):
  tangents of the program (x, S, nu_c) along the q + P structural directions and of
  nu_c along the residual-error parameter;  ONE adjoint of the program
  (mu_x, mu_S, mu_nu; mu_nu is the contracted second-order state sigma);
  pair terms  [u'_a, e_a]^T (Hessian of the program Lagrangian) [u'_b, e_b].

Unique state blocks, per state variable (q = 3, P = 2, one residual parameter):
  primal (1+q)+1, eta-tangents q(q+1)/2 + q, theta-tangents P(q+2), sigma 1,
  adjoint program q+2:   C(q+2,2) + P(q+2) + 2q + 3 + n_sigma = 30
  route with the full order-r system (order-3 forward, P tangents and one sweep of the order-2 system): 50.

References: (i) the 12 x 12 Hessian of Lambda by AD through the order-2 engine of
analysis/shortcuts_twocmt.py; (ii) Algorithm 1 of the manuscript per subject
(analysis/check_sensitivity_adjoint.py); (iii) the direct third/fourth-order forward
construction, summed over subjects.

Run from the folder that contains analysis/:
    uv run --no-project --with jax --with scipy python analysis/first_order/laplace_info_reduced.py
"""
import json

from reduced_common import (EYE, HERE, N, NPHI, NX, Q, X0, forward, gout, jax, jnp, load_case, m, np,
                            outputs, scatter, step, tmat)
import check_sensitivity_adjoint as chk

DE = jnp.arange(Q)


def Psi(y, a, C, e, lsig, lom, lam, d):
    H = jnp.einsum("j,jk,jl->kl", m.c1_fn(d, y, lsig), a, a) + C - m.omega_inv(lom)
    return m.l_i(y, e, d, lsig, lom) + m.penalty(H) - lam @ m.grad_eta_l(y, a, e, d, lsig, lom)


def out_of(xs, Xs, nus, phi, lsig, d, obs_idx):
    """(y, a, C) from the trajectories; C_kl = sum_j c_j d2y_j/d(eta_k)d(eta_l)."""
    y, a, gw, Hg = outputs(xs[1:][obs_idx], Xs[1:][obs_idx], phi, DE)
    c = m.c_fn(d, y, lsig)
    Tn = jax.vmap(lambda X: tmat(X, DE))(Xs)
    Wn = jax.vmap(lambda x: jnp.concatenate([x, phi]))(xs[:-1])
    Hn = jax.vmap(lambda w, v: jax.hessian(lambda w: v @ step(w))(w))(Wn, nus)
    To = Tn[1:][obs_idx]
    C = jnp.einsum("nak,nab,nbl->kl", Tn[:-1], Hn, Tn[:-1]) + jnp.einsum("j,jak,jab,jbl->kl", c, To, Hg, To)
    return (y, a, C), c, gw


def program(phi, lsig, d, obs_idx, dx, dX, dnu):
    """x_{n+1} = Phi + dx_n;  S_{n+1} = Phi_w T + dX_n;  nu_n = jump_n + Phi_x^T nu_{n+1} + dnu_n."""
    def fbody(carry, pert):
        x, X = carry
        w = jnp.concatenate([x, phi])
        nxt = (step(w) + pert[0], jax.jacfwd(step)(w) @ tmat(X, DE) + pert[1])
        return nxt, nxt
    z0 = (X0, jnp.zeros((NX, Q)))
    _, (xpost, Xpost) = jax.lax.scan(fbody, z0, (dx, dX))
    xs = jnp.concatenate([X0[None], xpost])
    Xs = jnp.concatenate([z0[1][None], Xpost])
    y, a, gw, _ = outputs(xpost[obs_idx], Xpost[obs_idx], phi, DE)
    jumps = scatter(m.c_fn(d, y, lsig)[:, None] * gw[:, :NX], obs_idx)

    def bbody(prop, xs_):
        x, jmp, pert = xs_
        nu = jmp + prop + pert
        return jax.vjp(step, jnp.concatenate([x, phi]))[1](nu)[0][:NX], nu
    _, nus = jax.lax.scan(bbody, jnp.zeros(NX), (xs[:-1], jumps, dnu), reverse=True)
    return (xs, Xs, nus), out_of(xs, Xs, nus, phi, lsig, d, obs_idx)[0]


def lagrangian(u, phi, lsig, mu, e, lom, lam, d, obs_idx):
    """Psi(out(u, p)) - mu . (residuals of the program): stationary in u."""
    xs, Xs, nus = u
    Wn = jax.vmap(lambda x: jnp.concatenate([x, phi]))(xs)
    Jn = jax.vmap(jax.jacfwd(step))(Wn)                                  # (N+1, 3, 8)
    Tn = jax.vmap(lambda X: tmat(X, DE))(Xs)
    Rx = xs[1:] - jax.vmap(step)(Wn[:-1])
    RX = Xs[1:] - jnp.einsum("nia,nak->nik", Jn[:-1], Tn[:-1])
    (y, a, C), c, gw = out_of(xs, Xs, nus, phi, lsig, d, obs_idx)
    jumps = scatter(c[:, None] * gw[:, :NX], obs_idx)
    nxt = jnp.concatenate([nus[1:], jnp.zeros((1, NX))])
    Rnu = nus - jumps - jnp.einsum("nij,ni->nj", Jn[1:, :, :NX], nxt)
    return (Psi(y, a, C, e, lsig, lom, lam, d)
            - jnp.sum(mu[0] * Rx) - jnp.sum(mu[1] * RX) - jnp.sum(mu[2] * Rnu))


def info_reduced(obs_idx, b, eta, d):
    _, lsig, lom = m.unpack(b)
    phi = m.phi_of(b, eta)
    zero = (jnp.zeros((N, NX)), jnp.zeros((N, NX, Q)), jnp.zeros((N, NX)))
    prog = lambda ph, ls, pert=zero: program(ph, ls, d, obs_idx, *pert)
    u, (y, a, C) = prog(phi, lsig)
    H = jnp.einsum("j,jk,jl->kl", m.c1_fn(d, y, lsig), a, a) + C - m.omega_inv(lom)

    # tangents of the program: 5 structural phi-directions and the residual parameter
    dphi = jnp.concatenate([EYE, jnp.zeros((1, NPHI))])
    dls = jnp.zeros(NPHI + 1).at[NPHI].set(1.0)
    ut, ot = jax.vmap(lambda dp, dl: jax.jvp(prog, (phi, lsig), (dp, dl))[1])(dphi, dls)

    # d(pi)/d(eta) and the adjoint vector from the eta-tangents of (y, a, C)
    pi_of = lambda y, a, C: m.penalty(jnp.einsum("j,jk,jl->kl", m.c1_fn(d, y, lsig), a, a) + C
                                      - m.omega_inv(lom))
    gpi = jax.vmap(lambda *t: jax.jvp(pi_of, (y, a, C), t)[1])(*[t[:Q] for t in ot])
    gl = m.grad_eta_l(y, a, eta, d, lsig, lom)
    lam = jnp.linalg.solve(H, gpi + gl)

    # one adjoint of the program: mu = d(Lambda)/d(perturbation of each recursion)
    Lam_pert = lambda pert: Psi(*prog(phi, lsig, pert)[1], eta, lsig, lom, lam, d)
    mu = jax.grad(Lam_pert)(zero)

    # pair terms: second directional derivatives of the program Lagrangian
    Lg = lambda u, ph, ls: lagrangian(u, ph, ls, mu, eta, lom, lam, d, obs_idx)
    stat = jax.grad(Lg)(u, phi, lsig)                        # must vanish
    # stationarity in every program variable (x_0 and S_0 are fixed data, not variables)
    stat = (jnp.max(jnp.abs(stat[0][1:])) + jnp.max(jnp.abs(stat[1][1:])) + jnp.max(jnp.abs(stat[2])))
    tans = (ut, dphi, dls)
    pick = lambda k: jax.tree_util.tree_map(lambda t: t[k], tans)

    def second(ka, kb):
        f1 = lambda *args: jax.jvp(Lg, args, pick(ka))[1]
        return jax.jvp(f1, (u, phi, lsig), pick(kb))[1]
    ia, ib = np.triu_indices(NPHI + 1)
    vals = jax.vmap(second)(jnp.asarray(ia), jnp.asarray(ib))
    Wprog = jnp.zeros((NPHI + 1, NPHI + 1)).at[ia, ib].set(vals).at[ib, ia].set(vals)

    # explicit blocks (eta in the prior, Omega): closed form in (y, a, C) and their tangents
    xv0 = jnp.concatenate([eta, lom])
    gx = lambda y, a, C, ls: jax.grad(lambda xv: Psi(y, a, C, xv[:Q], ls, xv[Q:], lam, d))(xv0)
    W_px = jax.vmap(lambda ty, ta, tC, tl: jax.jvp(gx, (y, a, C, lsig), (ty, ta, tC, tl))[1])(*ot, dls)
    W_xx = jax.hessian(lambda xv: Psi(y, a, C, xv[:Q], lsig, xv[Q:], lam, d))(xv0)
    ip = np.array([0, 1, 2, 3, 4, 8]); ix = np.array([5, 6, 7, 9, 10, 11])   # u = (phi, eta, lsig, lom)
    W = jnp.zeros((12, 12))
    W = W.at[np.ix_(ip, ip)].set(Wprog).at[np.ix_(ip, ix)].set(W_px).at[np.ix_(ix, ip)].set(W_px.T)
    W = W.at[np.ix_(ix, ix)].set(W_xx)

    # mode response and reduced Hessian, exactly as in the information loop of Algorithm 1
    L = np.zeros((12, 12))
    L[:5, :5] = np.eye(5); L[:Q, 9:] = np.eye(Q)
    L[5:5 + Q, 9:] = np.eye(Q); L[5 + Q, 5] = 1.0; L[6 + Q:, 6:9] = np.eye(Q)
    L = jnp.asarray(L)
    glf = lambda y, a, xv: m.grad_eta_l(y, a, xv[:Q], d, xv[Q], xv[Q + 1:])
    xvu = jnp.concatenate([eta, lsig[None], lom])
    M_p = jax.vmap(lambda ty, ta: jax.jvp(lambda y, a: glf(y, a, xvu), (y, a), (ty, ta))[1])(
        ot[0][:NPHI], ot[1][:NPHI]).T
    M_x = jax.jacfwd(lambda xv: glf(y, a, xv))(xvu)
    M = jnp.concatenate([M_p, M_x], axis=1) @ L
    D = -jnp.linalg.solve(H, M[:, :9])
    B = jnp.concatenate([jnp.eye(9), D])
    Hb = B.T @ (L.T @ W @ L) @ B
    # structure of the tangents (what is actually new work)
    sym = jnp.max(jnp.abs(ut[1][:Q] - jnp.swapaxes(ut[1][:Q], 0, 3)))       # dS_l/d(eta_k) symmetric
    dup = jnp.max(jnp.abs(jnp.moveaxis(ut[0][:Q], 0, 2) - u[1]))            # dx/d(eta_k) = S_k
    ls0 = jnp.max(jnp.abs(ut[0][NPHI])) + jnp.max(jnp.abs(ut[1][NPHI]))     # sigma moves nu_c only
    return dict(W=W, Hb=0.5 * (Hb + Hb.T), lam=lam, stationarity=stat, sym=sym, dup=dup, ls0=ls0,
                mu_nu=mu[2], H=H)


def reference_W(ctx, b, eta, d, lam):
    """12 x 12 Hessian of Lambda in u = (phi, eta, lsig, lom) through the order-2 engine."""
    e2 = ctx.E[2]
    phi0 = m.phi_of(b, eta)
    _, lsig, lom = m.unpack(b)

    def Lam(uv):
        ph = uv[:5]
        J = m.dense(e2, e2.outputs(e2.forward_obs(ph, ctx.slot, ctx.n_obs), ph), 2)
        return m.Lambda("laplace", J, uv[5:8], d, uv[8], uv[9:], lam)
    return jax.hessian(Lam)(jnp.concatenate([phi0, eta, lsig[None], lom]))


def main():
    case, fit = load_case()
    ctx = case.ctx
    b = jnp.asarray(fit["laplace_b"])
    modes = jnp.asarray(case.modes(b, fit["laplace_modes"], tol=1e-12))
    new = jax.jit(lambda e, d: info_reduced(ctx.obs_idx, b, e, d))
    refW = jax.jit(lambda e, d, lam: reference_W(ctx, b, e, d, lam))
    alg1 = jax.jit(lambda e, d: chk.algorithm1(ctx, "laplace", b, e, d)[2])
    idx2 = np.array([[ctx.E[2].pos[tuple(sorted((k, l)))] for l in range(Q)] for k in range(Q)])
    sig_ref = jax.jit(lambda e: ctx.E[2].forward_store(m.phi_of(b, e), ctx.obs_idx)[0][2][1:][..., idx2])
    worst = dict(W_vs_AD=0.0, Hb_vs_algorithm1=0.0, stationarity=0.0, tangent_symmetry=0.0,
                 tangent_dx_equals_S=0.0, sigma_direction_moves_x_or_S=0.0)
    tot = jnp.zeros((9, 9))
    for i in range(len(case.y)):
        r = new(modes[i], case.y[i])
        Wr = refW(modes[i], case.y[i], r["lam"])
        Hr = alg1(modes[i], case.y[i])
        sc = lambda x, ref: float(jnp.max(jnp.abs(x - ref)) / jnp.max(jnp.abs(ref)))
        worst["W_vs_AD"] = max(worst["W_vs_AD"], sc(r["W"], Wr))
        worst["Hb_vs_algorithm1"] = max(worst["Hb_vs_algorithm1"], sc(r["Hb"], Hr))
        worst["stationarity"] = max(worst["stationarity"], float(r["stationarity"]))
        worst["tangent_symmetry"] = max(worst["tangent_symmetry"], float(r["sym"]))
        worst["tangent_dx_equals_S"] = max(worst["tangent_dx_equals_S"], float(r["dup"]))
        worst["sigma_direction_moves_x_or_S"] = max(worst["sigma_direction_moves_x_or_S"], float(r["ls0"]))
        tot = tot + r["Hb"]
        if i == 0:
            print("subject 0", worst, flush=True)
        # mu_nu is the contracted second-order state sigma = sum_kl W_kl d2x/d(eta_k)d(eta_l)
        e2 = ctx.E[2]
        S2 = sig_ref(modes[i])
        Wm = -0.5 * jnp.linalg.inv(r["H"])
        sref = jnp.einsum("nikl,kl->ni", S2, Wm)
        worst["mu_nu_vs_contracted_second_order"] = max(
            worst.get("mu_nu_vs_contracted_second_order", 0.0), sc(r["mu_nu"][:-1], sref))
    direct = m.batch(lambda c, bb, e, d: m.subject_info_direct(c, "laplace", bb, e, d), ctx)(b, modes, case.y)
    worst["population_information_vs_direct"] = float(jnp.max(jnp.abs(tot - direct)) / jnp.max(jnp.abs(direct)))
    se_new = np.sqrt(np.diag(np.linalg.inv(-np.asarray(tot))))
    se_dir = np.sqrt(np.diag(np.linalg.inv(-np.asarray(direct))))
    worst["standard_errors_max_rel_diff"] = float(np.max(np.abs(se_new / se_dir - 1)))
    q, P, ns = Q, NPHI - Q, 1
    worst["state_blocks_per_state_variable"] = {
        "reduced": {"primal": q + 2, "eta_tangents": q * (q + 1) // 2 + q, "theta_tangents": P * (q + 2),
                    "residual_parameter": ns, "adjoint_program": q + 2,
                    "total": (q + 1) * (q + 2) // 2 + P * (q + 2) + 2 * q + 3 + ns},
        "second_order": (q + 1) * (q + 2) * (q + 3) // 6 + (P + 1) * (q + 1) * (q + 2) // 2}
    print(json.dumps(worst, indent=1), flush=True)
    (HERE.parent / "shortcuts-results" / "first_order_laplace_information.json").write_text(json.dumps(worst, indent=2))


if __name__ == "__main__":
    main()
```
