## Supplementary material for "Efficient adjoint contraction of higher-order sensitivities for the Laplacian population likelihood family": Online Resource 1: lean_gradient.py

```
"""Gradients of FOCEI and of the full Laplacian objective from FIRST-order
random-effect sensitivities only (state count linear in q).

FOCEI   forward  x, S_eta                       NX (1 + q)
        back 1   nu_c, nu_1..nu_q (x-adjoints)  NX (q + 1)   -> exact H, d(pi~)/d(eta), lambda
        back 2   nu_x (only if P > 0)           NX           -> the P remaining parameters
Laplace forward  x, S_eta                       NX (1 + q)
        back 1   nu_c                           NX           -> exact H, W = -H^-1/2
        forward  sigma = sum_kl W_kl S_kl       NX           -> tr(W A_j) per observation
        back 2   nu_S,1..q                      NX q         -> d(pi)/d(eta), lambda
        back 3   nu_x (only if P > 0)           NX           -> the P remaining parameters

Reference: analysis/shortcuts_twocmt.py::subject_grad_lean (forward order-2 / order-3
eta-system, the route with the full order-r system), every subject, off the optimum
(b_est + 0.1, the point of the manuscript's gradient checks) and at the estimates.

Run from the folder that contains analysis/:
    uv run --no-project --with jax --with scipy python analysis/first_order/lean_gradient.py
"""
import json

from reduced_common import (EYE, HERE, N, NPHI, NX, Q, X0, c2_fn, forward, gout, jax, jnp, load_case,
                            m, np, outputs, pair_quadratures, scatter, step, tmat, xadjoint)

DE = jnp.arange(Q)                       # eta directions of phi


def nux_sweep(xpre, Xpre, xobs, Xobs, phi, obs_idx, nuS, extra_step, extra_obs, ybar, abar):
    """The single nu_x sweep (adjoint of x) for the remaining parameters.
    nuS (N, q, NX): adjoints of S_l after the jump; extra_*: further frozen terms
    (Laplace: the contracted second-order state sigma).  Returns d/d(phi) (5,)."""
    def obs_fun(w, X, yb, ab, ex):
        gw = jax.grad(gout)(w)
        return yb * gout(w) + ab @ (gw @ tmat(X, DE)) + extra_obs(w, X, ex)
    n_obs = xobs.shape[0]
    exo = extra_obs.data
    gobs = jax.vmap(lambda x, X, yb, ab, j: jax.grad(obs_fun)(
        jnp.concatenate([x, phi]), X, yb, ab, jax.tree_util.tree_map(lambda t: t[j], exo)))(
        xobs, Xobs, ybar, abar, jnp.arange(n_obs))
    jx = scatter(gobs[:, :NX], obs_idx)

    def body(carry, xs):
        nux, acc = carry
        x, X, nS, jmp, ex = xs
        nux = nux + jmp
        w = jnp.concatenate([x, phi])

        def s(w):
            Jw = jax.jacfwd(step)(w)
            return nux @ step(w) + jnp.sum(nS.T * (Jw @ tmat(X, DE))) + extra_step(w, X, ex)
        gw = jax.grad(s)(w)
        return (gw[:NX], acc + gw[NX:]), None
    (_, acc), _ = jax.lax.scan(body, (jnp.zeros(NX), jnp.zeros(NPHI)),
                               (xpre, Xpre, nuS, jx, extra_step.data), reverse=True)
    return acc + gobs[:, NX:].sum(axis=0)


class Extra:
    def __init__(self, fun, data):
        self.fun, self.data = fun, data

    def __call__(self, *a):
        return self.fun(*a)


def focei_lean(obs_idx, b, eta, d, lam_override=None, mask=None):
    _, lsig, lom = m.unpack(b)
    phi = m.phi_of(b, eta)
    xpre, Xpre, xpost, Xpost = forward(phi, DE)                    # NX (1 + q)
    xobs, Xobs = xpost[obs_idx], Xpost[obs_idx]
    y, a, gw, Hg = outputs(xobs, Xobs, phi, DE)
    Gg = jax.vmap(lambda X, H: tmat(X, DE).T @ H @ tmat(X, DE))(Xobs, Hg)   # d2 g [T_k, T_l]
    c, c1 = m.c_fn(d, y, lsig), m.c1_fn(d, y, lsig)
    Py, Pa = jax.grad(lambda y, a: m.pi_of("focei", (y, a), d, lsig, lom), argnums=(0, 1))(y, a)
    # back 1: nu_c (seed c_j) and nu_l (seed Pa_jl), plain x-adjoints      NX (q + 1)
    seeds = jnp.concatenate([c[:, None], Pa], axis=1)              # (n_obs, 1 + q)
    nu = xadjoint(xpre, phi, scatter(seeds[:, :, None] * gw[:, None, :NX], obs_idx))
    if mask is not None:        # drop adjoint components of structurally zero S_l
        nu = nu.at[:, 1:].multiply(mask[None])
    PQ = pair_quadratures(xpre, Xpre, phi, nu, DE)                 # (1 + q, q, q)
    C = PQ[0] + jnp.einsum("j,jkl->kl", c, Gg)                     # sum_j c_j A_j
    H = jnp.einsum("j,jk,jl->kl", c1, a, a) + C - m.omega_inv(lom)
    gpi = (Py @ a + jnp.einsum("jl,jlk->k", Pa, Gg) + jnp.einsum("llk->k", PQ[1:]))
    gl = m.grad_eta_l(y, a, eta, d, lsig, lom)
    lam = jnp.linalg.solve(H, gpi + gl) if lam_override is None else lam_override
    # seeds of Lambda and the explicit components
    Lam = lambda y, a, ls, lo: m.Lambda("focei", (y, a), eta, d, ls, lo, lam)
    ybar, abar, g_ls, g_lo = jax.grad(Lam, argnums=(0, 1, 2, 3))(y, a, lsig, lom)
    # back 2: nu_x only; nu_S,l = nu_l - lam_l nu_c is already known       NX
    nuS = nu[:, 1:] - lam[None, :, None] * nu[:, :1]
    if mask is not None:
        nuS = nuS * mask[None]
    zero = Extra(lambda *a: 0.0, jnp.zeros(N))
    zero_o = Extra(lambda *a: 0.0, jnp.zeros(xobs.shape[0]))
    gphi = nux_sweep(xpre, Xpre, xobs, Xobs, phi, obs_idx, nuS, zero, zero_o, ybar, abar)
    value = m.l_i(y, eta, d, lsig, lom) + m.pi_of("focei", (y, a), d, lsig, lom)
    mu = m.omega_inv(lom) @ (eta - lam)
    return dict(value=value, grad=m.assemble(gphi, g_ls, g_lo), H=H, gpi=gpi, lam=lam, mu=mu)


def laplace_lean(obs_idx, b, eta, d):
    _, lsig, lom = m.unpack(b)
    phi = m.phi_of(b, eta)
    xpre, Xpre, xpost, Xpost = forward(phi, DE)                    # NX (1 + q)
    xobs, Xobs = xpost[obs_idx], Xpost[obs_idx]
    y, a, gw, Hg = outputs(xobs, Xobs, phi, DE)
    Tobs = jax.vmap(lambda X: tmat(X, DE))(Xobs)
    Gg = jnp.einsum("jak,jab,jbl->jkl", Tobs, Hg, Tobs)
    c, c1, c2 = m.c_fn(d, y, lsig), m.c1_fn(d, y, lsig), c2_fn(d, y, lsig)
    # back 1: nu_c -> exact H                                               NX
    nuc = xadjoint(xpre, phi, scatter((c[:, None] * gw[:, :NX])[:, None, :], obs_idx))
    C = pair_quadratures(xpre, Xpre, phi, nuc, DE)[0] + jnp.einsum("j,jkl->kl", c, Gg)
    Oi = m.omega_inv(lom)
    H = jnp.einsum("j,jk,jl->kl", c1, a, a) + C - Oi
    W = jax.grad(m.penalty)(H)                                     # d(pi)/dH = -H^-1/2
    W = 0.5 * (W + W.T)
    nuc = nuc[:, 0]
    # forward 2: sigma = sum_kl W_kl d2x/d(eta_k)d(eta_l)                    NX
    def sig_body(sig, xs):
        x, X = xs
        w = jnp.concatenate([x, phi])
        T = tmat(X, DE)
        nxt = jax.jacfwd(step)(w)[:, :NX] @ sig + jnp.einsum(
            "iab,ab->i", jax.jacfwd(jax.jacfwd(step))(w), T @ W @ T.T)
        return nxt, (sig, nxt)
    _, (sigpre, sigpost) = jax.lax.scan(sig_body, jnp.zeros(NX), (xpre, Xpre))
    sigobs = sigpost[obs_idx]
    tau = jnp.einsum("ji,ji->j", gw[:, :NX], sigobs) + jnp.einsum("kl,jkl->j", W, Gg)  # tr(W A_j)
    # seeds of pi on (y, a); the seed on A_j is c_j W and acts through tau_j
    Py = c2 * jnp.einsum("jk,kl,jl->j", a, W, a) + c1 * tau
    Pa = 2.0 * c1[:, None] * (a @ W)

    # frozen-(X, sigma) parts of the recursions, as functions of w = (x, phi)
    def step_sig(w, X, sig):
        T = tmat(X, DE)
        return jax.jacfwd(step)(w)[:, :NX] @ sig + jnp.einsum(
            "iab,ab->i", jax.jacfwd(jax.jacfwd(step))(w), T @ W @ T.T)

    def obs_tau(w, X, sig):
        T = tmat(X, DE)
        return jax.grad(gout)(w)[:NX] @ sig + jnp.sum(jax.hessian(gout)(w) * (T @ W @ T.T))

    # back 2: nu_S,l (adjoints of S_l; forced by nu_c through sigma)         NX q
    def jumpS(x, X, sig, pa, cj):
        w = jnp.concatenate([x, phi])
        return jax.grad(lambda X: pa @ (jax.grad(gout)(w) @ tmat(X, DE)) + cj * obs_tau(w, X, sig))(X).T
    jS = scatter(jax.vmap(jumpS)(xobs, Xobs, sigobs, Pa, c), obs_idx)        # (N, q, NX)

    def bodyS(carry, xs):
        nS, acc = carry
        x, X, sig, jmp, nc = xs
        nS = nS + jmp
        w = jnp.concatenate([x, phi])

        def theta(w, X):
            return jnp.sum(nS.T * (jax.jacfwd(step)(w) @ tmat(X, DE))) + nc @ step_sig(w, X, sig)
        gw_, gX = jax.grad(theta, argnums=(0, 1))(w, X)
        return (gX.T, acc + gw_ @ tmat(X, DE)), nS
    (_, quad), nuS = jax.lax.scan(bodyS, (jnp.zeros((Q, NX)), jnp.zeros(Q)),
                                  (xpre, Xpre, sigpre, jS, nuc), reverse=True)

    def omega(w, X, sig, py, pa, cj):
        return py * gout(w) + pa @ (jax.grad(gout)(w) @ tmat(X, DE)) + cj * obs_tau(w, X, sig)
    go = jax.vmap(lambda x, X, sig, py, pa, cj: jax.grad(omega)(
        jnp.concatenate([x, phi]), X, sig, py, pa, cj) @ tmat(X, DE))(xobs, Xobs, sigobs, Py, Pa, c)
    gpi = quad + go.sum(axis=0)
    gl = m.grad_eta_l(y, a, eta, d, lsig, lom)
    lam = jnp.linalg.solve(H, gpi + gl)

    # back 3: nu_x for the remaining parameters                              NX
    ybar = c + Py - c1 * (a @ lam)
    abar = Pa - c[:, None] * lam[None, :]
    nuS_tot = nuS - lam[None, :, None] * nuc[:, None, :]
    ex_step = Extra(lambda w, X, ex: ex[1] @ step_sig(w, X, ex[0]), (sigpre, nuc))
    ex_obs = Extra(lambda w, X, ex: ex[1] * obs_tau(w, X, ex[0]), (sigobs, c))
    gphi = nux_sweep(xpre, Xpre, xobs, Xobs, phi, obs_idx, nuS_tot, ex_step, ex_obs, ybar, abar)

    # explicit residual-error and covariance components (J fixed): only tau_j is needed
    def lam_explicit(ls, lo):
        cc, cc1 = m.c_fn(d, y, ls), m.c1_fn(d, y, ls)
        pilin = jnp.sum(cc1 * jnp.einsum("jk,kl,jl->j", a, W, a) + cc * tau) - jnp.sum(W * m.omega_inv(lo))
        return m.l_i(y, eta, d, ls, lo) + pilin - lam @ m.grad_eta_l(y, a, eta, d, ls, lo)
    g_ls, g_lo = jax.grad(lam_explicit, argnums=(0, 1))(lsig, lom)
    value = m.l_i(y, eta, d, lsig, lom) + m.penalty(H)
    return dict(value=value, grad=m.assemble(gphi, g_ls, g_lo), H=H, gpi=gpi, lam=lam,
                mu=Oi @ (eta - lam), tau=tau, rho=nuS)


def reference(ctx, fam, b, eta, d):
    """Manuscript construction: forward order-3 eta-system for H, d(pi)/d(eta), A_j."""
    _, lsig, lom = m.unpack(b)
    phi = m.phi_of(b, eta)
    e3 = ctx.E[3]
    J = m.dense(e3, e3.outputs(e3.forward_obs(phi, ctx.slot, ctx.n_obs), phi), 3)
    H = m.H_exact(J[0], J[1], J[2], d, lsig, lom)
    gpi = m.grad_pi_shift(fam, J, d, lsig, lom)
    # random-effect sensitivities of order r + 1 and one backward sweep, for both methods
    val, grad = m.subject_grad_lean(ctx, fam, b, eta, d, third=(fam == "laplace"))
    W = jax.grad(m.penalty)(H)
    return dict(value=val, grad=grad, H=H, gpi=gpi, lam=jnp.linalg.solve(H, gpi),
                tau=jnp.einsum("kl,jkl->j", 0.5 * (W + W.T), J[2]))


def scaled(x, ref):
    return float(jnp.max(jnp.abs(x - ref)) / jnp.max(jnp.abs(ref)))


def main():
    case, fit = load_case()
    ctx = case.ctx
    lean = {"focei": focei_lean, "laplace": laplace_lean}
    res = {}
    for fam in ("focei", "laplace"):
        f_new = jax.jit(lambda b, e, d, fam=fam: lean[fam](ctx.obs_idx, b, e, d))
        f_ref = jax.jit(lambda b, e, d, fam=fam: reference(ctx, fam, b, e, d))
        res[fam] = {}
        for label, shift in (("off_optimum", 0.1), ("at_estimates", 0.0)):
            b = jnp.asarray(fit[f"{fam}_b"]) + shift
            modes = case.modes(b, fit[f"{fam}_modes"], tol=1e-12)
            keys = ["value", "grad", "H", "gpi", "lam"] + (["tau"] if fam == "laplace" else [])
            worst = dict.fromkeys(keys + ["mu_vs_sweep"], 0.0)
            gsum_new, gsum_ref, gabs = jnp.zeros(9), jnp.zeros(9), jnp.zeros(9)
            for i in range(len(case.y)):
                new = f_new(b, jnp.asarray(modes[i]), case.y[i])
                ref = f_ref(b, jnp.asarray(modes[i]), case.y[i])
                for k in keys:
                    worst[k] = max(worst[k], scaled(new[k], ref[k]))
                worst["mu_vs_sweep"] = max(worst["mu_vs_sweep"], scaled(new["mu"], new["grad"][:Q]))
                # as in Algorithm 1: the mu-referenced components from the mu score, not from the sweep
                g_alg = new["grad"].at[:Q].set(new["mu"])
                gsum_new, gsum_ref = gsum_new + g_alg, gsum_ref + ref["grad"]
                gabs = gabs + jnp.abs(ref["grad"])
            # population gradient, scaled by the largest sum of absolute subject terms
            # (the population gradient itself vanishes at the estimates)
            worst["population_gradient"] = float(jnp.max(jnp.abs(gsum_new - gsum_ref)) / jnp.max(gabs))
            res[fam][label] = worst
            print(fam, label, worst, flush=True)
    q, P = Q, NPHI - Q
    res["states_per_state_variable"] = {
        "focei": {"forward": 1 + q, "backward_pass1": q + 1, "backward_pass2": 1, "total": 2 * q + 3,
                  "second_order": (q + 1) * (q + 2) // 2 + (q + 1)},
        "laplace": {"forward": 1 + q, "backward_nu_c": 1, "forward_sigma": 1, "backward_nu_S": q,
                    "backward_nu_x": 1, "total": 2 * q + 4,
                    "second_order": (q + 1) * (q + 2) * (q + 3) // 6 + (q + 1) * (q + 2) // 2}}
    (HERE.parent / "shortcuts-results" / "first_order_gradient.json").write_text(json.dumps(res, indent=2))


if __name__ == "__main__":
    main()
```
