## Supplementary material for "Efficient adjoint contraction of higher-order sensitivities for the Laplacian population likelihood family": Online Resource 1: reduced_common.py

```
"""Shared pieces of the first-order construction checks (JAX, 64 bit, single-threaded XLA).

Everything is written for the discrete RK4 map x_{n+1} = Phi(x_n, phi) of
analysis/shortcuts_twocmt.py (same step, same data, same kernel), so every quantity
is the exact derivative of the same discretisation as the existing engine and the
two can be compared to round-off.

Notation. w = (x, phi) in R^(3+5). A direction a of phi has the tangent column
T_a = (X_a, e_a) with X_a = dx/dphi_a (first-order sensitivity; the eta-directions are
phi_0..phi_{Q-1}).  Only FIRST-order tangents X_a are ever integrated forward here.
"""
import sys
from pathlib import Path

HERE = Path(__file__).resolve().parent
sys.path.insert(0, str(HERE.parent))
import shortcuts_twocmt as m  # noqa: E402  (sets XLA flags and x64 before importing jax)

import jax  # noqa: E402
import jax.numpy as jnp  # noqa: E402
import numpy as np  # noqa: E402

STEP, N, Q, NPHI, NX = m.STEP, m.N_STEPS, m.Q, 5, 3
EYE = jnp.eye(NPHI)
X0 = jnp.array([m.DOSE, 0.0, 0.0])


def step(w):
    """One RK4 step of the structural model; w = (x, phi)."""
    x, phi = w[:NX], w[NX:]
    f = lambda x: m.rhs(x, phi)
    k1 = f(x)
    k2 = f(x + STEP / 2 * k1)
    k3 = f(x + STEP / 2 * k2)
    k4 = f(x + STEP * k3)
    return x + STEP / 6 * (k1 + 2 * k2 + 2 * k3 + k4)


def gout(w):
    return m.output(w[:NX], w[NX:])


def tmat(X, dirs):
    """Tangent columns T = (X; E[:, dirs]) of w, shape (8, n_dir)."""
    return jnp.concatenate([X, EYE[:, dirs]], axis=0)


def forward(phi, dirs):
    """x and the first-order tangents X_a (a in dirs): pre-step and post-step values.
    States integrated: NX * (1 + len(dirs))."""
    nd = len(dirs)

    def body(carry, _):
        x, X = carry
        w = jnp.concatenate([x, phi])
        Jw = jax.jacfwd(step)(w)
        nxt = (step(w), Jw @ tmat(X, dirs))
        return nxt, (x, X, nxt[0], nxt[1])
    _, (xpre, Xpre, xpost, Xpost) = jax.lax.scan(body, (X0, jnp.zeros((NX, nd))), None, length=N)
    return xpre, Xpre, xpost, Xpost


def outputs(xobs, Xobs, phi, dirs):
    """y_j, a_j = dy_j/d(dirs), and the output Hessians Hg_j (8x8) at the observations."""
    def one(x, X):
        w = jnp.concatenate([x, phi])
        gw = jax.grad(gout)(w)
        return gout(w), gw @ tmat(X, dirs), gw, jax.hessian(gout)(w)
    return jax.vmap(one)(xobs, Xobs)


def scatter(vals, obs_idx):
    """Place per-observation values on the step grid (jump of the adjoint of x_{n+1})."""
    return jnp.zeros((N,) + vals.shape[1:]).at[obs_idx].set(vals)


def xadjoint(xpre, phi, jumps):
    """Plain x-adjoints nu' = -f_x^T nu for several seed sets at once.
    jumps: (N, n_seed, NX).  Returns nu_{n+1} (after the jump) for every step n.
    States integrated: NX * n_seed."""
    def body(nu, xs):
        x, jmp = xs
        nu = nu + jmp
        w = jnp.concatenate([x, phi])
        prev = jax.vmap(lambda v: jax.vjp(step, w)[1](v)[0][:NX])(nu)
        return prev, nu
    nu0, traj = jax.lax.scan(body, jnp.zeros(jumps.shape[1:]), (xpre, jumps), reverse=True)
    return traj


def pair_quadratures(xpre, Xpre, phi, nu, dirs):
    """sum_n nu_{n+1}^T D^2 Phi(w_n)[T_a, T_b] for every seed set: (n_seed, nd, nd).
    Uses first-order tangents only (Melicher et al. 2017, Lemma 2, discrete form)."""
    def body(acc, xs):
        x, X, v = xs
        w = jnp.concatenate([x, phi])
        T = tmat(X, dirs)
        H = jax.vmap(lambda vv: jax.hessian(lambda w: vv @ step(w))(w))(v)
        return acc + jnp.einsum("ia,sij,jb->sab", T, H, T), None
    nd = len(dirs)
    acc, _ = jax.lax.scan(body, jnp.zeros((nu.shape[1], nd, nd)), (xpre, Xpre, nu))
    return acc


c2_fn = jax.vmap(jax.grad(jax.grad(m._c, argnums=1), argnums=1), in_axes=(0, 0, None))


def load_case():
    case = m.Case()
    fit = np.load(HERE.parent / "shortcuts-results" / "fit.npz")
    return case, fit
```
