## Supplementary material for "Efficient adjoint contraction of higher-order sensitivities for the Laplacian population likelihood family": Online Resource 1: warmstart_lagrangian.py

```
"""The mode derivative for the starting values, and the Lagrangian objective
at an inexact mode, on the case example (discrete RK4 map, exact to round-off).

(a) Full Laplacian method. The x-adjoint w_k of the sweep with the seeds of the inner
    score row S_k = dl/d(eta_k) satisfies w_k = -sum_l H_kl rho_l, with rho_l the
    adjoints of the columns of dx/d(eta) that the gradient already integrates for
    d(pi)/d(eta). The rows of d2l/(d eta d theta) for the parameters without a random
    effect therefore need no further adjoint. Checked by integrating w_k directly.
(b) Objective at a computed mode eta^ = eta* + delta. The plain objective l + pi has an
    error of first order in delta, the Lagrangian Lambda = l + pi - lambda^T dl/d(eta)
    (lambda in its finite-tolerance form) an error of second order. Checked for FOCEI
    and the full Laplacian method at the estimates, every subject, |delta| = 1e-2..1e-5.

Run from the folder that contains analysis/:
    uv run --no-project --with jax --with scipy python analysis/first_order/warmstart_lagrangian.py
"""
import json

from reduced_common import (EYE, HERE, N, NX, Q, forward, gout, jax, jnp, load_case, m, np,
                            outputs, pair_quadratures, scatter, step, tmat, xadjoint)
from lean_gradient import DE, focei_lean, laplace_lean


def score_row_adjoints(obs_idx, b, eta, d):
    """Inner Hessian H and the x-adjoints w_k (k = 1..q) of the sweeps with the seeds of
    S_k: c'_j a_jk on y_j and c_j on a_jk. The column components of the sweep for S_k are
    delta_lk nu_c. Returns H and w after each jump, shape (N, q, NX)."""
    _, lsig, lom = m.unpack(b)
    phi = m.phi_of(b, eta)
    xpre, Xpre, xpost, Xpost = forward(phi, DE)
    xobs, Xobs = xpost[obs_idx], Xpost[obs_idx]
    y, a, gw, Hg = outputs(xobs, Xobs, phi, DE)
    Tobs = jax.vmap(lambda X: tmat(X, DE))(Xobs)
    Gg = jnp.einsum("jak,jab,jbl->jkl", Tobs, Hg, Tobs)
    c, c1 = m.c_fn(d, y, lsig), m.c1_fn(d, y, lsig)
    nuc = xadjoint(xpre, phi, scatter((c[:, None] * gw[:, :NX])[:, None, :], obs_idx))
    C = pair_quadratures(xpre, Xpre, phi, nuc, DE)[0] + jnp.einsum("j,jkl->kl", c, Gg)
    H = jnp.einsum("j,jk,jl->kl", c1, a, a) + C - m.omega_inv(lom)
    nuc = nuc[:, 0]

    def obs_fun(w, X, yb, ab):
        return yb * gout(w) + ab @ (jax.grad(gout)(w) @ tmat(X, DE))

    def one(k):
        ybar = c1 * a[:, k]
        abar = c[:, None] * EYE[k, :Q][None, :]
        gobs = jax.vmap(lambda x, X, yb, ab: jax.grad(obs_fun)(jnp.concatenate([x, phi]), X, yb, ab))(
            xobs, Xobs, ybar, abar)
        jx = scatter(gobs[:, :NX], obs_idx)
        col = jnp.zeros((N, Q, NX)).at[:, k, :].set(nuc)

        def body(nux, xs):
            x, X, nS, jmp = xs
            nux = nux + jmp
            w = jnp.concatenate([x, phi])
            gw_ = jax.grad(lambda w: nux @ step(w)
                           + jnp.sum(nS.T * (jax.jacfwd(step)(w) @ tmat(X, DE))))(w)
            return gw_[:NX], nux
        _, traj = jax.lax.scan(body, jnp.zeros(NX), (xpre, Xpre, col, jx), reverse=True)
        return traj
    return H, jnp.stack([one(k) for k in range(Q)], axis=1)


def main():
    case, fit = load_case()
    ctx = case.ctx
    res = {}

    # (a) rho identity under the full Laplacian method
    lap = jax.jit(lambda b, e, d: laplace_lean(ctx.obs_idx, b, e, d))
    srw = jax.jit(lambda b, e, d: score_row_adjoints(ctx.obs_idx, b, e, d))
    res["laplace_rho_identity_max_scaled"] = {}
    for label, shift in (("off_optimum", 0.1), ("at_estimates", 0.0)):
        b = jnp.asarray(fit["laplace_b"]) + shift
        modes = case.modes(b, fit["laplace_modes"], tol=1e-12)
        worst = 0.0
        for i in range(len(case.y)):
            eta = jnp.asarray(modes[i])
            rho = lap(b, eta, case.y[i])["rho"]
            H, w = srw(b, eta, case.y[i])
            w_from_rho = -jnp.einsum("kl,nli->nki", H, rho)
            worst = max(worst, float(jnp.max(jnp.abs(w_from_rho - w)) / jnp.max(jnp.abs(w))))
        res["laplace_rho_identity_max_scaled"][label] = worst
        print("rho identity", label, worst, flush=True)

    # (b) objective at a perturbed mode: plain l + pi against the Lagrangian
    rng = np.random.default_rng(20261210)
    res["objective_error_at_inexact_mode"] = {}
    for fam, fn in (("focei", focei_lean), ("laplace", laplace_lean)):
        f = jax.jit(lambda b, e, d, fn=fn: fn(ctx.obs_idx, b, e, d))

        def score(b, eta, d):
            _, lsig, lom = m.unpack(b)
            phi = m.phi_of(b, eta)
            _, _, xpost, Xpost = forward(phi, DE)
            y, a, _, _ = outputs(xpost[ctx.obs_idx], Xpost[ctx.obs_idx], phi, DE)
            return m.grad_eta_l(y, a, eta, d, lsig, lom)
        sc = jax.jit(score)
        b = jnp.asarray(fit[f"{fam}_b"])
        modes = case.modes(b, fit[f"{fam}_modes"], tol=1e-12)
        dirs = [rng.standard_normal(Q) for _ in range(len(case.y))]
        exact = [float(f(b, jnp.asarray(modes[i]), case.y[i])["value"]) for i in range(len(case.y))]
        rows = []
        for eps in (1e-2, 1e-3, 1e-4, 1e-5):
            e_plain, e_lag = 0.0, 0.0
            for i in range(len(case.y)):
                eta = jnp.asarray(modes[i]) + eps * dirs[i] / np.linalg.norm(dirs[i])
                out = f(b, eta, case.y[i])
                lag = float(out["value"] - out["lam"] @ sc(b, eta, case.y[i]))
                e_plain = max(e_plain, abs(float(out["value"]) - exact[i]))
                e_lag = max(e_lag, abs(lag - exact[i]))
            rows.append({"delta": eps, "plain": e_plain, "lagrangian": e_lag})
            print(fam, eps, e_plain, e_lag, flush=True)
        res["objective_error_at_inexact_mode"][fam] = rows

    (HERE.parent / "shortcuts-results" / "warmstart_lagrangian.json").write_text(json.dumps(res, indent=2))


if __name__ == "__main__":
    main()
```
