## Supplementary material for "Efficient adjoint contraction of higher-order sensitivities for the Laplacian population likelihood family": Online Resource 1: README.md

# Adjoint-contraction analysis

This folder contains the numerical verification of the manuscript *Efficient adjoint contraction of higher-order sensitivities for the Laplacian population likelihood family* (Online Resource 1), and the script that draws Fig. 3.

## Case example

The case example is the bundled two-compartment oral dataset `twocmt_oral.csv`: 30
subjects, six samples each over 24 h, one 100-unit dose. These are the data of the
companion paper on the observed information (reference 5 of the manuscript). The dataset was simulated with `sim_twocmt.R`
(R, rxode2, fixed seed).

The model is solved as an ordinary differential equation by the fourth-order Runge–Kutta
method with a fixed step of 0.025 h. It is written in the individual parameters
φ = (log CL, log Vc, log KA, log Q, log Vp). Random effects are mu-referenced on the first
three (q = 3), and Q and Vp are typical values only (p = 2). The residual error is
proportional. Every derivative is the exact derivative of this discretization and its
discrete adjoint, so the checks agree to round-off.

All scripts use JAX in 64-bit arithmetic with single-threaded XLA. Run them from the
folder into which Online Resource 1 was extracted, the folder that contains `analysis/`.

## Scripts and outputs

| Script | Checks | Writes (`shortcuts-results/`) |
|---|---|---|
| `shortcuts_twocmt.py` | Fits the data by the full Laplacian method and FOCEI. Checks the gradient off the optimum against Richardson-extrapolated central differences of the reconverged objective, the observed information at the estimates against the direct construction of the companion manuscript and against differences of the exact gradient, and the standard errors. | `fit.npz`, `estimates.csv`, `summary.json` |
| `check_sensitivity_adjoint.py` | The mu score (18) for every subject. The sensitivity-adjoint contraction (A14) against automatic differentiation. The observed information end to end by the information loop of Algorithm 1 against the direct construction. | `sensitivity_adjoint_check.json` |
| `first_order/lean_gradient.py` | The gradient of FOCEI and of the full Laplacian method from first-order random-effect sensitivities, adjoint states and quadratures (Algorithm 1, gradient loop), with the mu-referenced components from the mu score, against forward random-effect sensitivities of order r + 1 and one backward sweep, for every subject, at and off the estimates. | `first_order_gradient.json` |
| `first_order/laplace_info_reduced.py` | The observed information of the full Laplacian method over the extended system (Appendix 9) against the direct construction. | `first_order_laplace_information.json` |
| `first_order/warmstart_lagrangian.py` | (a) The identity w_k = −Σ_l H_kl ρ_l between the row adjoints of the mode derivative and the log-determinant adjoints of the full Laplacian method, by integrating both. (b) The error of the objective at an inexact mode: first order in the mode error for l + π, second order for the Lagrangian (11). | `warmstart_lagrangian.json` |
| `first_order/foce_population_prediction.py` | FOCE with the residual variance at the population prediction. Checks the gradient and observed information against automatic differentiation through the mode and against differences of the reconverged objective. | `foce_population_prediction.json` |
| `first_order/event_times.py` | The jump map for parameter-dependent event times (Appendix 7), on a one-compartment model with nonlinear elimination, a lag time and an estimated infusion duration. The gradient of the full Laplacian method, the gradient and observed information of FOCEI and the inner second derivatives against derivatives of a separate solution whose event times move. The differences are the discretization error and fall by a factor of about 16 when the step is halved. | `event_times.json` |
| `first_order/counts.py` | The count formulas (23)–(27) against brute-force enumeration of the sensitivity systems. | `first_order/counts.json` |
| `figure_scaling.py` | Draws Fig. 3 from the count formulas. | `figures/fig_scaling.pdf` |

`shortcuts-results/hessian_paper_estimates.csv` holds the standard errors of the
closed-form analysis of the companion manuscript, for comparison.

## Running

```powershell
uv run --no-project --with jax==0.12.1 --with numpy==2.5.5 --with scipy==1.18.1 python analysis/shortcuts_twocmt.py
uv run --no-project --with jax==0.12.1 --with numpy==2.5.5 --with scipy==1.18.1 python analysis/check_sensitivity_adjoint.py
uv run --no-project --with jax==0.12.1 --with numpy==2.5.5 --with scipy==1.18.1 python analysis/first_order/lean_gradient.py
uv run --no-project --with jax==0.12.1 --with numpy==2.5.5 --with scipy==1.18.1 python analysis/first_order/laplace_info_reduced.py
uv run --no-project --with jax==0.12.1 --with numpy==2.5.5 --with scipy==1.18.1 python analysis/first_order/warmstart_lagrangian.py
uv run --no-project --with jax==0.12.1 --with numpy==2.5.5 --with scipy==1.18.1 python analysis/first_order/foce_population_prediction.py
uv run --no-project --with jax==0.12.1 --with numpy==2.5.5 python analysis/first_order/event_times.py 50 analysis/shortcuts-results/event_times.json
python analysis/first_order/counts.py
uv run --no-project --with matplotlib python analysis/figure_scaling.py figures --sharey
```

`shortcuts_twocmt.py` must run first, because the other scripts except `event_times.py` and
`counts.py` read its fit (`fit.npz`). `shortcuts_run.log` records the console output of the reported run.

The reported results were reproduced in a clean copy of this folder with Python 3.13.15, JAX 0.12.1,
NumPy 2.5.5 and SciPy 1.18.1 on Windows 11. The whole set takes about 16 minutes on a laptop. Other versions or
processors can change the differences at round-off level.

The manuscript reads the numbers it reports from these files when it is rendered. The
numbers of sensitivity equations (Table 1, Results) follow from the count formulas and
are computed in the manuscript itself.

## Results of the reported run

| Check | Largest scaled difference |
|---|---|
| ρ identity, full Laplacian method, every subject | 8.0e-15 at the estimates, 5.7e-15 off the optimum |
| Objective error at a mode error of 1e-3, 1e-4, 1e-5 (full Laplacian method), plain l + π | 3.8e-3, 3.7e-4, 3.7e-5 |
| Same, Lagrangian | 2.5e-4, 2.5e-6, 2.5e-8 |

The other results are reported in Appendix 10 of the manuscript, which reads them from
`shortcuts-results/`.

The differences in Appendix 10 are the larger of the full Laplacian method and FOCEI,
except for the event times, where the value is the largest over the two gradients and the
FOCEI observed information. They are scaled as follows.

| Check | Scaled by |
|---|---|
| Adjoint gradient against forward random-effect sensitivities of order r+1 and one backward sweep | Largest component-wise sum of absolute subject contributions |
| Sweep-based gradient against central differences of the reconverged objective | Largest absolute component of the gradient |
| Population Hessian against the forward construction | Largest absolute entry |
| Event times (one-compartment model with nonlinear elimination) | Largest absolute entry of the reference |

The two-compartment checks use a fixed-step discretization and its discrete adjoint.

## Scope

The scripts are specific to the bundled design (one oral dose) and the scalar
proportional error model. They verify the identities of the manuscript on that case.
They are not a general estimation tool. The implementation for general models is in the
R package nlmixr2.

## Licence

The code in this folder is released under the MIT licence (`LICENSE`).
