## Supplementary material for "Efficient adjoint contraction of higher-order sensitivities for the Laplacian population likelihood family": Online Resource 1: shortcuts_twocmt.py

```
"""Exact gradient and observed information of the Laplacian family; JAX, 64 bit.

Run: uv run --no-project --with jax --with scipy python analysis/shortcuts_twocmt.py

Two-compartment oral ODE model of twocmt_oral.csv, solved by fixed-step RK4. The
ODE sees only the individual parameters phi = (log CL, log Vc, log KA, log Q,
log Vp), with random effects mu-referenced on the first three.

Engine. Sensitivities are stored as symmetric multi-index blocks (each distinct
derivative once) and propagated through the RK4 step by Faa di Bruno, which is
the exact derivative of the discrete map. The reverse sweep is the explicit
discrete adjoint over stored pre-step states.

Efficient construction (r = highest eta-order the scalar Lambda reads: FOCEI 1,
Laplace 2):
  gradient    forward eta-block B_2 (exact H for the adjoint); one reverse sweep
              over B_r with seeds dLambda/dJ; Laplace: a first sweep over B_2
              gives d(pi)/d(eta). phi-quadratures give every structural theta.
  information forward eta-block B_{r+1}, stored; tangents of B_r only for phi
              without eta; eta-spanned directions are slices of B_{r+1};
              second-order adjoint sweeps over B_r per phi-direction; Omega and
              sigma change only the seeds.
Comparators on the same engine: direct (mode derivative; forward sensitivities
in every theta direction), adjoint only, phi-space forward tangents, third-order
eta forward (Laplace), and the third/fourth-order forward construction of the
companion paper on the observed information (reference 5 of the manuscript).
"""

import csv
import hashlib
import itertools
import json
import math
import os
from pathlib import Path
import time

os.environ.setdefault("XLA_FLAGS", "--xla_cpu_multi_thread_eigen=false "
                      "intra_op_parallelism_threads=1")

import jax
import jax.numpy as jnp
import numpy as np
import scipy
from scipy.optimize import minimize

jax.config.update("jax_enable_x64", True)
tmap = jax.tree_util.tree_map
ROOT = Path(__file__).resolve().parent
OUT = ROOT / "shortcuts-results"
NAMES = ["tvcl", "tvvc", "tvka", "tvq", "tvvp", "sigma(prop.sd)",
         "omega2_CL", "omega2_VC", "omega2_KA"]
Q = 3                # random effects on log CL, log Vc, log KA (phi_eta = unit)
STEP = 0.025         # RK4 step (h); observation times lie on the grid
N_STEPS = 960
DOSE = 100.0
R_ORDER = {"focei": 1, "laplace": 2}


# ---------------------------------------------------------------- model in phi

def rhs(x, phi):
    cl, vc, ka, q, vp = jnp.exp(phi[:5])
    a, c, p = x
    return jnp.stack([-ka * a, ka * a - (cl + q) / vc * c + q / vp * p,
                      q / vc * c - q / vp * p])


def output(x, phi):
    return x[1] / jnp.exp(phi[1])


def unpack(b):
    """Internal b = [s(5), log sigma, log omega2(Q)]."""
    return b[:5], b[5], b[6:6 + Q]


def phi_of(b, eta):
    return b[:5].at[:Q].add(eta)


# ---------------------------------------------------------------- symmetric engine

class Jets:
    """Derivative blocks up to `order` in the phi-directions `dirs`; the first Q
    positions are the eta-spanned directions. At most `max_free` positions of a
    multi-index may be directions not spanned by eta."""

    def __init__(self, dirs, order, max_free=None):
        self.dirs = np.asarray(dirs, int)
        self.order = order
        n = len(dirs)
        self.mi = {0: [()]}
        for k in range(1, order + 1):
            self.mi[k] = [a for a in itertools.combinations_with_replacement(range(n), k)
                          if max_free is None or sum(i >= Q for i in a) <= max_free]
        self.pos = {a: i for k in self.mi for i, a in enumerate(self.mi[k])}
        self.tab = {}
        for k in range(1, order + 1):
            m = len(self.mi[k])
            subsets = [S for j in range(1, k + 1) for S in itertools.combinations(range(k), j)]
            ids = np.array([[self.pos[tuple(sorted(a[i] for i in S))] for S in subsets]
                            for a in self.mi[k]], int).reshape(m, len(subsets))
            pos = np.array(self.mi[k], int).reshape(m, k)
            fact = np.array([np.prod([math.factorial(c) for c in np.unique(a, return_counts=True)[1]])
                             for a in self.mi[k]], float)
            self.tab[k] = (subsets, ids, self.dirs[pos], pos, fact)

    def zeros(self, lead=()):
        return [jnp.zeros(lead + (3,))] + [jnp.zeros(lead + (3, len(self.mi[k])))
                                          for k in range(1, self.order + 1)]

    def lift(self, fun, Z, phi):
        """Blocks of fun(x(p), p) from the state blocks Z (Faa di Bruno by nested jvp)."""
        out = [fun(Z[0], phi)]
        for k in range(1, self.order + 1):
            subsets, ids, dphi, _, _ = self.tab[k]
            if ids.shape[0] == 0:
                out.append(jnp.zeros(jnp.shape(out[0]) + (0,)))
                continue
            G = jnp.stack([Z[len(S)][:, ids[:, j]] for j, S in enumerate(subsets)])  # (nS, nx, M)
            G = jnp.moveaxis(G, 2, 0)

            def one(Gm, dm, k=k, subsets=subsets):
                def h(eps):
                    x = Z[0] + sum(jnp.prod(eps[np.array(S)]) * Gm[j] for j, S in enumerate(subsets))
                    return fun(x, phi.at[dm].add(eps))
                f = h
                for i in range(k):
                    f = (lambda f, e: lambda eps: jax.jvp(f, (eps,), (e,))[1])(
                        f, jnp.zeros(k).at[i].set(1.0))
                return f(jnp.zeros(k))
            out.append(jax.vmap(one, out_axes=-1)(G, jnp.asarray(dphi)))
        return out

    def rk4(self, Z, t, phi):
        def F(Z, t):
            return self.lift(rhs, Z, phi)
        add = lambda Z, K, c: tmap(lambda z, k: z + c * k, Z, K)
        k1 = F(Z, t)
        k2 = F(add(Z, k1, STEP / 2), t + STEP / 2)
        k3 = F(add(Z, k2, STEP / 2), t + STEP / 2)
        k4 = F(add(Z, k3, STEP), t + STEP)
        return tmap(lambda z, a, b, c, d: z + STEP / 6 * (a + 2 * b + 2 * c + d), Z, k1, k2, k3, k4)

    def initial(self):
        Z = self.zeros()
        Z[0] = jnp.array([DOSE, 0.0, 0.0])
        return Z

    def forward_store(self, phi, obs_idx):
        """Pre-step states of every step and post-step states at the observations."""
        def body(Z, t):
            return self.rk4(Z, t, phi), Z
        Zend, Zpre = jax.lax.scan(body, self.initial(), STEP * jnp.arange(N_STEPS))
        Zobs = tmap(lambda pre, end: jnp.concatenate([pre[1:], end[None]])[obs_idx], Zpre, Zend)
        return Zpre, Zobs

    def forward_obs(self, phi, slot, n_obs):
        """Post-step states at the observations only (no trajectory stored)."""
        def body(n, carry):
            Z, buf = carry
            Z = self.rk4(Z, STEP * n, phi)
            sl = slot[n]
            buf = jax.lax.cond(sl >= 0, lambda: tmap(lambda bb, z: bb.at[sl].set(z), buf, Z),
                               lambda: buf)
            return Z, buf
        return jax.lax.fori_loop(0, N_STEPS, body, (self.initial(), self.zeros((n_obs,))))[1]

    def outputs(self, Zobs, phi):
        return jax.vmap(lambda Z: self.lift(output, Z, phi))(Zobs)

    def reverse(self, Zpre, Zobs, seeds, phi, obs_idx):
        """sum_j seeds_j . d(output blocks at obs j)/d(phi): discrete adjoint."""
        def jump(Zo, s):
            return jax.vjp(lambda Z, p: self.lift(output, Z, p), Zo, phi)[1](s)
        Zb, pb = jax.vmap(jump)(Zobs, seeds)
        jumps = tmap(lambda zb: jnp.zeros((N_STEPS,) + zb.shape[1:]).at[obs_idx].set(zb), Zb)

        def body(carry, xs):
            lam, acc = carry
            Zp, jmp, t = xs
            lam = tmap(jnp.add, lam, jmp)
            lam, pbar = jax.vjp(lambda Z, p: self.rk4(Z, t, p), Zp, phi)[1](lam)
            return (lam, acc + pbar), None
        (_, acc), _ = jax.lax.scan(body, (self.zeros(), jnp.zeros_like(phi)),
                                   (Zpre, jumps, STEP * jnp.arange(N_STEPS)), reverse=True)
        return acc + pb.sum(axis=0)


ETA = list(range(Q))


def dense(eng, Y, upto):
    """(y, a, A, T)[:upto+1] from output blocks of an eta-only engine."""
    res = [Y[0]]
    for k in range(1, upto + 1):
        idx = np.empty((Q,) * k, int)
        for i in itertools.product(range(Q), repeat=k):
            idx[i] = eng.pos[tuple(sorted(i))]
        res.append(Y[k][..., idx])
    return tuple(res)


def block_seeds(eng, Y, upto, seed_dense):
    return jax.vjp(lambda Yr: dense(eng, Yr, upto), list(Y[:upto + 1]))[1](tuple(seed_dense))[0]


def up_slices(eng_lo, eng_hi, k):
    """Indices that give the eta_k-tangent of eng_lo blocks as slices of eng_hi blocks."""
    return [np.array([eng_hi.pos[tuple(sorted(a + (k,)))] for a in eng_lo.mi[j]], int)
            for j in range(eng_lo.order + 1)]


def eta_tangent(Zhi, ups):
    return [Zhi[1][..., ups[0][0]]] + [Zhi[j + 1][..., ups[j]] for j in range(1, len(ups))]


# ---------------------------------------------------------------- closed-form kernel

def resid_var(yhat, lsig):
    return jnp.exp(2 * lsig) * yhat**2


def l_obs(d, yhat, lsig):
    r = resid_var(yhat, lsig)
    return -0.5 * ((d - yhat)**2 / r + jnp.log(2 * jnp.pi * r))


_c = jax.grad(l_obs, argnums=1)
c_fn = jax.vmap(_c, in_axes=(0, 0, None))
c1_fn = jax.vmap(jax.grad(_c, argnums=1), in_axes=(0, 0, None))
r1_fn = jax.vmap(jax.grad(resid_var, argnums=0), in_axes=(0, None))


def omega_inv(lom):
    return jnp.diag(jnp.exp(-lom))


def l_i(y, eta, d, lsig, lom):
    return (jnp.sum(l_obs(d, y, lsig)) - 0.5 * eta @ omega_inv(lom) @ eta
            - 0.5 * jnp.sum(lom) - 0.5 * Q * jnp.log(2 * jnp.pi))


def grad_eta_l(y, a, eta, d, lsig, lom):
    return a.T @ c_fn(d, y, lsig) - omega_inv(lom) @ eta


def H_exact(y, a, A, d, lsig, lom):
    c, c1 = c_fn(d, y, lsig), c1_fn(d, y, lsig)
    return jnp.einsum("j,jk,jl->kl", c1, a, a) + jnp.einsum("j,jkl->kl", c, A) - omega_inv(lom)


def H_focei(y, a, d, lsig, lom):
    r, r1 = resid_var(y, lsig), r1_fn(y, lsig)
    v = 1.0 / r + 0.5 * (r1 / r)**2
    return -jnp.einsum("j,jk,jl->kl", v, a, a) - omega_inv(lom)


def penalty(m):
    return -0.5 * jnp.linalg.slogdet(-m / (2 * jnp.pi))[1]


def pi_of(fam, J, d, lsig, lom):
    if fam == "laplace":
        return penalty(H_exact(J[0], J[1], J[2], d, lsig, lom))
    return penalty(H_focei(J[0], J[1], d, lsig, lom))


def Lambda(fam, J, eta, d, lsig, lom, lam):
    return (l_i(J[0], eta, d, lsig, lom) + pi_of(fam, J, d, lsig, lom)
            - lam @ grad_eta_l(J[0], J[1], eta, d, lsig, lom))


def grad_pi_shift(fam, J, d, lsig, lom):
    """d(pi)/d(eta) from the jets one order up."""
    r = R_ORDER[fam]
    Jr, Jup = J[:r + 1], J[1:r + 2]
    return jnp.stack([jax.jvp(lambda *x: pi_of(fam, x, d, lsig, lom), Jr,
                              tuple(t[..., k] for t in Jup))[1] for k in range(Q)])


# ---------------------------------------------------------------- subject routines

class Ctx:
    """Engines and index tables for one design."""

    def __init__(self, obs_idx):
        self.obs_idx = jnp.asarray(obs_idx)
        self.n_obs = len(obs_idx)
        slot = -np.ones(N_STEPS, int)
        slot[np.asarray(obs_idx)] = np.arange(len(obs_idx))
        self.slot = jnp.asarray(slot)
        self.E = {k: Jets(ETA, k) for k in (1, 2, 3)}
        self.ups = {(r, k): up_slices(self.E[r], self.E[r + 1], k) for r in (1, 2) for k in range(Q)}
        self.nonmu = list(range(Q, 5))                # phi without eta
        struct = list(range(5))
        self.direct = {r: Jets(ETA + struct, r + 1, max_free=1) for r in (1, 2)}
        self.phis = {r: Jets(ETA + self.nonmu, r + 1, max_free=1) for r in (1, 2)}
        self.info_direct = {r: Jets(ETA + struct, r + 2, max_free=2) for r in (1, 2)}


def assemble(g_s, g_lsig, g_lom):
    return jnp.concatenate([g_s, jnp.stack([g_lsig]), g_lom])


def subject_grad_lean(ctx, fam, b, eta, d, third=False):
    """Gradient: forward eta-block, adjoint solve, reverse sweep(s) in phi."""
    _, lsig, lom = unpack(b)
    phi = phi_of(b, eta)
    r = R_ORDER[fam]
    base = ctx.E[3] if third else ctx.E[2]
    Zpre, Zobs = base.forward_store(phi, ctx.obs_idx)
    Y = base.outputs(Zobs, phi)
    J = dense(base, Y, base.order)
    H = H_exact(J[0], J[1], J[2], d, lsig, lom)
    if fam == "laplace" and not third:
        # Log-determinant derivative by a first sweep over the second-order block.
        seed = jax.grad(lambda Jr: pi_of(fam, Jr, d, lsig, lom))(J[:3])
        gpi = base.reverse(Zpre, Zobs, block_seeds(base, Y, 2, seed), phi, ctx.obs_idx)[:Q]
    else:
        gpi = grad_pi_shift(fam, J, d, lsig, lom)
    lam = jnp.linalg.solve(H, gpi)
    Jr = J[:r + 1]
    value = l_i(J[0], eta, d, lsig, lom) + pi_of(fam, Jr, d, lsig, lom)
    seed, g_lsig, g_lom = jax.grad(lambda Jr, ls, lo: Lambda(fam, Jr, eta, d, ls, lo, lam),
                                   argnums=(0, 1, 2))(Jr, lsig, lom)
    eng = ctx.E[r]
    Zr = (Zpre[:r + 1], Zobs[:r + 1])
    pbar = eng.reverse(*Zr, block_seeds(base, Y, r, seed), phi, ctx.obs_idx)
    return value, assemble(pbar[:5], g_lsig, g_lom)   # theta -> phi: identity


def surrogate(eng, Y):
    """Taylor polynomial y(delta) over the engine directions (exact to its order)."""
    def y(delta):
        val = Y[0]
        for k in range(1, eng.order + 1):
            _, _, _, pos, fact = eng.tab[k]
            if pos.shape[0]:
                val = val + Y[k] @ (jnp.prod(delta[pos], axis=1) / fact)
        return val
    return y


def jets_at(y, delta, upto):
    """(y, a, A)[:upto+1] at delta, by differentiating the surrogate in eta."""
    f0 = lambda de: y(jnp.concatenate([de, delta[Q:]]))
    de = delta[:Q]
    res = [f0(de)]
    if upto >= 1:
        res.append(jax.jacfwd(f0)(de))
    if upto >= 2:
        res.append(jax.jacfwd(jax.jacfwd(f0))(de))
    return tuple(res)


def subject_grad_forward(ctx, fam, scheme, b, eta, d):
    """Forward-sensitivity comparators: direct (D), adjoint only (A), phi-space (M)."""
    _, lsig, lom = unpack(b)
    phi = phi_of(b, eta)
    r = R_ORDER[fam]
    eng = ctx.phis[r] if scheme == "phi" else ctx.direct[r]
    y = surrogate(eng, eng.outputs(eng.forward_obs(phi, ctx.slot, ctx.n_obs), phi))
    z0 = jnp.zeros(len(eng.dirs))
    J = lambda delta: jets_at(y, delta, r)
    J0 = J(z0)
    Jf = jets_at(y, z0, 2)
    H = H_exact(Jf[0], Jf[1], Jf[2], d, lsig, lom)
    at_t = lambda dt: jnp.concatenate([z0[:Q], dt])
    gpi = jax.grad(lambda de: pi_of(fam, J(jnp.concatenate([de, z0[Q:]])), d, lsig, lom))(z0[:Q])
    value = l_i(J0[0], eta, d, lsig, lom) + pi_of(fam, J0, d, lsig, lom)
    if scheme == "direct":
        F = lambda dt: (l_i(J(at_t(dt))[0], eta, d, lsig, lom)
                        + pi_of(fam, J(at_t(dt)), d, lsig, lom))
        gl = lambda dt: grad_eta_l(*J(at_t(dt))[:2], eta, d, lsig, lom)
        dmode = -jnp.linalg.solve(H, jax.jacfwd(gl)(z0[Q:]))
        g_t = jax.grad(F)(z0[Q:]) + gpi @ dmode
        stat = lambda ls, lo: l_i(J0[0], eta, d, ls, lo) + pi_of(fam, J0, d, ls, lo)
        dls, dlo = jax.grad(stat, argnums=(0, 1))(lsig, lom)
        mls, mlo = jax.jacfwd(lambda ls, lo: grad_eta_l(J0[0], J0[1], eta, d, ls, lo),
                              argnums=(0, 1))(lsig, lom)
        g_lsig = dls - gpi @ jnp.linalg.solve(H, mls)
        g_lom = dlo - gpi @ jnp.linalg.solve(H, mlo)
        return value, assemble(g_t[:5], g_lsig, g_lom)
    lam = jnp.linalg.solve(H, gpi)
    seed, g_lsig, g_lom = jax.grad(lambda Jr, ls, lo: Lambda(fam, Jr, eta, d, ls, lo, lam),
                                   argnums=(0, 1, 2))(J0, lsig, lom)
    g = jax.grad(lambda delta: sum(jnp.sum(s * t) for s, t in zip(seed, J(delta))))(z0)
    if scheme == "adjoint":                           # every structural direction forward
        return value, assemble(g[Q:Q + 5], g_lsig, g_lom)
    # phi-space: eta-spanned phi from the eta directions, the rest forward
    return value, assemble(g[:5], g_lsig, g_lom)


def subject_info_lean(ctx, fam, b, eta, d):
    """Observed information by the fixed-adjoint Lagrangian, per phi-direction."""
    _, lsig, lom = unpack(b)
    phi = phi_of(b, eta)
    r = R_ORDER[fam]
    hi, eng = ctx.E[r + 1], ctx.E[r]
    Zpre_h, Zobs_h = hi.forward_store(phi, ctx.obs_idx)
    Jh = dense(hi, hi.outputs(Zobs_h, phi), r + 1)
    H = H_exact(Jh[0], Jh[1], Jh[2], d, lsig, lom)
    lam = jnp.linalg.solve(H, grad_pi_shift(fam, Jh, d, lsig, lom))
    Zpre, Zobs = Zpre_h[:r + 1], Zobs_h[:r + 1]

    def G(Zp, Zo, e, ls, lo, ph):
        """d(Lambda)/d(phi) through the jets, explicit d/d(sigma, Omega, eta)."""
        Y = eng.outputs(Zo, ph)
        Jr = dense(eng, Y, r)
        seed, gls, glo, ge = jax.grad(lambda Jr, ls, lo, e: Lambda(fam, Jr, e, d, ls, lo, lam),
                                      argnums=(0, 1, 2, 3))(Jr, ls, lo, e)
        pbar = eng.reverse(Zp, Zo, block_seeds(eng, Y, r, seed), ph, ctx.obs_idx)
        return pbar, gls, glo, ge

    n_phi = 5
    dirs = jnp.eye(n_phi)[np.array(ETA + ctx.nonmu)]
    # tangents of the r-block: eta-spanned phi as slices, the rest by tangent solves
    t_nm = jax.vmap(lambda e: jax.jvp(lambda ph: eng.forward_store(ph, ctx.obs_idx),
                                      (phi,), (e,))[1])(dirs[Q:])
    sl = [(eta_tangent(Zpre_h, ctx.ups[(r, k)]), eta_tangent(Zobs_h, ctx.ups[(r, k)]))
          for k in range(Q)]
    Tpre = tmap(lambda *x: jnp.concatenate([jnp.stack(x[:Q]), x[Q]]), *[s[0] for s in sl], t_nm[0])
    Tobs = tmap(lambda *x: jnp.concatenate([jnp.stack(x[:Q]), x[Q]]), *[s[1] for s in sl], t_nm[1])
    zq, zs = jnp.zeros(Q), jnp.zeros(())
    prim = (Zpre, Zobs, eta, lsig, lom, phi)
    basis = jax.vmap(lambda tp, to, dp: jax.jvp(G, prim, (tp, to, zq, zs, zq, dp))[1])(Tpre, Tobs, dirs)
    Gk = lambda e, ls, lo: G(Zpre, Zobs, e, ls, lo, phi)
    k_eta = jax.vmap(lambda v: jax.jvp(Gk, (eta, lsig, lom), (v, zs, zq))[1])(jnp.eye(Q))
    k_ls = jax.jvp(Gk, (eta, lsig, lom), (zq, jnp.ones(()), zq))[1]
    k_lo = jax.vmap(lambda v: jax.jvp(Gk, (eta, lsig, lom), (zq, zs, v))[1])(jnp.eye(Q))
    k_stat = tmap(lambda a, c: jnp.concatenate([a[None], c]), k_ls, k_lo)

    # M = d_theta grad_eta l (Q x nb) and the first mode derivative D
    Y1 = dense(eng, eng.outputs(Zobs, phi), 1)
    gl = lambda y, a, ls, lo: grad_eta_l(y, a, eta, d, ls, lo)

    def gl_dir(to, dp):
        Jd = jax.jvp(lambda Zo, ph: dense(eng, eng.outputs(Zo, ph), 1), (Zobs, phi), (to, dp))[1]
        return jax.jvp(lambda y, a: gl(y, a, lsig, lom), Y1, Jd)[1]
    M_phi = jax.vmap(gl_dir)(Tobs, dirs).T
    nb, n_ode = 6 + Q, Q + len(ctx.nonmu)
    Pt = np.zeros((n_ode, nb))                      # theta -> phi over the ODE basis
    for j in range(5):
        Pt[j if j < Q else Q + ctx.nonmu.index(j), j] = 1.0
    Pt = jnp.asarray(Pt)
    S = np.zeros((1 + Q, nb)); S[0, 5] = 1.0; S[1:, 6:6 + Q] = np.eye(Q)
    S = jnp.asarray(S)
    M = M_phi @ Pt + jnp.concatenate([jax.jacfwd(lambda ls: gl(*Y1, ls, lom))(lsig)[:, None],
                                      jax.jacfwd(lambda lo: gl(*Y1, lsig, lo))(lom)], 1) @ S
    D = -jnp.linalg.solve(H, M)
    C_ode = Pt.at[:Q].add(D)                         # direction (v, Dv) over the ODE basis
    comb = lambda i: (jnp.einsum("ic,i...->c...", C_ode, basis[i])
                      + jnp.einsum("kc,k...->c...", D, k_eta[i])
                      + jnp.einsum("sc,s...->c...", S, k_stat[i]))
    Tp, Tls, Tlo, Te = (comb(i) for i in range(4))
    t_theta = jnp.concatenate([Tp[:, :5], Tls[:, None], Tlo], axis=1).T
    Hb = t_theta + D.T @ (Tp[:, :Q] + Te).T
    return 0.5 * (Hb + Hb.T)


def subject_info_direct(ctx, fam, b, eta, d):
    """Observed-information manuscript: first and second mode derivatives and
    third/fourth-order forward sensitivities in all directions (eta, theta)."""
    _, lsig, lom = unpack(b)
    phi = phi_of(b, eta)
    r = R_ORDER[fam]
    eng = ctx.info_direct[r]
    y = surrogate(eng, eng.outputs(eng.forward_obs(phi, ctx.slot, ctx.n_obs), phi))
    n = len(eng.dirs)

    def l_z(z):
        dl = z[:n]
        return l_i(y(dl), eta + dl[:Q], d, lsig + z[n], lom + z[n + 1:])

    def pi_z(z):
        dl = z[:n]
        return pi_of(fam, jets_at(y, dl, r), d, lsig + z[n], lom + z[n + 1:])

    z = jnp.zeros(n + 1 + Q)
    hl = jax.hessian(l_z)(z)
    third = jax.jacfwd(jax.jacfwd(lambda zz: jax.grad(l_z)(zz)[:Q]))(z)
    pg, ph = jax.grad(pi_z)(z), jax.hessian(pi_z)(z)
    nb = z.shape[0] - Q
    mode1 = -jnp.linalg.solve(hl[:Q, :Q], hl[:Q, Q:])
    A = jnp.concatenate([mode1, jnp.eye(nb)])
    rhs_ = jnp.einsum("iab,am,bn->imn", third, A, A)
    mode2 = -jnp.linalg.solve(hl[:Q, :Q], rhs_.reshape(Q, -1)).reshape(Q, nb, nb)
    Hz = hl[Q:, Q:] + hl[Q:, :Q] @ mode1 + A.T @ ph @ A + jnp.einsum("i,imn->mn", pg[:Q], mode2)
    return Hz


def batch(fn, ctx):
    f = jax.vmap(lambda b, e, d: fn(ctx, b, e, d), in_axes=(None, 0, 0))
    return jax.jit(lambda b, e, y: tmap(lambda x: x.sum(axis=0), f(b, e, y)))


# ---------------------------------------------------------------- data, modes, objective

class Case:
    def __init__(self):
        with (ROOT / "twocmt_oral.csv").open() as f:
            rows = list(csv.DictReader(f))
        ids = sorted({int(r["ID"]) for r in rows})
        obs = [[r for r in rows if int(r["ID"]) == i and r["EVID"] == "0"] for i in ids]
        times = np.array([[float(r["TIME"]) for r in o] for o in obs])
        doses = [r for r in rows if r["EVID"] != "0"]
        # shortcut: one 100-unit bolus into the depot at t=0 and a common sampling
        # design; extend the RK4 driver before accepting other designs.
        assert len(ids) == 30 and np.all(times == times[0])
        assert all(float(r["AMT"]) == DOSE and float(r["TIME"]) == 0 and r["CMT"] == "1"
                   for r in doses) and len(doses) == 30
        idx = np.round(times[0] / STEP).astype(int) - 1
        assert np.allclose((idx + 1) * STEP, times[0])
        self.y = jnp.asarray([[float(r["DV"]) for r in o] for o in obs])
        self.ctx = ctx = Ctx(idx)
        e2 = ctx.E[2]

        def inner(b, e, d):
            _, ls, lo = unpack(b)
            ph = phi_of(b, e)
            y, a, A = dense(e2, e2.outputs(e2.forward_obs(ph, ctx.slot, ctx.n_obs), ph), 2)
            return l_i(y, e, d, ls, lo), grad_eta_l(y, a, e, d, ls, lo), H_exact(y, a, A, d, ls, lo)
        self.inner = jax.jit(jax.vmap(inner, in_axes=(None, 0, 0)))

        def objective(fam, b, e, d):
            _, ls, lo = unpack(b)
            ph = phi_of(b, e)
            J = dense(e2, e2.outputs(e2.forward_obs(ph, ctx.slot, ctx.n_obs), ph), R_ORDER[fam])
            return l_i(J[0], e, d, ls, lo) + pi_of(fam, J, d, ls, lo)
        self.objective = {f: jax.jit(lambda b, e, y, f=f: jax.vmap(
            lambda e1, d1: objective(f, b, e1, d1))(e, y).sum()) for f in R_ORDER}

    def modes(self, b, start, tol=1e-10):
        """Damped Newton on -l_i with the exact inner Hessian (batched)."""
        eta = np.array(start, copy=True)
        for _ in range(100):
            v, g, h = map(np.asarray, self.inner(b, jnp.asarray(eta), self.y))
            if np.max(np.abs(g)) < tol:
                return eta
            eig, vec = np.linalg.eigh(-h)
            reg = np.einsum("nik,nk,njk->nij", vec, np.maximum(eig, 1e-3), vec)
            step = np.linalg.solve(reg, g[..., None])[..., 0]
            done = np.zeros(len(eta), bool)
            for k in range(40):
                cand = eta + step * 2.0**-k
                nv, ng, _ = map(np.asarray, self.inner(b, jnp.asarray(cand), self.y))
                small = (np.max(np.abs(step), 1) < 1e-6) & (
                    np.max(np.abs(ng), 1) < 0.5 * np.max(np.abs(g), 1))
                ok = (~done) & np.isfinite(nv) & (
                    (nv >= v + 1e-4 * np.sum(g * step, 1) * 2.0**-k) | small)
                eta[ok] = cand[ok]
                done |= ok
                if done.all():
                    break
            if not done.all():
                raise RuntimeError("EBE line search failed")
        raise RuntimeError("EBE iteration limit exceeded")


# label: (kind, scheme); "lean" = the construction of the paper
GRADIENT_SCHEMES = {
    "laplace": [("direct", ("forward", "direct")), ("adjoint", ("forward", "adjoint")),
                ("phi", ("forward", "phi")), ("sweep", ("lean3", None)),
                ("logdet_sweep", ("lean", None))],
    "focei": [("direct", ("forward", "direct")), ("adjoint", ("forward", "adjoint")),
              ("phi", ("forward", "phi")), ("sweep", ("lean", None))],
}


def gradient_fn(case, fam, kind, scheme):
    if kind == "forward":
        return batch(lambda c, b, e, d: subject_grad_forward(c, fam, scheme, b, e, d), case.ctx)
    return batch(lambda c, b, e, d: subject_grad_lean(c, fam, b, e, d, kind == "lean3"), case.ctx)


# ---------------------------------------------------------------- experiments

def fit(case, fam):
    grad = gradient_fn(case, fam, "lean", None)
    init = np.r_[np.log([3, 20, 1, 2, 40, 0.1]), np.log([0.09] * 3)]
    warm = np.zeros((30, Q))
    calls = 0

    def objective(b):
        nonlocal warm, calls
        warm = case.modes(jnp.asarray(b), warm)
        v, g = grad(jnp.asarray(b), jnp.asarray(warm), case.y)
        calls += 1
        return -float(v), -np.asarray(g)

    began = time.perf_counter()
    res = minimize(objective, init, jac=True, method="BFGS", options={"gtol": 2e-7, "maxiter": 300})
    seconds = time.perf_counter() - began
    modes = case.modes(jnp.asarray(res.x), warm)
    v, g = grad(jnp.asarray(res.x), jnp.asarray(modes), case.y)
    assert np.max(np.abs(np.asarray(g))) < 2e-5, (res.message, g)
    return {"b": res.x, "modes": modes, "minus2LL": -2 * float(v), "iterations": int(res.nit),
            "evaluations": calls, "seconds": seconds, "message": str(res.message)}


def reference_gradient(case, fam, b, modes, h=1e-3):
    """Total derivative of the reconverged objective; central FD + Richardson."""
    def F(x):
        e = case.modes(jnp.asarray(x), modes, tol=1e-12)
        return float(case.objective[fam](jnp.asarray(x), jnp.asarray(e), case.y))
    out = np.empty(len(b))
    for k in range(len(b)):
        def dd(step):
            e = np.zeros(len(b)); e[k] = step
            return (F(b + e) - F(b - e)) / (2 * step)
        out[k] = (4 * dd(h / 2) - dd(h)) / 3
    return out


def gradient_checks(case, fits):
    checks = {}
    for fam in R_ORDER:
        b = np.asarray(fits[fam]["b"]) + 0.1
        modes = case.modes(jnp.asarray(b), fits[fam]["modes"], tol=1e-12)
        ref = reference_gradient(case, fam, b, modes)
        res = {"reference": ref.tolist()}
        for label, (kind, scheme) in GRADIENT_SCHEMES[fam]:
            g = np.asarray(gradient_fn(case, fam, kind, scheme)(
                jnp.asarray(b), jnp.asarray(modes), case.y)[1])
            rel = np.abs(g - ref) / np.abs(ref)
            res[label] = {"max_rel_error": float(rel.max()), "rel_error": rel.tolist()}
        checks[fam] = res
        print(fam, {k: v["max_rel_error"] for k, v in res.items() if k != "reference"}, flush=True)
    return checks


def information(case, fits):
    checks = {}
    for fam in R_ORDER:
        b = jnp.asarray(fits[fam]["b"])
        modes = jnp.asarray(case.modes(b, fits[fam]["modes"], tol=1e-12))
        info = {}
        for scheme, fn in (("direct", subject_info_direct), ("lean", subject_info_lean)):
            f = batch(lambda c, bb, e, d, fn=fn: fn(c, fam, bb, e, d), case.ctx)
            info[scheme] = np.asarray(f(b, modes, case.y))
        scale = np.max(np.abs(info["direct"]))
        agree = float(np.max(np.abs(info["lean"] - info["direct"])) / scale)
        assert agree < 1e-8, agree
        grad = gradient_fn(case, fam, "lean", None)
        fd = np.empty((9, 9))
        for k in range(9):
            g = []
            for sgn in (1, -1):
                x = np.array(b); x[k] += sgn * 1e-4
                e = case.modes(jnp.asarray(x), np.asarray(modes), tol=1e-12)
                g.append(np.asarray(grad(jnp.asarray(x), jnp.asarray(e), case.y)[1]))
            fd[:, k] = (g[0] - g[1]) / 2e-4
        fd = 0.5 * (fd + fd.T)
        checks[fam] = {"lean_vs_direct_max_scaled": agree,
                       "lean_vs_fd_gradient_max_scaled": float(np.max(np.abs(info["lean"] - fd)) / scale),
                       "se": np.sqrt(np.diag(np.linalg.inv(-info["lean"]))).tolist()}
        print(fam, checks[fam], flush=True)
    return checks


def write_csv(path, rows):
    keys = list(dict.fromkeys(k for r in rows for k in r))
    with path.open("w", newline="") as f:
        w = csv.DictWriter(f, fieldnames=keys)
        w.writeheader(); w.writerows(rows)


def main():
    OUT.mkdir(exist_ok=True)
    case = Case()
    fits = {}
    for fam in R_ORDER:
        print(f"Fitting {fam}", flush=True)
        fits[fam] = fit(case, fam)
        print({k: v for k, v in fits[fam].items() if k not in ("b", "modes")}, flush=True)
    np.savez(OUT / "fit.npz", **{f"{m}_b": f["b"] for m, f in fits.items()},
             **{f"{m}_modes": f["modes"] for m, f in fits.items()})
    write_csv(OUT / "estimates.csv", [{"method": m, "param": n, "internal": float(v)}
                                      for m in fits for n, v in zip(NAMES, fits[m]["b"])])
    checks = gradient_checks(case, fits)
    info_checks = information(case, fits)
    summary = {
        "model": "two-compartment oral ODE, fixed-step RK4 h=0.025 h",
        "fits": {m: {k: v for k, v in f.items() if k not in ("b", "modes")} for m, f in fits.items()},
        "gradient_checks_offoptimum": checks,
        "information_checks_at_estimates": info_checks,
        "versions": {"jax": jax.__version__, "numpy": np.__version__, "scipy": scipy.__version__},
        "xla_flags": os.environ.get("XLA_FLAGS"),
        "data_sha256": hashlib.sha256((ROOT / "twocmt_oral.csv").read_bytes()).hexdigest(),
        "script_sha256": hashlib.sha256(Path(__file__).read_bytes()).hexdigest()}
    (OUT / "summary.json").write_text(json.dumps(summary, indent=2), encoding="utf-8")
    print("Complete:", OUT, flush=True)


if __name__ == "__main__":
    main()
```
